# Transcriptomic Insights into the Response of *Eucalyptus occidentalis* to Exogenous Gibberellin Application

**DOI:** 10.64898/2026.12.10.768450

**Authors:** Haniyeh Bidadi, Fatemeh Chamani Mohasses, Farshid Barzegar Touchahi, Khazar Edrisi Maryan, Imad Abugessaisa, Rozita Farzam, Motahareh Mohsenpour, Samra Bidadi, Elham Saboori

## Abstract

**Background:** Gibberellins are key regulators of plant growth and development, but their involvement in hormonal crosstalk, stress-associated responses, and secondary metabolism remains poorly understood, particularly in woody plants. In *Eucalyptus occidentalis*, a species valued for its environmental adaptability and diverse secondary metabolites, the transcriptional responses to altered gibberellin status remain largely unexplored. In this study, RNA sequencing was used to investigate the responses of *E. occidentalis* seedlings to exogenous gibberellic acid (GA₃) and paclobutrazol (PAC), an inhibitor of gibberellin biosynthesis, with a focus on hormonal signaling, stress-associated responses, and secondary metabolic pathways.

**Results:** Both treatments induced extensive transcriptional reprogramming, with GA₃ eliciting a broader response than PAC. Gene Ontology enrichment analysis revealed shared downregulation of photosynthesis-associated genes and transcriptional changes in redox metabolism, protein phosphorylation, and hormone-related processes. KEGG pathway analysis further highlighted plant hormone signal transduction, MAPK signaling, and secondary metabolite biosynthesis as prominent pathways associated with treatment responses. Within hormone signaling, GA₃ predominantly upregulated genes associated with brassinosteroid signaling, including nine of ten BAK1-annotated genes and all six TCH4-annotated genes, whereas PAC downregulated four of five AUX/IAA-annotated genes. Analysis of overlapping hormone and MAPK signaling pathways revealed differential expression of BAK1, MYC2, PP2C, and PYL genes, alongside transcriptional changes in defense-associated genes, including PR1, CHIB, and WRKY33. Analysis of secondary metabolism-related genes revealed contrasting responses in phenylpropanoid biosynthesis, with several peroxidase-encoding genes showing higher expression under GA₃, whereas COMT-associated genes exhibited higher expression under PAC. Furthermore, differential expression of GA20ox, GA3ox, and GA2ox genes suggested potential feedback regulation of gibberellin metabolism, while changes in NCED- and CYP707A-associated genes indicated treatment-dependent transcriptional regulation of abscisic acid metabolism.

**Conclusions:** These findings reveal both shared and distinct transcriptional responses to GA₃ and PAC treatments, extending beyond gibberellin-associated growth regulation to photosynthetic processes, hormonal signaling, stress-associated responses, and secondary metabolism. The differential expression of hormone- and secondary metabolism-related genes highlights the broader transcriptional changes associated with altered gibberellin regulation. This study provides a transcriptomic foundation for understanding hormonal interactions in Eucalyptus occidentalis and identifies candidate genes and pathways for further investigation of the relationship between hormonal regulation and secondary metabolite biosynthesis.

## Background

Plants have evolved complex regulatory networks that coordinate growth and development, responses to environmental stresses, and the biosynthesis of specialized metabolites with ecological and industrial significance. Among woody plant species, the genus *Eucalyptus* has attracted considerable attention because of its rapid growth, environmental adaptability, and capacity to produce a diverse range of bioactive compounds, including terpenoids and phenolics.

*Eucalyptus occidentalis*, commonly known as the flat-topped yate, is a species native to Western Australia and is recognized for its tolerance to challenging environmental conditions, particularly salinity [1]. Its ecological adaptability and capacity to produce specialized metabolites make it a valuable species for investigating the molecular relationships among hormonal regulation, stress responses, and secondary metabolism. Furthermore, genomic resources available for the closely related species *Eucalyptus grandis* provide a useful reference for transcriptomic analysis and functional annotation in *E. occidentalis*.

Plant secondary metabolites (PSMs) comprise a diverse group of compounds derived from primary metabolic pathways or their intermediates [2]. These metabolites include phenolic compounds, terpenoids, alkaloids, and flavonoids, among others [3]. They contribute to plant defense, interactions with the environment, and responses to biotic and abiotic stresses [2], [4] and [5]. Essential oils produced by *Eucalyptus* species contain volatile specialized metabolites, particularly terpenoids, whose composition and abundance can vary with genetic background and environmental conditions [6] and [7]. Understanding the molecular regulation of these biosynthetic pathways may therefore provide insights into both plant adaptation and the potential manipulation of economically valuable metabolites.

Plant hormones are central regulators of growth, development, and environmental responses. Gibberellins (GAs) are primarily recognized for their roles in cell elongation, seed germination, and developmental regulation [8]. However, gibberellin signaling also interacts with other hormonal pathways, including auxin, brassinosteroid, ethylene, and jasmonic acid signaling, contributing to the coordination of growth and stress-associated responses [9] and [10]. These interactions involve complex regulatory networks that can influence gene expression and downstream metabolic processes.

In addition to hormonal regulation, mitogen-activated protein kinase (MAPK) signaling pathways participate in the perception and transmission of environmental and hormonal signals [11]. These pathways contribute to the regulation of stress-responsive genes, defense-related processes, and transcriptional responses. Interactions between hormone signaling and MAPK-associated regulatory networks may therefore provide an important connection between growth regulation, stress responses, and specialized metabolism.

Previous studies have demonstrated that exogenous gibberellin application can alter gene expression and developmental processes in plants, including *Arabidopsis thaliana* [12] and [13]. Nevertheless, the transcriptional relationships among gibberellin signaling, hormonal crosstalk, stress-associated pathways, and secondary metabolism remain insufficiently characterized in *E. occidentalis*.

Moreover, comparative transcriptomic responses to exogenous GA₃ and paclobutrazol (PAC), an inhibitor of gibberellin biosynthesis, may help distinguish shared treatment responses from those associated with contrasting perturbations of gibberellin regulation.

In this study, we employed RNA sequencing to investigate the transcriptomic responses of *E. occidentalis* seedlings treated with exogenous GA₃, PAC, and untreated controls. Through differential gene expression analysis and functional enrichment using Gene Ontology (GO) and Kyoto Encyclopedia of Genes and Genomes (KEGG) annotations, we aimed to characterize changes in hormone-associated signaling, stress-responsive regulatory networks, and secondary metabolic pathways. Particular attention was given to the relationships among hormonal crosstalk, MAPK-associated responses, and phenylpropanoid and terpenoid biosynthesis, providing a transcriptomic framework for understanding the broader regulatory effects of gibberellin-related treatments in *E. occidentalis*.

## Materials and Methods

### Study Objectives and Experimental Overview

This study aimed to investigate how exogenous gibberellin (GA₃) influences transcriptional regulation in *Eucalyptus occidentalis*, with particular emphasis on hormonal crosstalk, stress-associated signaling, and secondary metabolism. We hypothesized that GA₃ treatment induces transcriptional reprogramming involving multiple hormone-related pathways, stress-responsive regulatory networks, and genes associated with specialized metabolite biosynthesis.

To investigate these responses, we performed RNA sequencing (RNA-seq) of *E. occidentalis* seedlings subjected to GA₃ treatment, paclobutrazol (PAC), an inhibitor of gibberellin biosynthesis, and untreated control conditions. Differentially expressed genes (DEGs) were identified through pairwise comparisons of GA₃-treated versus control, PAC-treated versus control, and GA₃-treated versus PAC-treated seedlings.

Functional characterization was performed using Gene Ontology (GO) and Kyoto Encyclopedia of Genes and Genomes (KEGG) pathway enrichment analyses. In addition, gene-level expression patterns were examined within selected pathways, particularly plant hormone signal transduction, MAPK signaling, and secondary metabolite biosynthesis. Comparative analyses were used to identify shared and treatment-specific transcriptional responses, providing insights into the regulatory relationships among hormonal signaling, stress-associated processes, and specialized metabolism in *E. occidentalis*.

### Plant Materials, Growth Conditions, and Hormone Treatments

*Eucalyptus occidentalis* seeds were surface-sterilized using 4% (v/v) Plant Preservative Mixture (PPM) for 12–16 h, followed by treatment with 1% sodium hypochlorite for 18 min in the presence of Tween 20 (4 drops per 100 mL) as a surfactant. The seeds were subsequently rinsed several times with sterile distilled water and transferred to Murashige and Skoog (MS) culture medium. Seedlings were maintained at 25 ± 2°C under a 16 h light/8 h dark photoperiod with a light intensity of 50–100 µmol m⁻² s⁻¹.

Two-month-old seedlings were assigned to three experimental groups: gibberellic acid (GA₃)-treated, paclobutrazol (PAC)-treated, and untreated controls. GA₃ (Sigma, Germany) and PAC (Wako Pure Chemical Industries, Ltd., Japan; catalog no. 163-17391; purity ≥97%) were dissolved in ethanol and diluted 1000-fold using an aqueous solution containing 0.1% (v/v) Tween 20, followed by filter sterilization. GA₃ and PAC were applied separately at a final concentration of 1 mM (10⁻³ M), following the treatment approach described by [12], [13] with modifications.

Whole seedlings were immersed in the respective treatment solutions for 60 min and subsequently returned to the growth medium. Each experimental group comprised three biological replicates, resulting in a total of nine biological samples. Whole seedlings were harvested three days after treatment for RNA extraction and subsequent transcriptomic analysis (Supplementary Figure S1).

### Total RNA Extraction, RNA-seq Library Preparation, and Sequencing

Total RNA was extracted from *Eucalyptus occidentalis* seedlings subjected to GA₃, PAC, or control conditions. Plant material was collected three days after the respective treatments. Approximately 200 mg of whole-seedling tissue was collected from each biological replicate for total RNA extraction using the RNeasy Plant Mini Kit (QIAGEN), according to the manufacturer’s instructions. Three independent biological replicates were included for each treatment group.

RNA-seq library preparation and sequencing were performed by BGI. RNA quality and integrity were assessed prior to library construction, followed by the preparation of sequencing libraries using the service provider’s standard procedures. Paired-end sequencing was performed on the Illumina HiSeq 2000 platform to generate transcriptomic data for subsequent differential gene expression and functional enrichment analyses.

### RNA-seq Data Processing and Differential Expression Analysis

Raw RNA-seq reads were subjected to quality assessment using FastQC [14]. Adapter sequences and low-quality reads were removed using Trimmomatic [15]. Sequencing quality was evaluated based on Phred quality scores (Q20 and Q30), GC content, and read filtering statistics. Quality control metrics were assessed separately for forward (R1) and reverse (R2) reads. The proportions of reads removed due to adapter contamination, ambiguous bases (N), and low quality were recorded, and the percentage of reads retained after filtering was calculated for each sample(Supplementary Table S1). The resulting high-quality reads were aligned to the *Eucalyptus grandis* reference genome (accession number <u>GCF_000612305.1</u>) using HISAT2 (v2.1.0) [16]. Read alignment statistics, including the total number and percentage of mapped reads and uniquely mapped reads, were summarized for each biological replicate (Supplementary Table S2). Transcript abundance was estimated using Salmon [17], and downstream statistical analyses were performed in R (v3.5.2) using the limma [18] and edgeR packages [19] and [20]. The experimental design consisted of nine RNA-seq samples representing three biological replicates for each treatment group: GA₃-treated, PAC-treated, and untreated control seedlings (Figure 1). Principal component analysis (PCA) was performed to assess global transcriptomic variation and evaluate the clustering of biological replicates across treatment groups (Supplementary Figure S2). The raw paired-end RNA-seq data from all nine biological samples were deposited in the NCBI Sequence Read Archive (SRA) under BioProject accession number <u>PRJNA1564038</u>.

**Figure. 1.**
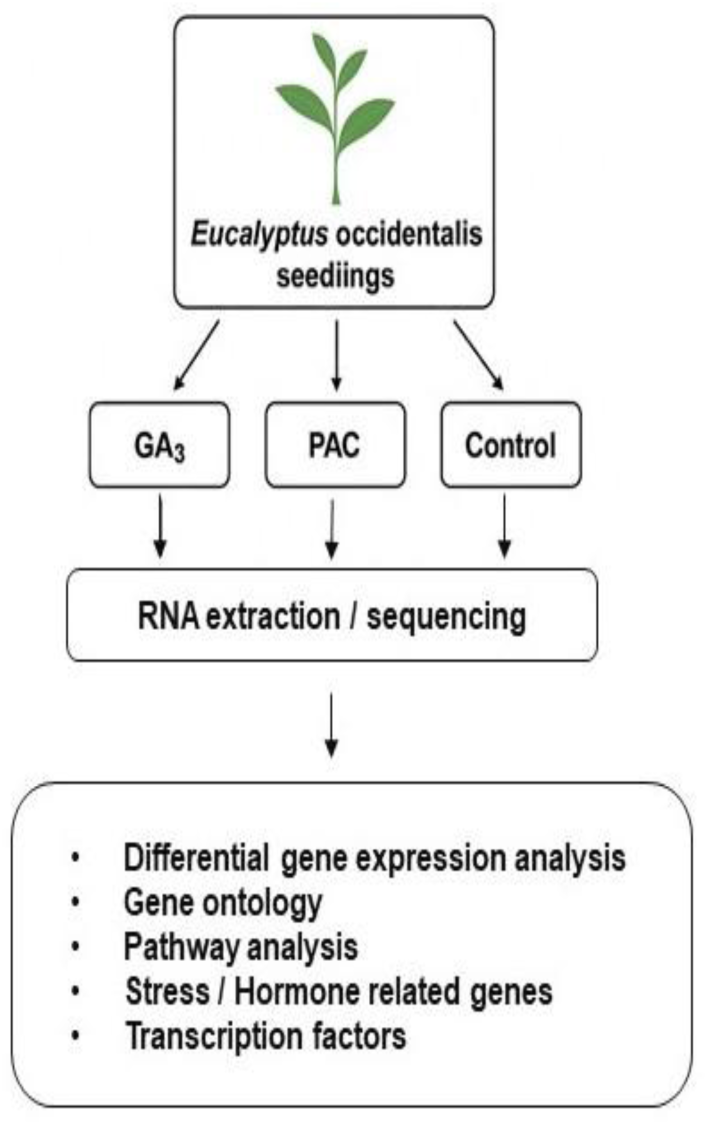
Experimental workflow: A total of nine samples were prepared for transcriptome analysis, consisting of three biological replicates for each treatment condition: gibberellin (GA₃)-treated, paclobutrazole (PAC)-treated (a gibberellin biosynthesis inhibitor), and untreated control seedlings.

Differential gene expression was evaluated using three pairwise comparisons: GA₃ versus control, PAC versus control, and GA₃ versus PAC. Genes with an absolute log₂ fold change |log₂FC| ≥ 1 and a false discovery rate FDR ≤ 0.05 were considered differentially expressed. Genes with positive and negative log₂FC values were classified as upregulated and downregulated, respectively. Overlapping and treatment-specific DEG sets were identified through comparative analysis of the three contrasts.

### Gene Ontology and KEGG Pathway Enrichment Analysis

Gene Ontology (GO) annotations were obtained from the NCBI gene2go database and filtered for Eucalyptus grandis (NCBI taxonomy ID: <u>71139</u>), which was used as the reference species for functional annotation of Eucalyptus occidentalis genes. The GO annotation dataset was restricted to genes represented in the RNA-seq testing background, and duplicate gene-GO associations were removed. GO terms were categorized into biological process (BP), molecular function (MF), and cellular component (CC). GO overrepresentation analysis was performed separately for upregulated and downregulated differentially expressed genes (DEGs) from three pairwise comparisons: GA₃ versus control, PAC versus control, and GA₃ versus PAC. Only genes with available GO annotations were included in the enrichment background, and GO terms associated with fewer than five background genes were excluded.

KEGG pathway annotations were retrieved from the KEGG REST API [21] using the E. grandis organism code (egr). Gene-to-pathway associations, pathway descriptions, and KEGG-to-NCBI gene identifier mappings were obtained and integrated. The KEGG enrichment background was defined as the intersection of RNA-seq-tested genes and KEGG-annotated genes. Duplicate gene pathway associations were removed, and pathways containing fewer than five background genes were excluded. The RNA-seq testing universe comprised 31,239 genes, of which 19,215 (61.51%) had GO annotations and 5,394 (17.27%) had KEGG pathway annotations. The complete RNA-seq testing universe and the corresponding GO- and KEGG-annotated background gene sets are provided in Supplementary Data 1.

For both GO and KEGG analyses, enrichment was assessed using a one-sided Fisher’s exact test (alternative = greater). Fold enrichment was calculated as the ratio of the proportion of target genes assigned to a term or pathway to the corresponding proportion in the annotated background. P-values were adjusted for multiple testing using the Benjamini-Hochberg procedure [22], and terms or pathways with FDR < 0.05 were considered significantly enriched.

To further characterize the transcriptional responses, selected KEGG pathways associated with hormone signaling, MAPK signaling, and secondary metabolism were examined at the gene level using KEGG Orthology (KO) annotations. Expression patterns were compared across the three contrasts to identify shared and treatment-dependent responses. All enrichment analyses were performed in Python using SciPy [23] and statsmodels [24].

## Results

### RNA-seq Data Quality and Global Transcriptomic Variation

RNA sequencing was performed on nine Eucalyptus occidentalis samples, comprising three biological replicates for each of the GA₃-treated, PAC-treated, and untreated control groups. Approximately 61.23 million raw reads were generated per sample, of which 97.92–99.16% were retained after quality filtering (Supplementary Table S1; Supplementary Figure S3). The clean reads exhibited GC contents ranging from 49.37% to 50.20%, while Q30 values ranged from 89.74% to 96.32% for forward reads (R1) and from 86.20% to 88.19% for reverse reads (R2) (Supplementary Table S1). Alignment to the Eucalyptus grandis reference genome yielded reported mapping rates of 58.88%, 58.38%, and 58.00% for the control, GA₃-treated, and PAC-treated groups, respectively. Unique mapping rates ranged from 49.58% to 49.94%, while multi-position mapping rates ranged from 8.06% to 9.30% (Supplementary Table S2).

Principal component analysis (PCA) showed treatment-associated separation of global gene expression profiles, with biological replicates clustering according to their respective experimental conditions (Supplementary Figure S2).

### Differential Gene Expression in Response to GA₃ and PAC Treatments

Differential gene expression analysis was performed using a testing universe of 31,239 genes (Supplementary Data 1). A total of 4,226 differentially expressed genes (DEGs) were identified in the GA₃ versus control comparison, comprising 2,548 upregulated and 1,678 downregulated genes. PAC treatment resulted in 2,551 DEGs relative to the control, including 1,692 upregulated and 859 downregulated genes. In the direct comparison between GA₃ and PAC treatments, 848 DEGs were detected, of which 564 were upregulated and 284 were downregulated in GA₃-treated seedlings relative to PAC-treated seedlings (Figure 2; Supplementary Data2).

**Figure 2.**
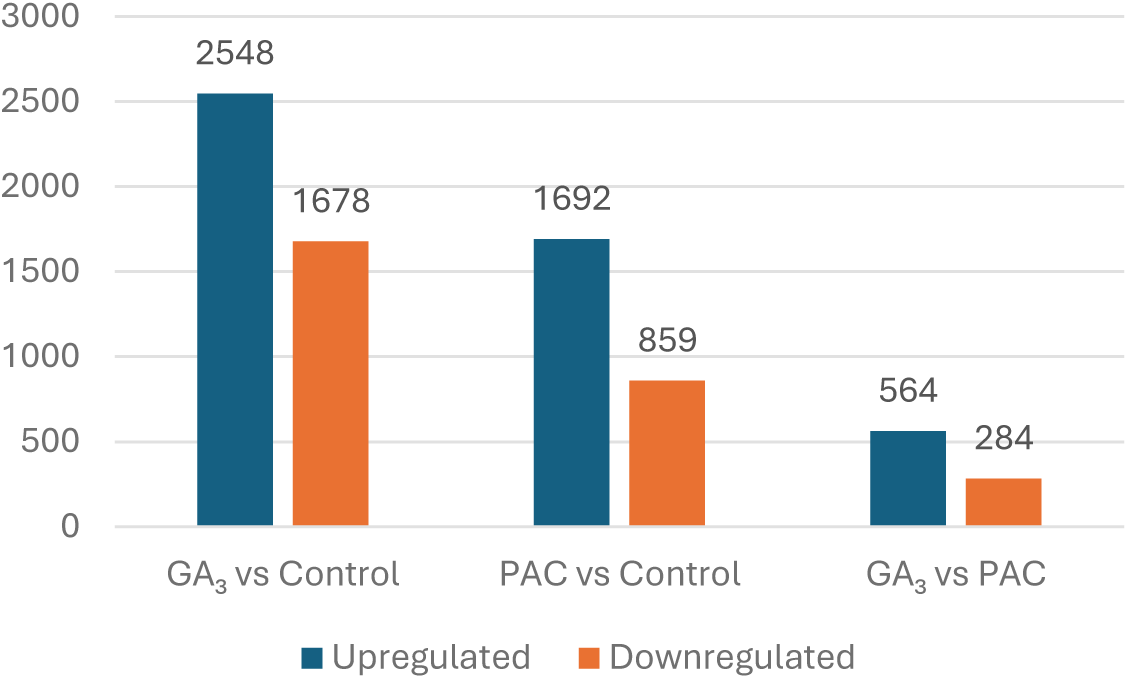
Bar chart showing the numbers of upregulated and downregulated DEGs.

Overall, GA₃ treatment was associated with a greater number of DEGs than PAC treatment relative to the untreated control, with upregulated genes outnumbering downregulated genes in both treatments.

The distribution of gene expression changes across the three pairwise comparisons was further visualized using volcano plots, illustrating the magnitude of expression changes (log₂FC) and their statistical significance (−log₁₀ FDR) (Figure 3A–C).

**Figure 3.**
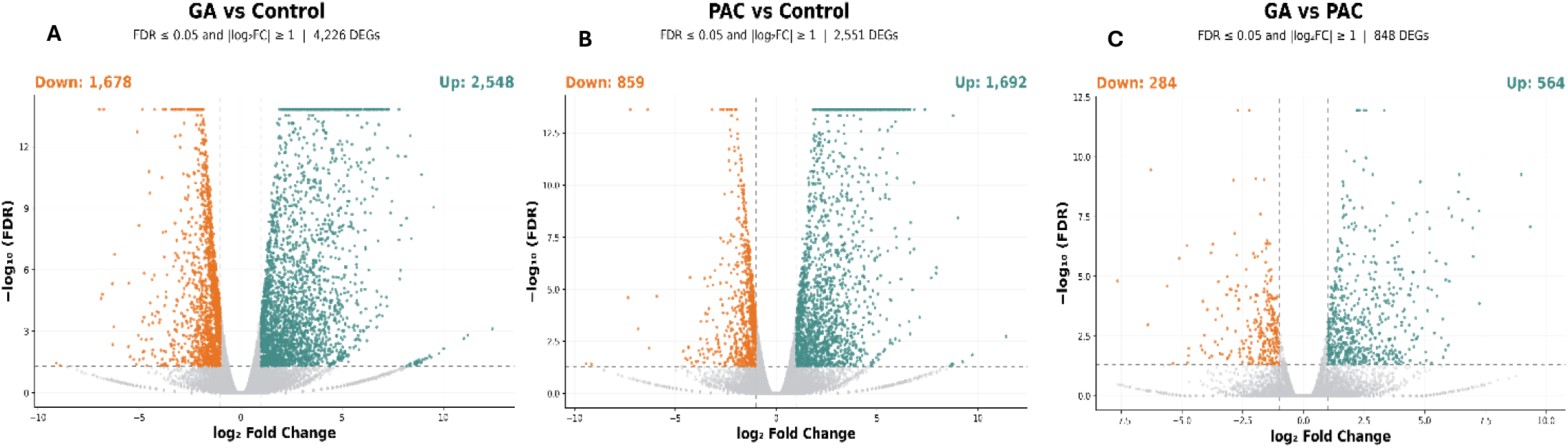
Volcano plots showing differential gene expression in *Eucalyptus occidentalis*. **(A)** GA₃ versus control, **(B)** PAC versus control, and **(C)** GA₃ versus PAC. Genes were classified as upregulated or downregulated based on |log₂FC| ≥ 1 and FDR ≤ 0. 05. Nonsignificant genes are shown in gray.

### Shared and Treatment-Specific Differential Gene Expression Patterns

Comparative analysis of differentially expressed genes revealed substantial overlap between the transcriptional responses to GA₃ and PAC treatments in Eucalyptus occidentalis. A total of 1,443 genes were upregulated in both treatments relative to the control, whereas 520 genes were downregulated in both treatments (Figure 4A, B).

**Figure 4.**
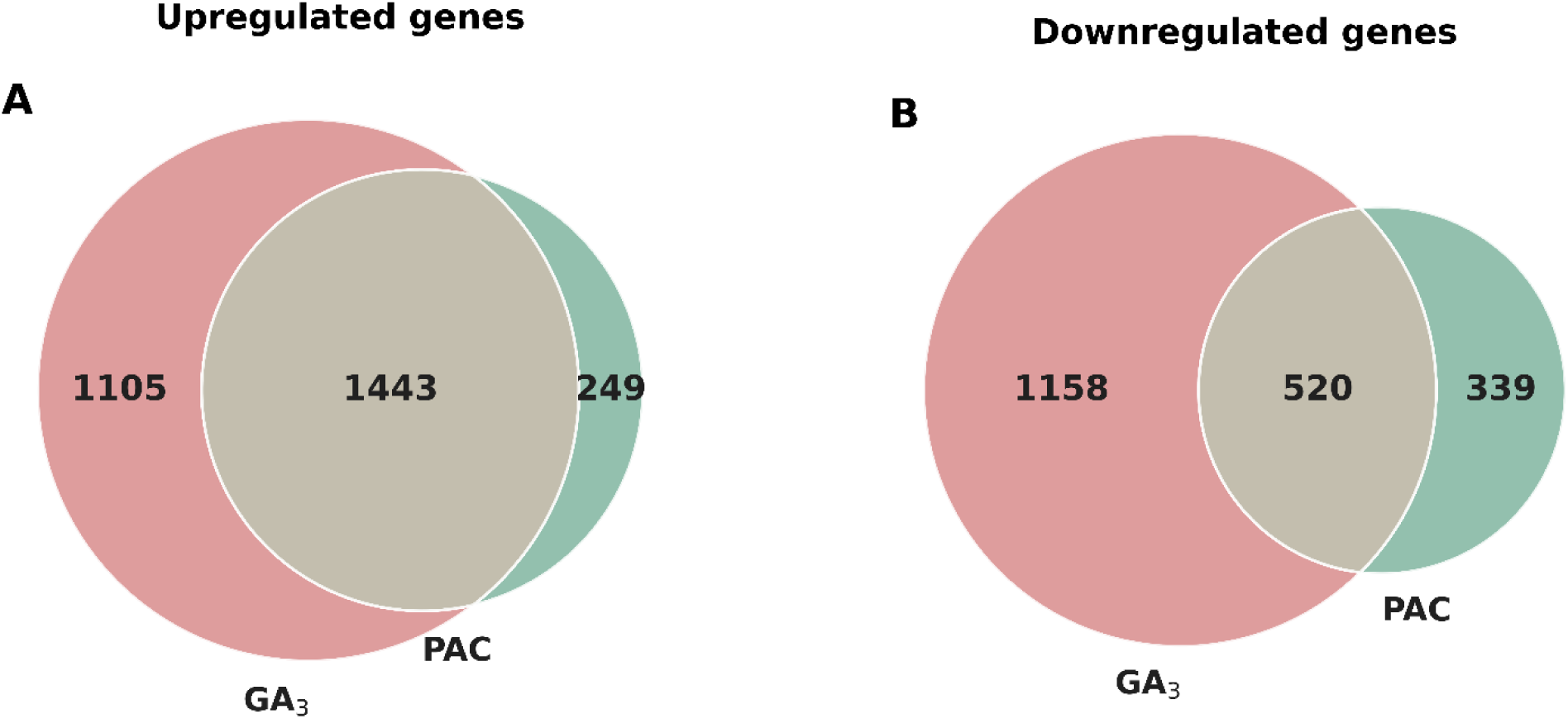
Shared and distinct differentially expressed genes in response to GA₃ and PAC treatments in *Eucalyptus occidentalis*. Venn diagrams illustrate the overlap of **(A)** upregulated and **(B)** downregulated genes between GA₃ versus control and PAC versus control comparisons. Differentially expressed genes (DEGs) were defined using |log₂FC| ≥ 1 and FDR ≤ 0.05. Nonoverlapping regions represent genes differentially expressed in the indicated direction in only one of the two comparisons; they may include genes regulated in the opposite direction in the other comparison.

In addition to these shared responses, 1,103 genes were upregulated in the GA₃ versus control comparison but were not differentially expressed in the PAC versus control comparison, while 249 genes showed the corresponding pattern under PAC treatment. Similarly, 1,158 and 337 genes were downregulated only in the GA₃ versus control and PAC versus control comparisons, respectively. Only two genes exhibited opposite regulatory patterns, being upregulated under GA₃ treatment and downregulated under PAC treatment, whereas no genes showed the reverse pattern. (Figure 4; Supplementary Fiqure S3) The complete gene lists and their expression statistics are provided in Supplementary Data3.

To further distinguish treatment-associated responses, these gene sets were examined using the direct GA₃ versus PAC comparison. Among genes differentially expressed only under GA₃ treatment relative to the control, 283 upregulated and 184 downregulated genes also showed significant differential expression in the corresponding direction in the GA₃ versus PAC comparison. Similarly, 38 genes upregulated and 109 genes downregulated only under PAC treatment relative to the control were also significantly differentially expressed in the direct comparison, with expression changes consistent with higher or lower expression under PAC treatment, respectively (Supplementary Figure S4; Supplementary Data3). Together, these findings indicate substantial shared transcriptional responses to GA₃ and PAC treatments, alongside distinct treatment-associated expression patterns supported by direct comparison between the two treatments.

### Gene Ontology (GO) Functional Enrichment Analysis

Gene Ontology (GO) enrichment analysis revealed distinct functional enrichment profiles among differentially expressed genes (DEGs) in response to GA₃ and PAC treatments. Of the 1,503 GO terms tested in each DEG set, 56 and 81 terms were significantly enriched among genes upregulated and downregulated under GA₃ treatment, respectively (FDR < 0.05). In comparison, PAC treatment resulted in 48 significantly enriched GO terms among upregulated genes and 34 among downregulated genes. The direct GA₃ versus PAC comparison identified 25 and 18 significantly enriched GO terms among upregulated and downregulated genes, respectively. The numbers and distributions of significantly enriched GO terms across the six DEG sets are illustrated in Figure 5A and summarized in Supplementary Table S3, while the complete GO enrichment results are provided in Supplementary Data4.

**Figure 5.**
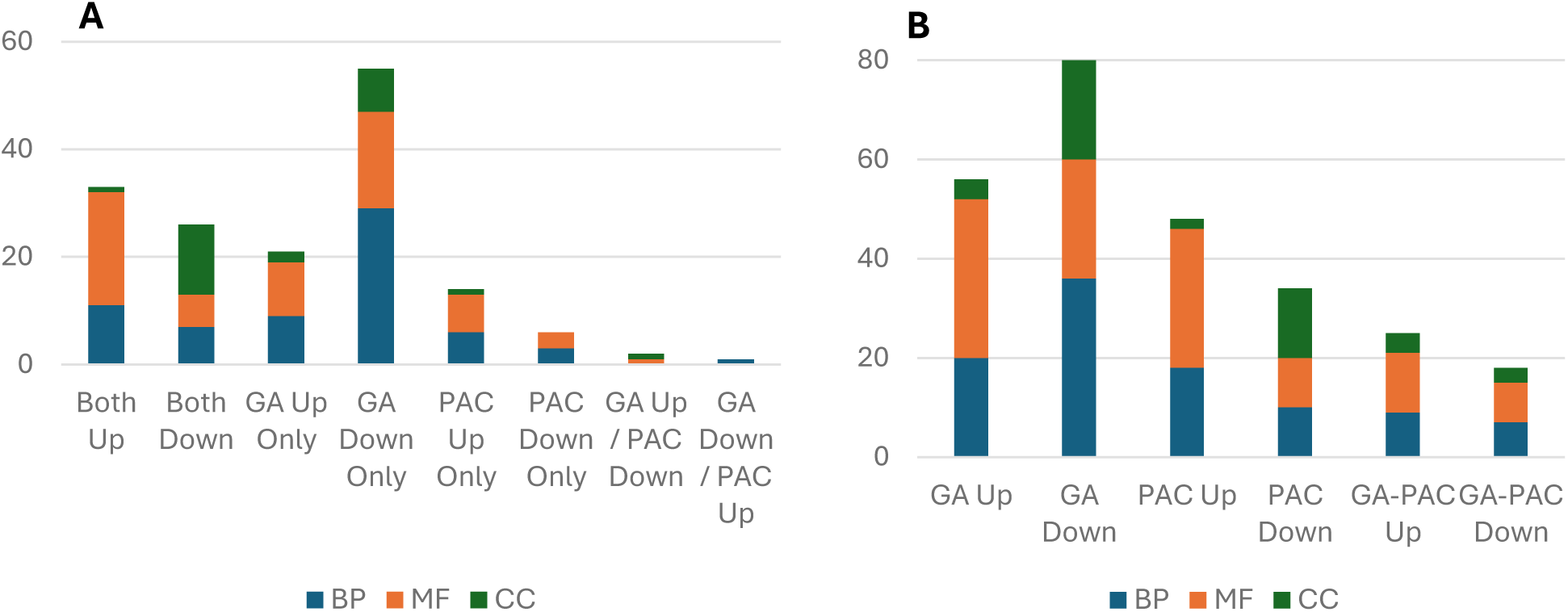
Distribution of significantly enriched Gene Ontology (GO) terms across treatment comparisons and shared enrichment patterns in *Eucalyptus occidentalis*. (A) Distribution of shared and treatment-associated GO enrichment patterns between GA₃ and PAC treatments. Stacked bars represent the numbers of enriched terms belonging to Biological Process (BP), Molecular Function (MF), and Cellular Component (CC). GO terms were considered significantly enriched at FDR < 0.05. **(B)** Number of significantly enriched GO terms in upregulated and downregulated DEG sets from GA₃ versus control, PAC versus control, and GA₃ versus PAC comparisons.

The distribution of enriched terms across the three GO domains, Biological Process (BP), Molecular Function (MF), and Cellular Component (CC) varied among DEG sets. GA₃ downregulated genes showed the highest number of significantly enriched terms, including 36 BP, 24 MF, and 21 CC terms. In contrast, GA₃ upregulated genes were associated with 20 BP, 32 MF, and 4 CC terms. PAC upregulated genes showed a similar distribution, with 18 BP, 28 MF, and 2 CC terms, whereas PAC downregulated genes exhibited 10 BP, 10 MF, and 14 CC terms. In the direct GA₃ versus PAC comparison, upregulated genes were associated with 9 BP, 12 MF, and 4 CC significantly enriched terms, while downregulated genes were associated with 7 BP, 8 MF, and 3 CC terms.

Comparison of GO enrichment profiles between GA₃ and PAC treatments revealed both shared and treatment-associated patterns of functional enrichment. Among upregulated DEG sets, 33 GO terms (11 BP, 21 MF, and 1 CC) were significantly enriched in both treatments. Similarly, the downregulated DEG sets shared 26 significantly enriched GO terms (7 BP, 6 MF, and 13 CC). Treatment-associated differences were also observed, particularly among GA₃-downregulated genes, which exhibited 55 GO terms (29 BP, 18 MF, and 8 CC) that were significantly enriched under GA₃ but not under PAC treatment. In comparison, GA₃-upregulated genes exhibited 21 treatment-associated enriched terms (9 BP, 10 MF, and 2 CC). PAC-upregulated and PAC-downregulated genes showed fewer treatment-associated enriched terms, with 14 (6 BP, 7 MF, and 1 CC) and 6 (3 BP, 3 MF, and 0 CC) terms, respectively. Additionally, two GO terms showed opposite enrichment patterns between GA₃-upregulated and PAC-downregulated DEG sets, whereas one GO term was enriched in GA₃-downregulated and PAC-upregulated DEG sets. These results highlight both shared functional enrichment patterns and treatment-associated differences, particularly among downregulated DEG sets. The shared and treatment-associated GO enrichment patterns are illustrated in Figure 5B and summarized in Supplementary Table S4, with the corresponding GO term-level results provided in Supplementary Data5.

To further characterize the functional responses to GA₃ and PAC treatments, the three most significantly enriched GO terms from each ontology category (BP, MF, and CC) were selected separately for each of the six DEG sets based on FDR values. After removing duplicate GO terms, the selected terms were visualized in a comparative bubble heatmap (Figure 6). The enrichment profiles highlighted several major functional processes, including glutathione metabolism, protein phosphorylation, transcriptional regulation, photosynthesis, microtubule-associated functions, and cell wall remodeling. In particular, GO terms associated with photosynthesis and chloroplast components were prominently enriched among downregulated DEG sets, whereas glutathione metabolism, protein phosphorylation, and transcriptional regulation were enriched among upregulated DEG sets. These patterns indicate distinct functional responses involving photosynthetic processes, cellular signaling, redox metabolism, and transcriptional regulation. The complete set of significantly enriched GO terms across all six DEG sets is presented in Supplementary Figure S5.

**Figure 6.**
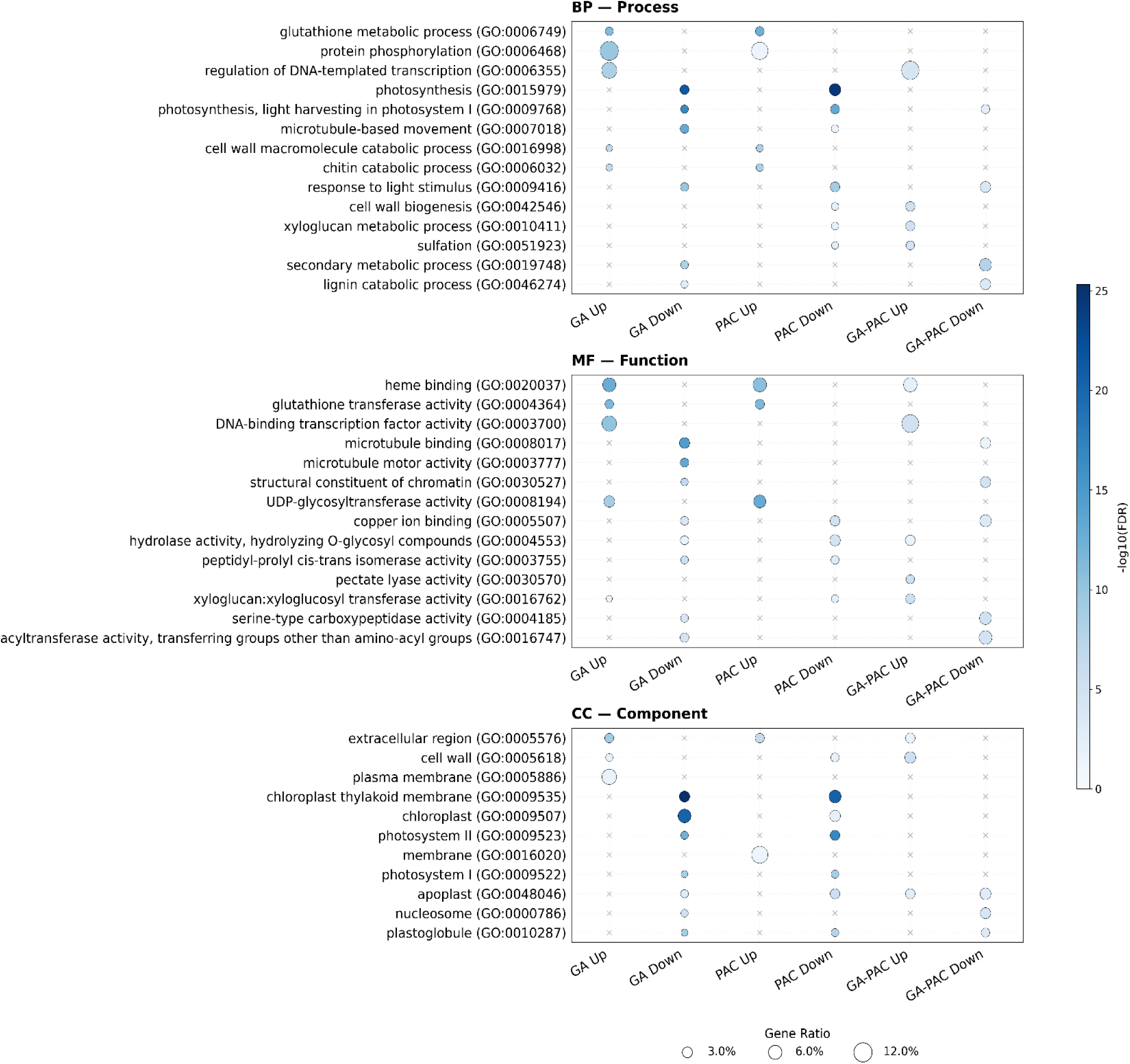
**Comparative GO enrichment profiles of selected biological processes, molecular functions, and cellular components across GA₃ and PAC treatments**. The three most significantly enriched GO terms (FDR < 0.05) from each GO category were selected independently for each of the six DEG sets. Duplicate GO terms were removed before visualization. Bubble size represents the gene ratio (%), while bubble color indicates enrichment significance expressed as -log₁₀ (FDR). Gray crosses indicate nonsignificant enrichment (FDR ≥ 0.05).

### Hormone Signaling and Regulatory Responses to GA₃ and PAC Treatments

To further investigate hormone-associated transcriptional responses to GA₃ and PAC treatments, GO enrichment results were screened for terms related to major plant hormones, including gibberellins, abscisic acid (ABA), ethylene, jasmonic acid (JA), salicylic acid (SA), brassinosteroids, auxins, and cytokinins. Hormone-related GO terms were identified in the biological process (BP) and molecular function (MF) categories, whereas no matching terms were detected in the cellular component (CC) category. Comparative enrichment profiles of selected hormone-related BP and MF terms are presented in Figure 7A and 7B, respectively. Detailed GO enrichment statistics for the identified hormone-related terms are provided in Supplementary Data6.

**Figure 7.**
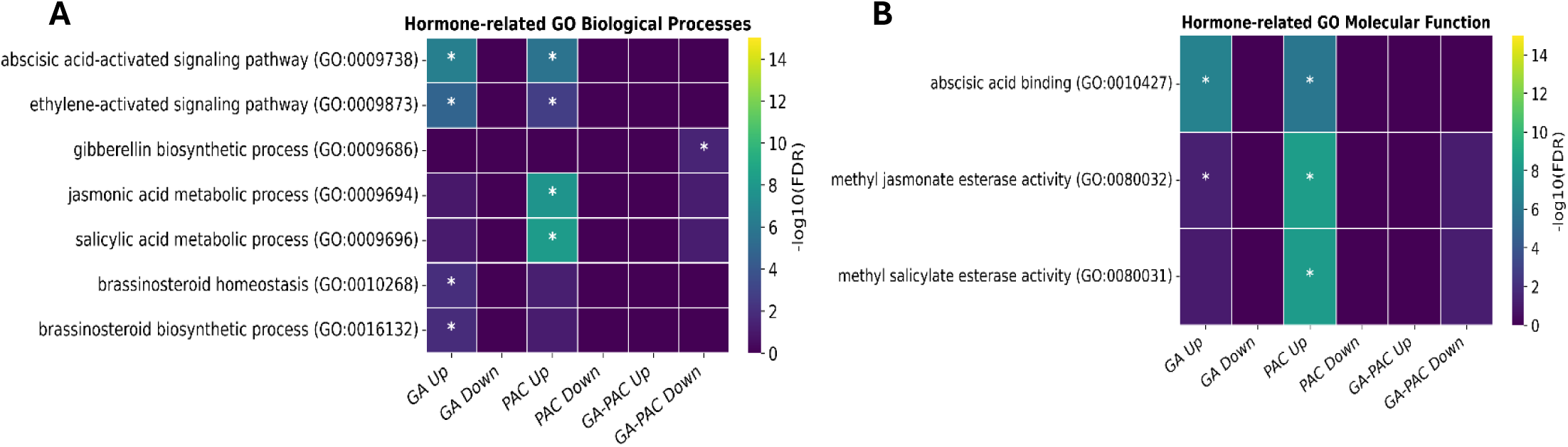
Comparative enrichment profiles of hormone-related Gene Ontology (GO) terms in GA₃- and PAC-treated *Eucalyptus occidentalis* seedlings. Heatmaps illustrate hormone-related GO terms identified in (A) biological process (BP) and (B) molecular function (MF) categories across six differentially expressed gene (DEG) sets: GA Up, GA Down, PAC Up, PAC Down, GA-PAC Up, and GA-PAC Down. Color intensity represents enrichment significance, expressed as -log₁₀(FDR), with asterisks indicating statistically significant enrichment (FDR < 0.05). GO terms were identified through keyword-based screening for major plant hormones and hormone-associated processes. No hormone-related terms were identified in the cellular component (CC) category using this screening approach. Detailed enrichment statistics are provided in Supplementary Data6.

Among the hormone-related biological processes, gibberellin biosynthesis (GO:0009686) exhibited distinct transcriptional responses between GA₃ and PAC treatments. This process was significantly enriched in the GA–PAC downregulated DEG set (Figure 7A). Gene-level analysis identified three genes with significant expression differences between treatments (Figure 8A). Two genes annotated as gibberellin 20-oxidase 2 (GA20ox2; LOC104416031) and gibberellin 20-oxidase 1 (GA20ox1; LOC104424363) were strongly downregulated under GA₃ treatment (log₂FC = −6.97 and −6.88, respectively), while neither showed significant differential expression under PAC treatment relative to the control. In contrast, gibberellin 3-beta-dioxygenase 1 (GA3ox1; LOC104449488) was significantly upregulated under PAC treatment (log₂FC = 3.55, FDR = 2.27 × 10⁻⁷), with no significant change under GA₃ treatment. All three genes exhibited significant differences between GA₃ and PAC treatments, indicating contrasting transcriptional responses among genes associated with gibberellin biosynthesis.

**Figure 8.**
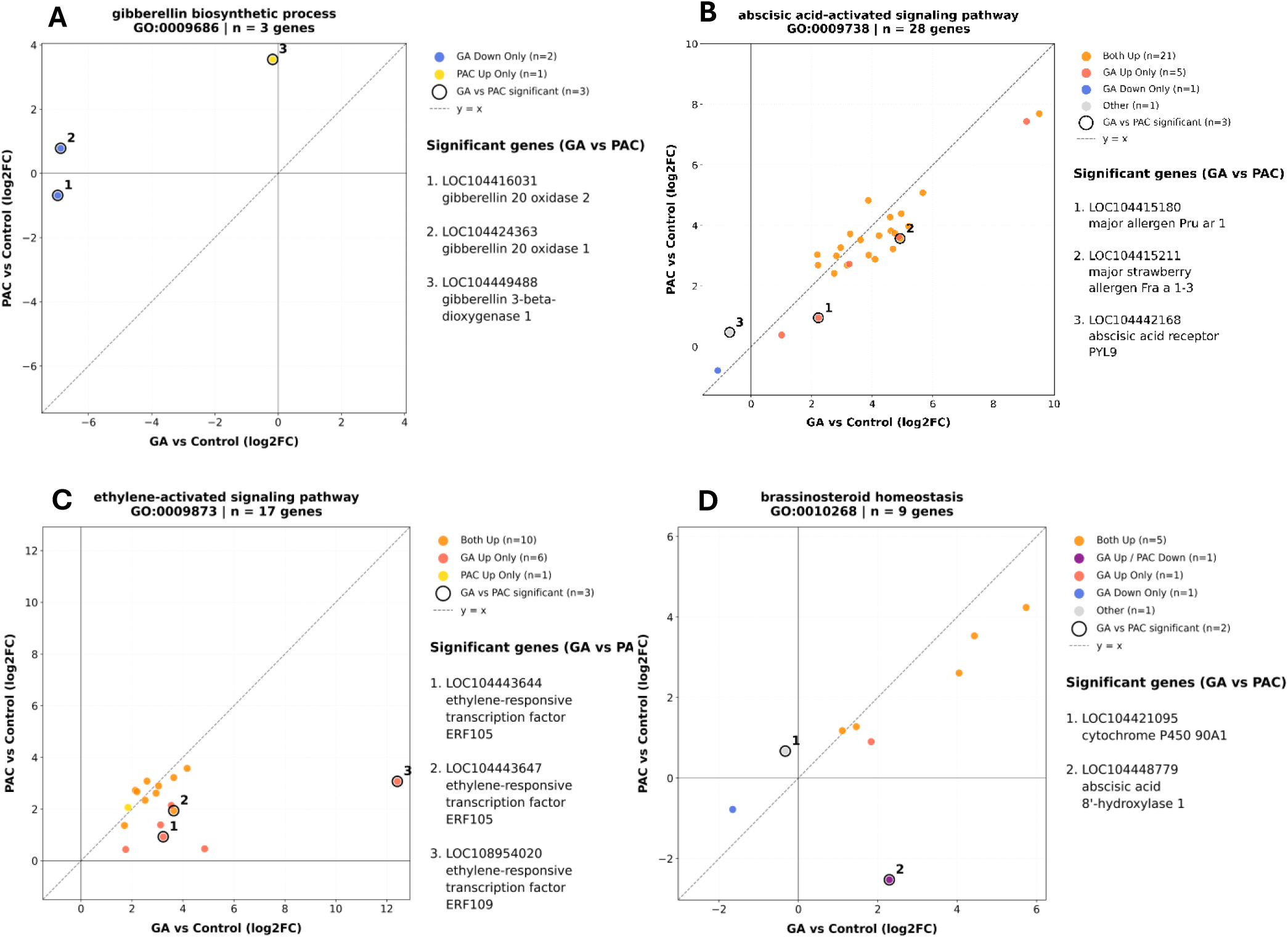
Gene-level transcriptional responses of selected hormone-associated GO terms to GA₃ and PAC treatments in biological process. Scatter plots compare log₂ fold changes in GA₃-treated seedlings (x-axis) and PAC-treated seedlings (y-axis), relative to untreated controls, for genes associated with **(A)** gibberellin biosynthetic process (GO:0009686), **(B)** abscisic acid-activated signaling pathway (GO:0009738), **(C)** ethylene-activated signaling pathway (GO:0009873), and **(D)** brassinosteroid homeostasis (GO:0010268). Point colors indicate differential expression patterns across treatments, as defined in the panel legends. Black outlines identify genes exhibiting significant differential expression between GA₃ and PAC treatments (FDR ≤ 0.05). The dashed diagonal line (y = x) indicates equal log₂ fold changes under the two treatments. Detailed gene-level expression statistics are provided in Supplementary Data7.

In addition to gibberellin biosynthesis, several hormone signaling processes exhibited shared responses to both treatments. The ABA-activated signaling pathway (GO:0009738) was significantly enriched in the upregulated DEG sets of both GA₃- and PAC-treated seedlings (Figure 7A). Among 28 associated genes, 21 were significantly upregulated under both treatments, while three exhibited significant expression differences between GA₃ and PAC (Figure 8B). Notably, LOC104442168, annotated as abscisic acid receptor PYL9, showed a significant difference between treatments (FDR = 0.045), although its expression changes relative to the control were not statistically significant under either treatment. Two additional genes, LOC104415180 (annotated as major allergen Pru ar 1) and LOC104415211 (annotated as major strawberry allergen Fra a 1-3), exhibited significantly stronger expression responses under GA₃ than under PAC treatment (FDR = 0.0088 and 0.0201, respectively). LOC104415180 was significantly upregulated under GA₃ treatment (log₂FC = 2.22), whereas LOC104415211 was significantly upregulated under both GA₃ and PAC treatments (log₂FC = 4.92 and 3.57, respectively).

Similarly, the ethylene-activated signaling pathway (GO:0009873) was significantly enriched in the upregulated DEG sets of both treatments (Figure 7A). Of the 17 associated genes, 10 were significantly upregulated under both treatments, while six showed significant upregulation only under GA₃ treatment. Three genes annotated as ethylene-responsive transcription factors exhibited significant differences between GA₃ and PAC treatments (Figure 8C). Two ERF105-associated genes, LOC104443644 and LOC104443647, showed stronger expression responses under GA₃ than under PAC treatment. In particular, LOC104443647 was significantly upregulated under both treatments, with a greater expression change under GA₃ (log₂FC = 3.64) than PAC (log₂FC = 1.93; FDR for GA₃ versus PAC = 0.0061). Another gene, LOC108954020, annotated as ERF109, exhibited a pronounced increase under GA₃ treatment (log₂FC = 12.42) and a significant difference between treatments (FDR = 8.43 × 10⁻⁸), although its expression change under PAC was not statistically significant relative to the control.

Brassinosteroid-related processes also showed treatment-associated transcriptional differences. Brassinosteroid homeostasis (GO:0010268) and brassinosteroid biosynthetic process (GO:0016132) were significantly enriched in the GA₃-upregulated DEG set (Figure 7A). Among nine genes associated with brassinosteroid homeostasis, five were significantly upregulated under both treatments, while two exhibited significant differences between GA₃ and PAC (Figure 8D). Notably, LOC104448779, annotated as abscisic acid 8′-hydroxylase 1, displayed opposite expression responses, with significant upregulation under GA₃ (log₂FC = 2.29, FDR = 0.0029) and downregulation under PAC treatment (log₂FC = −2.53, FDR = 0.0041). This gene also showed a highly significant difference between treatments (FDR = 1.10 × 10⁻⁹). A second gene, LOC104421095, annotated as cytochrome P450 90A1, exhibited a significant difference between GA₃ and PAC treatments (FDR = 0.0064), although its expression changes relative to the control were not statistically significant under either treatment. Gene-level expression patterns associated with brassinosteroid biosynthesis are presented in Supplementary Figure S6C.

Additional hormone-associated transcriptional responses were observed in jasmonic acid and salicylic acid metabolism (GO:0009694 and GO:0009696, respectively), both of which were significantly enriched in the PAC-upregulated DEG set (Figure 7A). For each GO term, six genes were significantly upregulated under both treatments, while six additional genes showed significant upregulation only under PAC treatment. Three genes associated with each term exhibited significant expression differences between GA₃ and PAC treatments. The corresponding gene-level expression patterns are presented in Supplementary Figure S6A and S6B.

Hormone-related molecular functions exhibited additional enrichment patterns (Figure 7B). Abscisic acid binding (GO:0010427) and methyl jasmonate esterase activity (GO:0080032) were significantly enriched in the upregulated DEG sets of both treatments, whereas methyl salicylate esterase activity (GO:0080031) was significantly enriched in the PAC-upregulated DEG set. The corresponding gene-level expression patterns are presented in Supplementary Figure S6D–F. Complete gene-level expression statistics for the selected hormone-associated GO terms, including gene annotations, log₂ fold changes, and FDR values across all three comparisons, are provided in Supplementary Data7. Together, these findings reveal both shared and treatment-specific transcriptional responses across multiple hormone-related processes following GA₃ and PAC treatments. Shared responses were particularly evident in ABA and ethylene signaling, whereas distinct expression patterns were observed among genes associated with gibberellin biosynthesis, brassinosteroid homeostasis, and jasmonate and salicylate metabolism. These results highlight the complexity of hormone-associated transcriptional regulation under the two treatments.

### Global KEGG Pathway Enrichment Analysis

To further characterize the biological pathways associated with transcriptional responses to GA₃ and PAC treatments, KEGG pathway enrichment analysis was performed separately for upregulated and downregulated differentially expressed genes (DEGs) in each comparison. Of the 158 KEGG pathways tested, 39 unique pathways were significantly enriched (FDR < 0.05) in at least one of the six DEG sets. Specifically, 20 and 14 pathways were significantly enriched among GA₃-upregulated and GA₃-downregulated DEGs, respectively, compared with 20 and 7 pathways among PAC-upregulated and PAC-downregulated DEGs. In the direct GA₃-versus-PAC comparison, four significantly enriched pathways were identified in each of the upregulated and downregulated DEG sets. Comparative enrichment patterns across the six DEG sets are presented in Figure 9, while detailed enrichment profiles for individual groups are provided in Supplementary Figure S7. Complete enrichment results, including pathway identifiers, gene counts, fold enrichment, adjusted significance values, and associated gene IDs, are provided in Supplementary Data 8.

**Figure 9.**
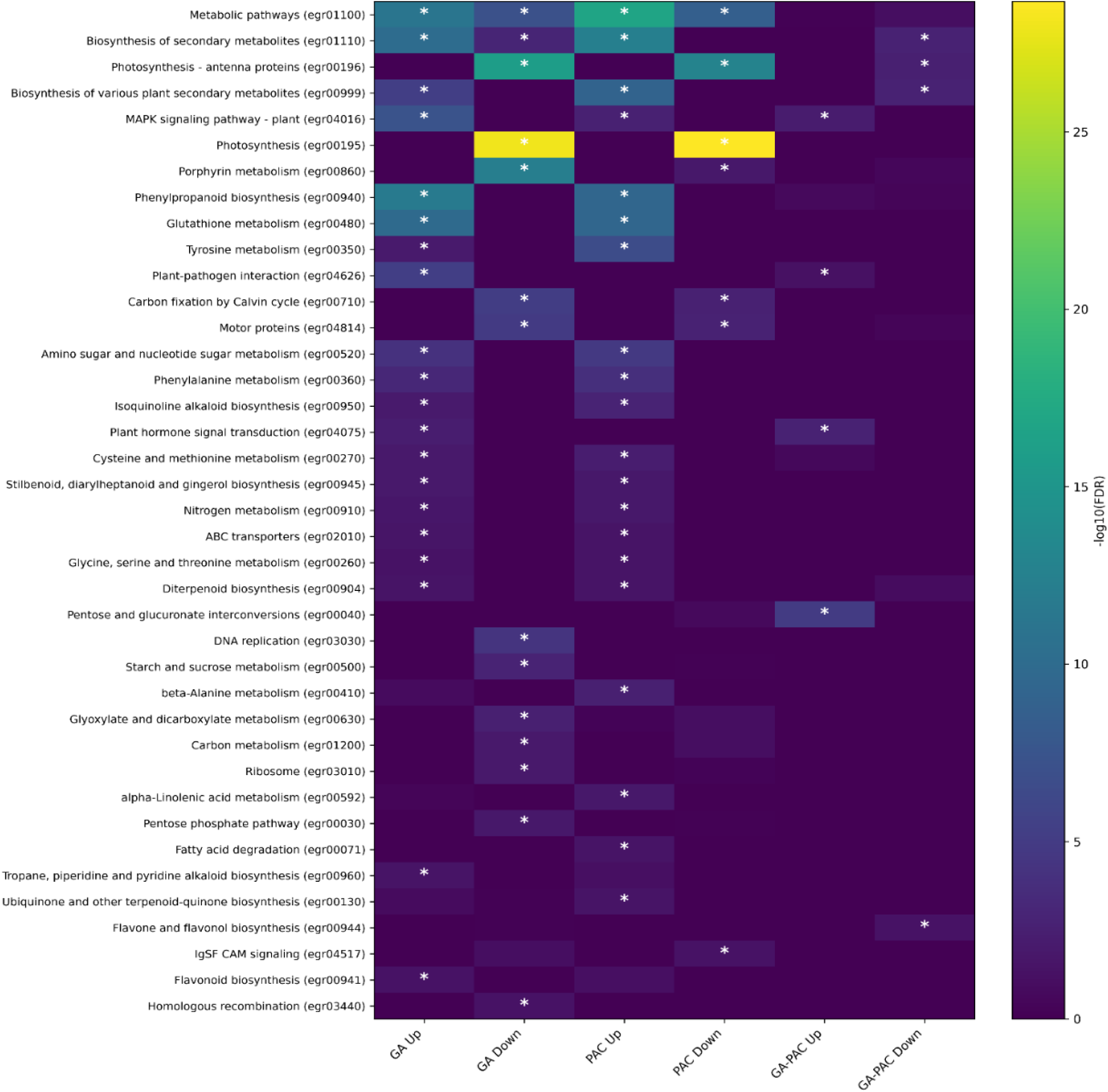
Comparative KEGG pathway enrichment analysis of differentially expressed genes in response to GA₃ and PAC treatments. Heatmap showing KEGG pathways identified across six DEG sets: GA Up, GA Down, PAC Up, PAC Down, GA–PAC Up, and GA–PAC Down. Rows represent KEGG pathways and columns represent DEG sets. Color intensity indicates the enrichment significance expressed as -log₁₀(FDR), with brighter colors corresponding to lower FDR values. Asterisks (*) indicate statistically significant enrichment (FDR < 0.05). Pathways shown were significantly enriched in at least one DEG set. GA–PAC denotes the direct comparison of GA₃-treated versus PAC-treated seedlings.

KEGG enrichment analysis revealed both shared and treatment-associated differences in metabolic and signaling pathways. Metabolic pathways (egr01100) were significantly enriched among both upregulated and downregulated DEGs under GA₃ and PAC treatments. Similarly, biosynthesis of secondary metabolites (egr01110) was significantly enriched in the GA₃-upregulated, GA₃-downregulated, and PAC-upregulated DEG sets, as well as in the downregulated DEG set of the direct GA₃-versus-PAC comparison. These findings indicate that both treatments were associated with transcriptional changes affecting broad metabolic processes, with different genes exhibiting increased or decreased expression. Additional shared enrichment among upregulated DEGs was observed in phenylpropanoid biosynthesis (egr00940), glutathione metabolism (egr00480), and MAPK signaling pathway (egr04016), indicating transcriptional responses involving secondary metabolism, antioxidant-related processes, and cellular signaling.

In contrast, photosynthesis-associated pathways were predominantly enriched among downregulated DEGs. Photosynthesis (egr00195) and photosynthesis–antenna proteins (egr00196) were significantly enriched in the downregulated DEG sets of both GA₃ and PAC treatments. Additional pathways, including carbon fixation by the Calvin cycle (egr00710) and motor proteins (egr04814), exhibited similar enrichment patterns. Furthermore, DNA replication (egr03030), starch and sucrose metabolism (egr00500), and the pentose phosphate pathway (egr00030) were significantly enriched only in the GA₃-downregulated DEG set among the six comparisons, highlighting treatment-associated differences in the transcriptional responses of metabolic and cellular processes.

Hormone-associated and defense-related pathways also exhibited distinct enrichment patterns. Plant hormone signal transduction (egr04075) was significantly enriched among GA₃-upregulated DEGs and among genes exhibiting higher expression under GA₃ than PAC. Plant-pathogen interaction (egr04626) and MAPK signaling pathway (egr04016) were also significantly enriched among GA₃-upregulated DEGs, with additional enrichment detected in the direct GA₃ vs PAC comparison. Diterpenoid biosynthesis (egr00904) was significantly enriched among upregulated DEGs under both treatments, indicating transcriptional responses involving genes associated with diterpenoid metabolism.

Overall, KEGG pathway enrichment revealed extensive transcriptional responses involving primary and secondary metabolism, photosynthesis-related processes, and cellular signaling under both GA₃ and PAC treatments. The enrichment of broad metabolic pathways among both upregulated and downregulated DEG sets highlights the complexity of treatment-associated transcriptional responses. Although several pathways were shared between treatments, differences in enrichment patterns across the six DEG sets indicated variation in the biological processes represented among differentially expressed genes.

To provide a more focused biological interpretation, three pathways were prioritized for subsequent gene-level analysis: plant hormone signal transduction (egr04075), biosynthesis of secondary metabolites (egr01110), and MAPK signaling pathway (egr04016). These pathways were selected based on their enrichment patterns and biological relevance to hormone regulation, secondary metabolism, and stress-associated signaling. Broad metabolic categories were retained in the global enrichment analysis, whereas detailed gene-level investigation focused on pathways directly relevant to the major biological themes of the study.

### Transcriptional Responses of Hormone Signaling Components

The plant hormone signal transduction pathway (egr04075) contained 91 genes representing 35 distinct KEGG Orthology (KO) identifiers, distributed across multiple hormone-related branches. Auxin- and brassinosteroid-associated genes constituted the largest groups, comprising 29 and 20 genes, respectively, followed by salicylic acid (9 genes), jasmonic acid (8 genes), ethylene (4 genes), gibberellin-related components (4 genes), abscisic acid (3 genes), and cytokinin (2 genes). The remaining 12 genes were classified as other/shared signaling components (Supplementary Table S5). Analysis of transcriptional responses revealed that 18 genes were significantly upregulated and four were downregulated under both GA₃ and PAC treatments, whereas 38 and 11 genes were exclusively upregulated and downregulated under GA₃ treatment, respectively. In contrast, six genes were exclusively upregulated and 12 were exclusively downregulated under PAC treatment. Furthermore, 24 genes exhibited significant differential expression between GA₃ and PAC treatments (Figure 10A; Supplementary Data 9).

**Figure 10.**
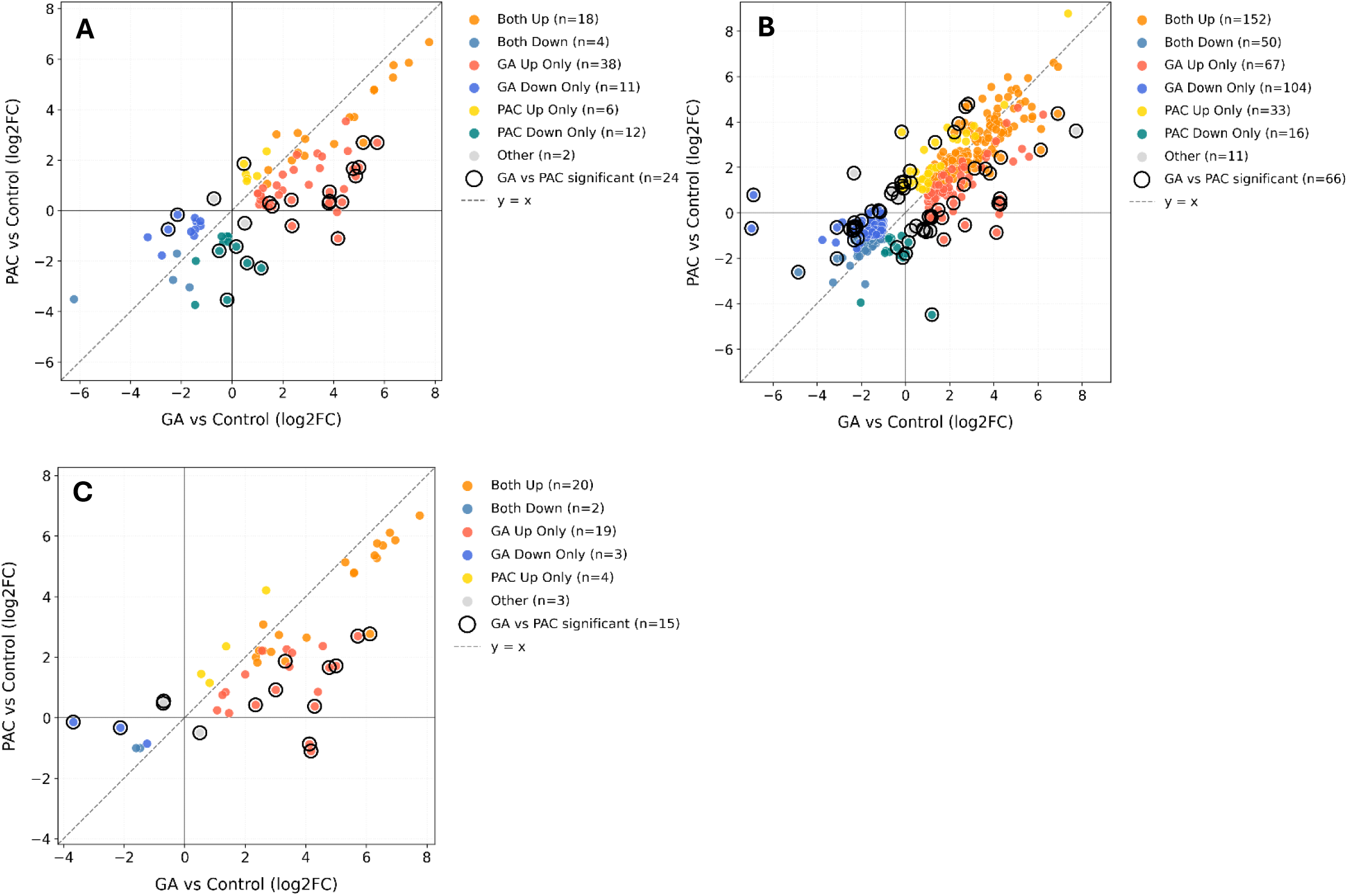
Transcriptional response patterns of genes associated with three KEGG pathways following GA₃ and PAC treatments. Scatter plots showing log₂ fold changes of genes associated with **(A)** plant hormone signal transduction (egr04075; 91 genes), **(B)** biosynthesis of secondary metabolites (egr01110; 433 genes), and **(C)** MAPK signaling pathway (egr04016; 51 genes). The x- and y-axes represent GA₃ versus control and PAC versus control, respectively. Colors indicate differential expression patterns based on |log₂FC| ≥ 1 and FDR ≤ 0.05. Black-outlined circles identify genes exhibiting significant differential expression between GA₃ and PAC treatments (24 genes in A, 66 genes in B, and 15 genes in C). The dashed diagonal line (y = x) indicates equal log₂ fold changes punder both treatments.

Auxin-associated genes displayed heterogeneous transcriptional responses to the two treatments (Figure 11A; Supplementary Table S6, Supplementary Data 9). Among the 29 genes, 11 were significantly upregulated and seven were downregulated following GA₃ treatment, whereas five were upregulated and 12 were downregulated following PAC treatment. Notably, four of the five AUX/IAA-annotated genes were significantly downregulated under PAC treatment, while only one was significantly upregulated under GA₃ treatment. Three AUX/IAA genes exhibited significantly higher expression under GA₃ than PAC. The SAUR gene family also showed contrasting responses, with six upregulated and three downregulated genes under GA₃ treatment, compared with four upregulated and five downregulated genes under PAC treatment. Furthermore, two TMK-annotated genes exhibited significantly higher expression under GA₃ than PAC. In contrast, GH3-associated genes showed mixed responses under GA₃ treatment, with two upregulated and two downregulated genes, whereas none exhibited significant differential expression under PAC treatment. These findings demonstrate treatment-associated differences in the transcriptional regulation of multiple auxin-responsive components, particularly AUX/IAA, SAUR, and TMK genes.

**Figure 11.**
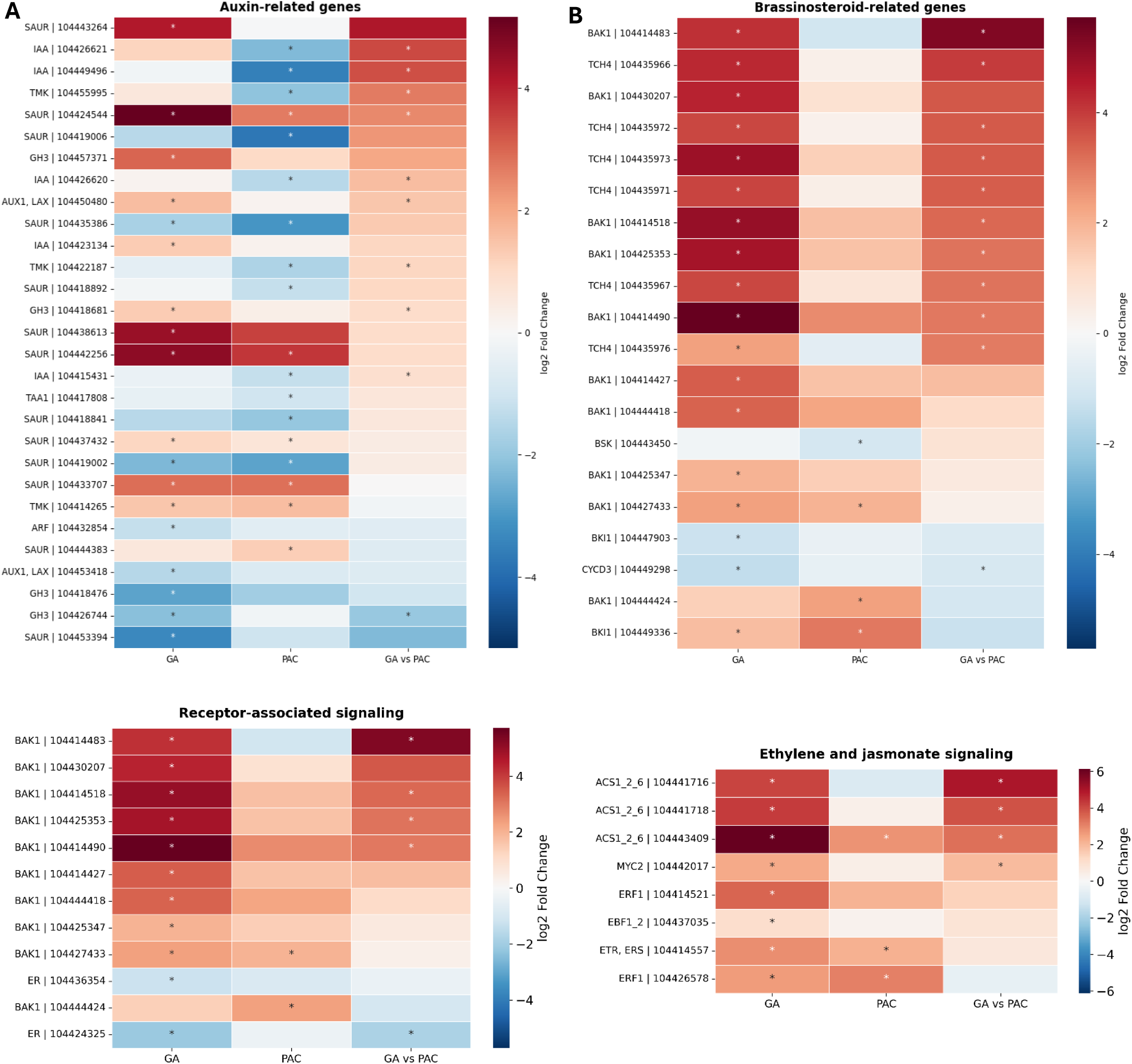
Differential expression patterns of hormone- and MAPK signaling-associated genes following GA₃ and PAC treatments. Heatmaps showing log₂ fold changes of **(A)** 29 auxin-associated genes and **(B)** 20 brassinosteroid-associated genes from the plant hormone signal transduction pathway (egr04075), and **(C)** 12 receptor-associated signaling genes and **(D)** 8 ethylene- and jasmonate-associated signaling genes from the plant MAPK signaling pathway (egr04016). Gene expression patterns are presented for GA₃ versus control, PAC versus control, and GA₃ versus PAC comparisons. Red and blue indicate positive and negative log₂ fold changes, respectively. Asterisks indicate significantly differentially expressed genes (|log₂FC| ≥ 1 and FDR < 0.05). Genes are labeled with their KEGG-annotated protein names and NCBI Gene IDs.

Brassinosteroid-associated genes exhibited a more pronounced transcriptional response to GA₃ treatment (Figure 11B; Supplementary Table S7, Supplementary Data 9). Of the 20 genes assigned to this branch, 16 were significantly upregulated and two were downregulated under GA₃ treatment, compared with three upregulated and one downregulated gene under PAC treatment. Among the ten BAK1-annotated genes, nine were significantly upregulated following GA₃ treatment, whereas only two were upregulated under PAC treatment. Four BAK1 genes also exhibited significantly higher expression under GA₃ than PAC. Similarly, all six TCH4-annotated genes were significantly upregulated under GA₃ treatment, while none showed significant upregulation under PAC treatment. All six TCH4 genes exhibited significantly higher expression under GA₃ than PAC. In contrast, the BKI1, BSK, and CYCD3 components displayed more variable transcriptional responses. These results indicate that GA₃ treatment was associated with stronger transcriptional induction of selected brassinosteroid-related components, particularly BAK1 and TCH4.

Additional hormone-related branches exhibited distinct expression patterns. All four ethylene-associated genes were significantly upregulated under GA₃ treatment, compared with two under PAC treatment. Among the nine salicylic acid-associated genes, eight were upregulated under GA₃ and seven under PAC, with no significantly downregulated genes in either treatment. Jasmonic acid-associated genes showed more heterogeneous responses, with six upregulated and two downregulated under GA₃ treatment, compared with two upregulated genes under PAC treatment. In contrast, relatively few significant transcriptional changes were detected among the genes assigned to abscisic acid, cytokinin, and gibberellin signaling branches.

Collectively, gene-level analysis of egr04075 revealed substantial differences in the transcriptional responses of hormone signaling components to GA₃ and PAC treatments. The most prominent differences involved auxin-associated genes, particularly AUX/IAA and TMK, and brassinosteroid-associated genes, particularly BAK1 and TCH4. These results suggest that GA₃ and PAC treatments differentially influence the expression of genes involved in hormone-associated regulatory and growth-related processes.

### Transcriptional Responses of Secondary Metabolism-Associated Genes

The KEGG biosynthesis of secondary metabolites pathway (egr01110) contained 433 genes representing 211 distinct KEGG Orthology (KO) identifiers. Gene-level analysis revealed substantial transcriptional responses to both GA₃ and PAC treatments. Among these genes, 152 were significantly upregulated and 50 were downregulated under both treatments. In addition, 67 genes were exclusively upregulated and 104 were exclusively downregulated under GA₃ treatment, whereas 33 and 16 genes were exclusively upregulated and downregulated under PAC treatment, respectively. A total of 66 genes exhibited significant differential expression between GA₃ and PAC treatments (Figure 10B; Supplementary Data 9).

Because egr01110 encompasses a broad range of biosynthetic processes, a more detailed analysis was performed to identify specific pathways associated with secondary metabolite biosynthesis. The 433 genes mapped to egr01110 were cross-referenced with other KEGG pathways, revealing 101 overlapping pathways. Among these, 19 candidate pathways were identified based on their involvement in specialized metabolism and related biosynthetic processes. These pathways were further evaluated according to the number of genes shared with egr01110 and their differential expression patterns under GA₃ and PAC treatments. Pathways containing at least five shared genes, including at least two genes exhibiting significant differential expression between GA₃ and PAC treatments (|log₂FC| ≥ 1, FDR < 0.05), were prioritized for further analysis. Based on these criteria, six pathways were selected: phenylpropanoid biosynthesis (egr00940), biosynthesis of various plant secondary metabolites (egr00999), diterpenoid biosynthesis (egr00904), flavone and flavonol biosynthesis (egr00944), carotenoid biosynthesis (egr00906), and brassinosteroid biosynthesis (egr00905) (Supplementary Data 10)

Among the six selected pathways, phenylpropanoid biosynthesis (egr00940) exhibited the largest number of genes shared with egr01110 (75 genes), including 16 differentially expressed genes in the direct GA₃ vs PAC comparison. These differences were primarily associated with peroxidases (K00430), with eight genes showing higher expression under GA₃ and two under PAC, and COMT (K13066), with four genes showing higher expression under PAC. In contrast, PAL and CAD genes were predominantly upregulated under both treatments without significant differences between them (Figure 12A; Supplementary Table S8).

**Figure 12.**
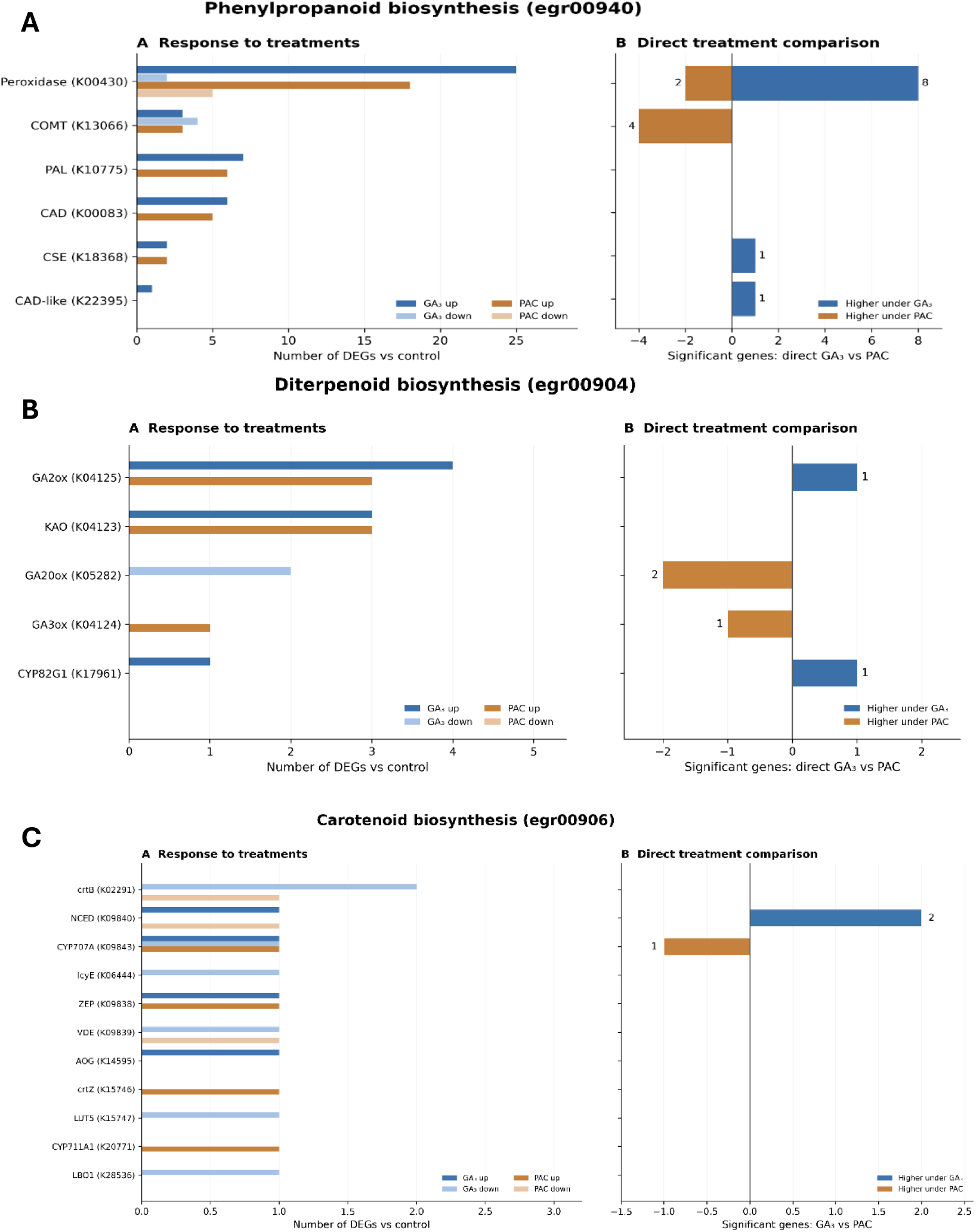
**Differential expression patterns of genes associated with selected secondary metabolite biosynthetic pathways following GA₃ and PAC treatments**. Bar plots showing the transcriptional responses of genes assigned to **(A)** phenylpropanoid biosynthesis (egr00940), **(B)** diterpenoid biosynthesis (egr00904), and **(C)** carotenoid biosynthesis (egr00906). For each pathway, the left panel shows the numbers of significantly upregulated and downregulated genes under GA₃ and PAC treatments relative to the control, while the right panel shows the numbers of genes exhibiting significantly higher expression under GA₃ or PAC in the direct comparison. Genes are grouped according to their KEGG Orthology (KO) identifiers and annotated protein functions. Differentially expressed genes were identified using |log₂FC| ≥ 1 and FDR < 0.05.

Hormone-related biosynthetic pathways also exhibited distinct transcriptional responses. In diterpenoid biosynthesis (egr00904), five of 12 genes differed significantly between treatments, including two GA20ox genes (K05282) with lower expression under GA₃ and one GA2ox gene (K04125) with higher expression under GA₃. Carotenoid biosynthesis (egr00906) contained three differentially expressed genes among 14 genes, including two NCED genes (K09840) with higher expression under GA₃ and one CYP707A gene (K09843) with higher expression under PAC, suggesting differences in the transcriptional regulation of ABA-related metabolism. Similarly, brassinosteroid biosynthesis (egr00905) contained two differentially expressed genes among five genes, associated with CYP90A1/CPD (K09588) and CYP85A1/BR6OX1 (K09590), both showing higher expression under PAC (Figure 12B-C; Supplementary Tables S9, S10, and S13).

Among the remaining pathways, biosynthesis of various plant secondary metabolites (egr00999) contained eight differentially expressed genes among 41 genes, including PAC-associated increases in DMAS1 (K22374) and aroDE/DHQ-SDH (K13832) and a GA₃-associated increase in CYP716A (K20667). Flavone and flavonol biosynthesis (egr00944) contained four differentially expressed genes among nine genes, all associated with COMT and showing higher expression under PAC. These COMT genes also mapped to phenylpropanoid biosynthesis, indicating overlapping pathway annotations rather than independent transcriptional responses (Supplementary Tables S11–S12).

### Transcriptional Responses of MAPK Signaling-Associated Genes

The plant MAPK signaling pathway (egr04016) contained 51 genes representing 23 distinct KEGG Orthology (KO) identifiers. Among these genes, 20 were significantly upregulated and two were downregulated under both GA₃ and PAC treatments. An additional 19 genes were upregulated and three were downregulated exclusively under GA₃ treatment, whereas four genes were upregulated exclusively under PAC treatment. Direct comparison between GA₃ and PAC identified 15 differentially expressed genes (Figure 10C; Supplementary Data 9).

To further characterize these transcriptional responses, the 51 genes were classified into five functional groups based on their KO annotations and associated biological functions: defense and stress responses (21 genes), receptor-associated signaling (12 genes), ethylene and jasmonate signaling (8 genes), ABA and other regulators (7 genes), and MAPK cascade and regulators (3 genes) (Supplementary Table S14).

Defense- and stress-associated genes exhibited substantial transcriptional responses to both treatments. Of the 21 genes assigned to this group, 19 were significantly upregulated and one was downregulated under GA₃ treatment, compared with 15 upregulated and one downregulated under PAC treatment. All eight PR1-annotated genes were significantly upregulated under GA₃ treatment, compared with six under PAC. Similarly, five of the six CHIB-annotated genes were upregulated under both treatments. Both WRKY33-annotated genes were significantly upregulated under GA₃ and PAC treatments, although one exhibited significantly higher expression under GA₃ in the direct comparison (Supplementary Tables S14–S15).

Receptor-associated signaling components exhibited more pronounced differences between treatments (Figure 11C). Among the 12 genes assigned to this group, nine were significantly upregulated and two were downregulated under GA₃ treatment, compared with two upregulated genes under PAC treatment. Notably, BAK1-annotated genes, also identified among the brassinosteroid-associated components of the plant hormone signal transduction pathway (egr04075), were represented in egr04016. Of the ten BAK1-annotated genes, nine were significantly upregulated under GA₃ treatment, compared with two under PAC, and four exhibited significantly higher expression under GA₃ in the direct comparison (Figure 11B–C; Supplementary Table S15).

Ethylene- and jasmonate-associated signaling genes also exhibited distinct transcriptional responses (Figure 11D). All eight genes assigned to this group were significantly upregulated under GA₃ treatment, compared with three under PAC. Four genes exhibited significantly higher expression under GA₃ than PAC, including three ACS1/2/6-annotated genes and one MYC2-annotated gene. In addition, the OXI1-annotated gene, classified among MAPK cascade and signaling regulators, showed significantly higher expression under GA₃ than PAC (Supplementary Tables S14–S15).

Collectively, these findings indicate that GA₃ treatment was associated with broader transcriptional responses among MAPK pathway-associated genes, particularly those involved in receptor-associated signaling, ethylene biosynthesis, and defense-related processes. The presence of BAK1-annotated genes in both egr04075 and egr04016 further highlights the overlap between hormone- and MAPK-associated signaling components.

## Discussion

Transcriptomic analysis revealed extensive changes in gene expression following GA₃ and PAC treatments in *Eucalyptus occidentalis* seedlings, with GA₃ inducing a broader transcriptional response than PAC. Despite differences in the numbers of differentially expressed genes, the two treatments shared substantial transcriptional responses. Gene Ontology (GO) enrichment analysis indicated that these responses involved photosynthesis, redox-related metabolism, protein phosphorylation, transcriptional regulation, and hormone-associated processes.

One of the most prominent shared responses was the enrichment of photosynthesis-related GO terms among downregulated genes under both treatments, including photosynthesis (GO:0015979), light harvesting in photosystem I (GO:0009768), and chloroplast-associated components. Given that GA₃ promotes gibberellin signaling whereas PAC inhibits gibberellin biosynthesis, these similar transcriptional responses may reflect common physiological adjustments to altered hormonal conditions. However, reduced transcript abundance of photosynthesis-associated genes does not necessarily indicate reduced photosynthetic activity.

In contrast, upregulated genes were enriched for glutathione metabolism, protein phosphorylation, and transcriptional regulation, suggesting changes in redox homeostasis and cellular signaling. GA₃ treatment also exhibited a broader range of enriched GO terms, particularly among downregulated genes associated with photosynthetic processes, microtubule-related functions, and cell wall metabolism. These differences suggest more extensive transcriptional reprogramming under GA₃ treatment, although comparisons of enrichment counts should account for differences in DEG set sizes and GO annotation structure.

Hormone-related GO enrichment further revealed both shared and contrasting responses between treatments. Notably, two GA20ox genes were strongly downregulated following GA₃ application, whereas a GA3ox gene was significantly upregulated under PAC treatment. These contrasting expression patterns are consistent with potential feedback regulation of gibberellin biosynthesis, whereby exogenous GA₃ may suppress endogenous biosynthetic gene expression, while PAC-induced inhibition of gibberellin biosynthesis may trigger compensatory transcriptional responses [25].

Despite their contrasting effects on gibberellin metabolism, both treatments showed significant enrichment of ABA-activated and ethylene-activated signaling pathways among upregulated genes [26]. In particular, 21 of 28 ABA-associated genes were upregulated under both treatments, indicating substantial overlap in their transcriptional responses. Nevertheless, selected ethylene-responsive transcription factors, including ERF105 and ERF109, exhibited stronger expression responses under GA₃ than PAC, suggesting treatment-dependent regulation of specific ethylene-associated components.

Brassinosteroid-related GO terms, including brassinosteroid homeostasis and biosynthesis, were significantly enriched among GA₃-upregulated genes. Differential expression of genes annotated as cytochrome P450 90A1 and abscisic acid 8′-hydroxylase 1 further indicated treatment-associated changes in hormone-related metabolic regulation. In contrast, jasmonic acid and salicylic acid metabolic processes were significantly enriched among PAC-upregulated genes, together with molecular functions associated with methyl jasmonate and methyl salicylate metabolism. These findings suggest that PAC treatment was associated with distinct transcriptional responses involving hormone-related metabolic processes potentially linked to plant defense. However, the observed expression patterns do not establish corresponding changes in hormone concentrations or pathway activities.

Collectively, GO enrichment analysis revealed overlapping transcriptional responses involving photosynthetic processes, redox metabolism, and cellular signaling, alongside treatment-associated differences in hormone-related regulation. The contrasting expression of gibberellin biosynthetic genes and the shared or differential responses of ABA-, ethylene-, brassinosteroid-, jasmonate-, and salicylate-associated genes suggest potential interactions among multiple hormonal regulatory networks. These findings provide a functional basis for further interpretation of hormone signaling, secondary metabolism, and stress-associated responses identified through KEGG pathway analysis. KEGG pathway enrichment and gene-level analyses provided further insight into the transcriptional responses of *Eucalyptus occidentalis* seedlings to GA₃ and PAC treatments. Both treatments affected pathways associated with metabolism, photosynthesis, hormone signaling, and stress-related processes, although their expression patterns differed. In particular, plant hormone signal transduction (egr04075), MAPK signaling (egr04016), and biosynthesis of secondary metabolites (egr01110) revealed distinct yet potentially interconnected regulatory responses.

Gene-level analysis of plant hormone signal transduction (egr04075) revealed differences in auxin- and brassinosteroid-associated responses. Auxin-related genes exhibited heterogeneous expression patterns, particularly among AUX/IAA, SAUR, and TMK components. Auxin signaling is a central regulator of plant growth and development, with AUX/IAA proteins participating in the transcriptional control of auxin responses [27]. Several AUX/IAA genes were downregulated under PAC but showed relatively higher expression under GA₃, suggesting differences in auxin-responsive transcriptional regulation. Similarly, differential expression of SAUR and TMK genes suggests treatment-dependent regulation of components associated with auxin-mediated growth.

Brassinosteroid-associated genes showed a particularly strong response to GA₃. Most BAK1-annotated genes and all six TCH4-annotated genes were significantly upregulated under GA₃, with several showing higher expression than under PAC. BAK1 participates in receptor-mediated signaling, including brassinosteroid and immune responses, whereas TCH4 is associated with cell wall modification [28]. Their transcriptional induction suggests that GA₃ may influence receptor-associated signaling and cell wall-related growth regulation.

The overlap between plant hormone signal transduction (egr04075) and MAPK signaling (egr04016) suggests a transcriptional connection between hormone-associated regulation and stress-related responses. Of the 28 genes shared between these pathways, seven exhibited significant differential expression between GA₃ and PAC treatments. Four BAK1-annotated genes and one MYC2-annotated gene showed higher expression under GA₃, whereas two ABA-associated components, PP2C and PYL, displayed opposite expression differences between treatments. In parallel, defense-associated genes, including PR1, CHIB, and WRKY33, responded transcriptionally to both treatments.

Additional differences were observed in ethylene-associated components of the MAPK pathway. Three ACS1/2/6-annotated genes showed significantly higher expression under GA₃ than PAC. Because ACS enzymes participate in ethylene biosynthesis, these findings suggest potential transcriptional regulation of ethylene production-related components. Together with the differential expression of MYC2 and OXI1, these results indicate stronger transcriptional responses involving several hormone- and defense-associated regulators under GA₃ treatment.

The biosynthesis of secondary metabolites pathway (egr01110) exhibited extensive transcriptional changes under both treatments. Among the selected specialized metabolic pathways, phenylpropanoid biosynthesis (egr00940) was particularly notable because of its substantial gene overlap and treatment-dependent expression differences.

Several peroxidase genes showed higher expression under GA₃, whereas COMT-associated genes predominantly exhibited higher expression under PAC. Peroxidases participate in oxidative reactions and cell wall-associated metabolism, while COMT contributes to phenylpropanoid methylation reactions, including those associated with lignin biosynthesis. These contrasting patterns suggest differential regulation of phenylpropanoid-associated processes. Meanwhile, the predominantly shared upregulation of PAL- and CAD-associated genes indicates common transcriptional responses in this pathway. Together, these findings suggest that both treatments influence secondary metabolic processes, potentially associated with cell wall regulation and plant defense, but with distinct responses in specific enzymatic components.

Analysis of diterpenoid biosynthesis (egr00904) further supported treatment-associated differences in gibberellin metabolism. Two GA20ox genes showed lower expression under GA₃, whereas a GA3ox gene showed higher expression under PAC. Additionally, a GA2ox-associated gene exhibited higher expression under GA₃ than PAC. Because GA20ox and GA3ox participate in GA biosynthesis while GA2ox contributes to GA deactivation, these contrasting patterns suggest potential feedback and compensatory regulation of gibberellin metabolism.

Other hormone-related biosynthetic pathways also showed treatment-dependent responses. In carotenoid biosynthesis (egr00906), two NCED-associated genes exhibited higher expression under GA₃, whereas a CYP707A-associated gene showed higher expression under PAC. Given their respective roles in ABA biosynthesis and catabolism, these differences suggest distinct transcriptional adjustments in ABA metabolism. Similarly, CYP90A1/CPD- and CYP85A1/BR6OX1-associated genes showed higher expression under PAC, indicating differential regulation of brassinosteroid biosynthesis-related components.

Collectively, KEGG analyses revealed interconnected transcriptional responses involving hormone signaling, growth-associated regulation, defense-related processes, and secondary metabolism. Although both treatments shared several responses, GA₃ and PAC differed in the regulation of auxin- and brassinosteroid-associated components, ethylene biosynthesis-related genes, phenylpropanoid metabolism, and hormone biosynthetic pathways. These findings suggest that changes in gibberellin-related conditions are accompanied by broader transcriptional adjustments across multiple regulatory networks. Further biochemical and physiological analyses would help clarify the functional consequences of these responses.

## Declarations

### Ethics approval and consent to participate

Not applicable.

### Consent for publication

Not applicable.

### Availability of Data and Materials

The raw paired-end RNA-seq data generated in this study have been deposited in the NCBI Sequence Read Archive (SRA) under BioProject accession number <u>PRJNA1564038</u>. The dataset comprises nine sequencing runs (SRR41835420–SRR41835428), representing three biological replicates each for the control, GA₃-treated, and paclobutrazol (PAC)-treated groups. The associated BioSample accession numbers are SAMN65393549– SAMN65393557. The data are currently scheduled for public release on February 18, 2027.

The custom Python scripts used for Gene Ontology (GO) and KEGG pathway enrichment analyses, comparative transcriptomic analyses, and generation of figures are publicly available on GitHub at: https://github.com/farshid61/Eucalyptus-GO-KEGG-Analysis.

## Author’s Contributions

**H.B., F.C.M., and F.B.T.** contributed equally to this work and share first authorship. H.B. contributed to conceptualization, methodology, and investigation. F.C.M. contributed to formal analysis, data curation, writing, review, and editing. F.B.T. contributed to computational methodology, software, formal analysis, data curation, visualization and writing. K.E.M. contributed to writing, review, and editing. I.A., R.F., M.M., S.B., and E.S. contributed to review and editing. All authors read and approved the final manuscript.

