## Supplementary Figures for "Transcriptomic Insights into the Response of *Eucalyptus occidentalis* to Exogenous Gibberellin Application"

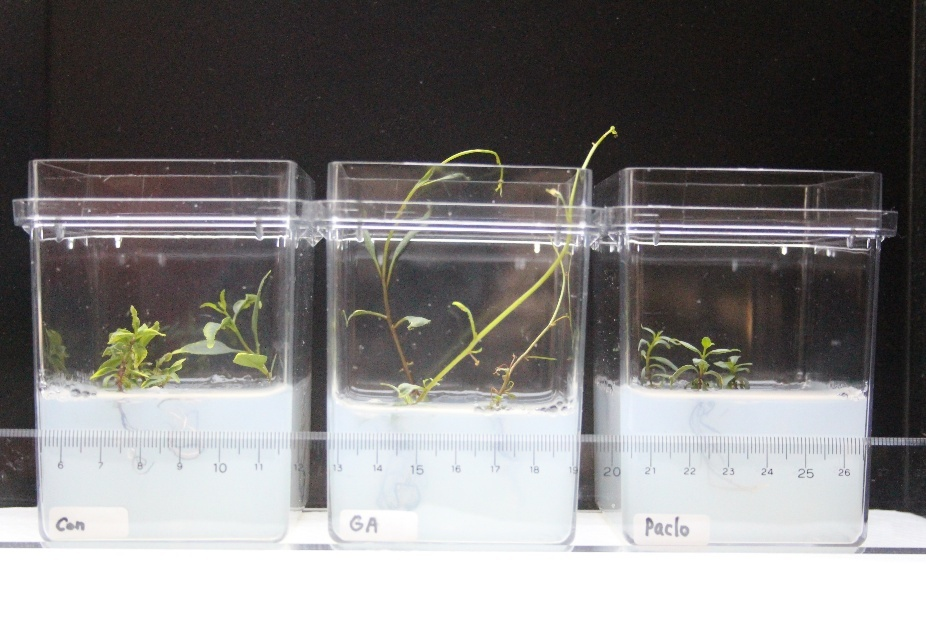

**Supplementary Figure S1. Phenotypic responses of *Eucalyptus occidentalis* seedlings to gibberellic acid and paclobutrazol treatments.** Representative *Eucalyptus occidentalis* seedlings from the untreated control (left), GA₃-treated (middle), and paclobutrazol (PAC)-treated (right) groups. Two-month-old seedlings were treated with 1 mM GA₃ or PAC by immersion for 60 min and subsequently returned to the growth medium. GA₃-treated seedlings exhibited visibly greater stem elongation than control and PAC-treated seedlings, whereas PAC-treated seedlings displayed a more compact growth phenotype.

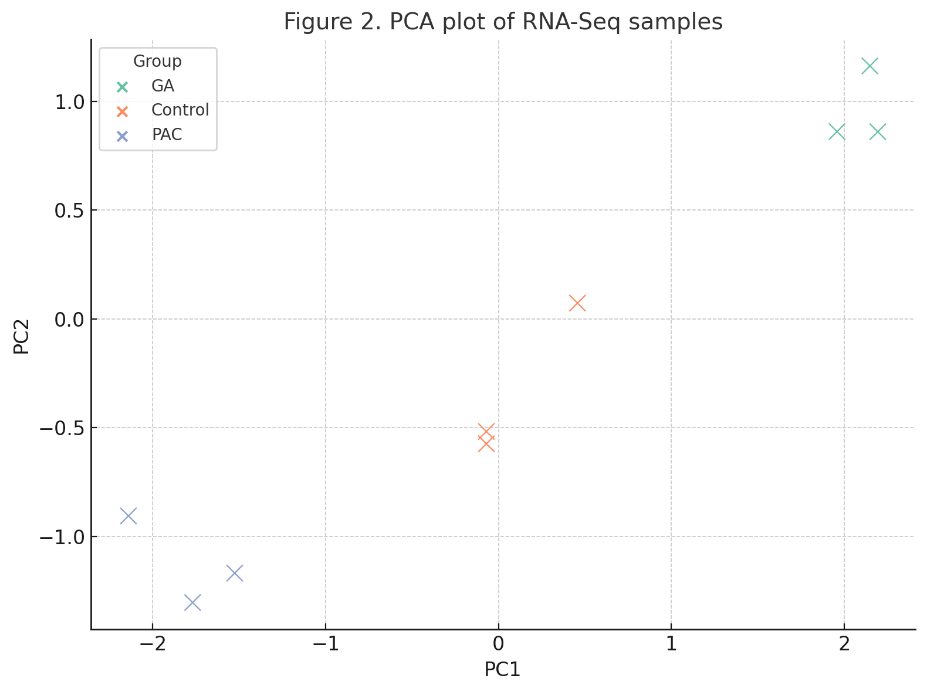

**Supplementary Figure S2. Principal component analysis (PCA) of RNA-seq samples from *Eucalyptus occidentalis* seedlings.**

PCA showing the distribution of three RNA-seq samples from each treatment group: untreated control, GA₃, and PAC. The samples exhibited treatment-associated separation, with GA₃-treated samples clustering separately from PAC-treated samples and controls.

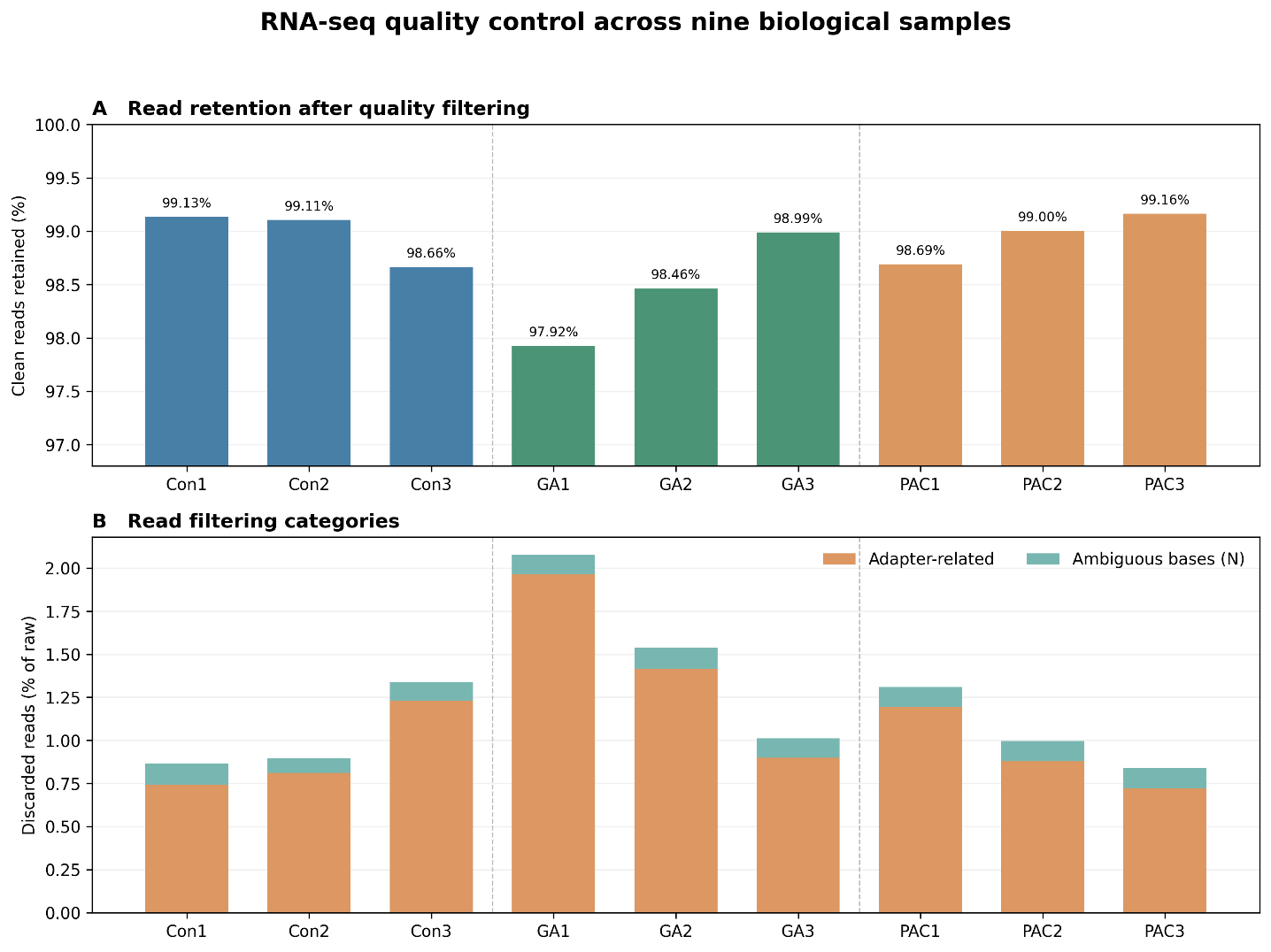

**Supplementary Figure S3. RNA-seq read quality filtering across nine biological samples of Eucalyptus occidentalis.** **(A)** Percentage of sequencing reads retained after quality filtering. **(B)** Percentage of reads removed due to adapter contamination or ambiguous nucleotides (N). Three biological replicates were analyzed for each experimental group: untreated control (Con1–Con3), gibberellic acid-treated (GA1–GA3), and paclobutrazol-treated (PAC1–PAC3).

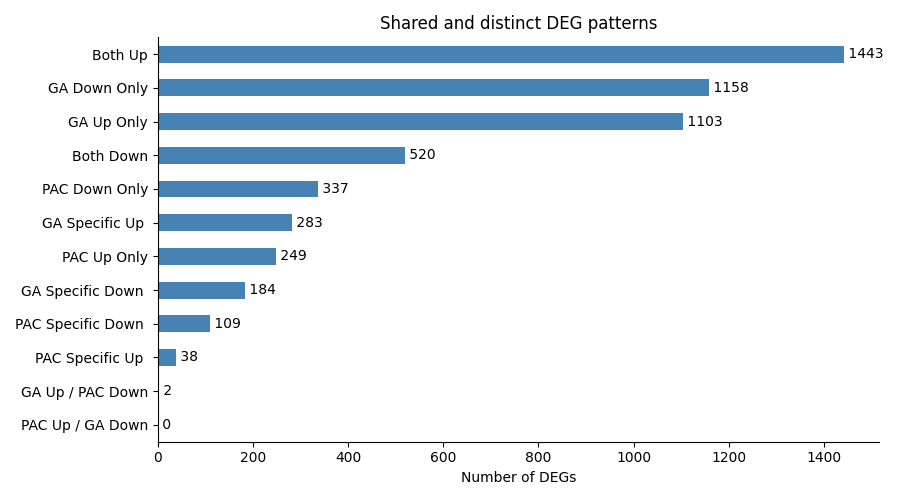

**Supplementary Figure S4.** Differentially expressed genes (DEGs) were identified using |log₂FC| ≥ 1 and FDR ≤ 0.05. “Both Up” and “Both Down” represent genes showing the same direction of differential expression in GA₃ versus control and PAC versus control comparisons. “Only” indicates genes differentially expressed in one treatment-versus-control comparison but not in the other, regardless of direction. “Specific” represents subsets of these nonoverlapping genes that additionally showed significant differential expression in the expected direction in the direct GA₃ versus PAC comparison. Therefore, the “Specific” categories are subsets of the corresponding “Only” categories and should not be added to them.

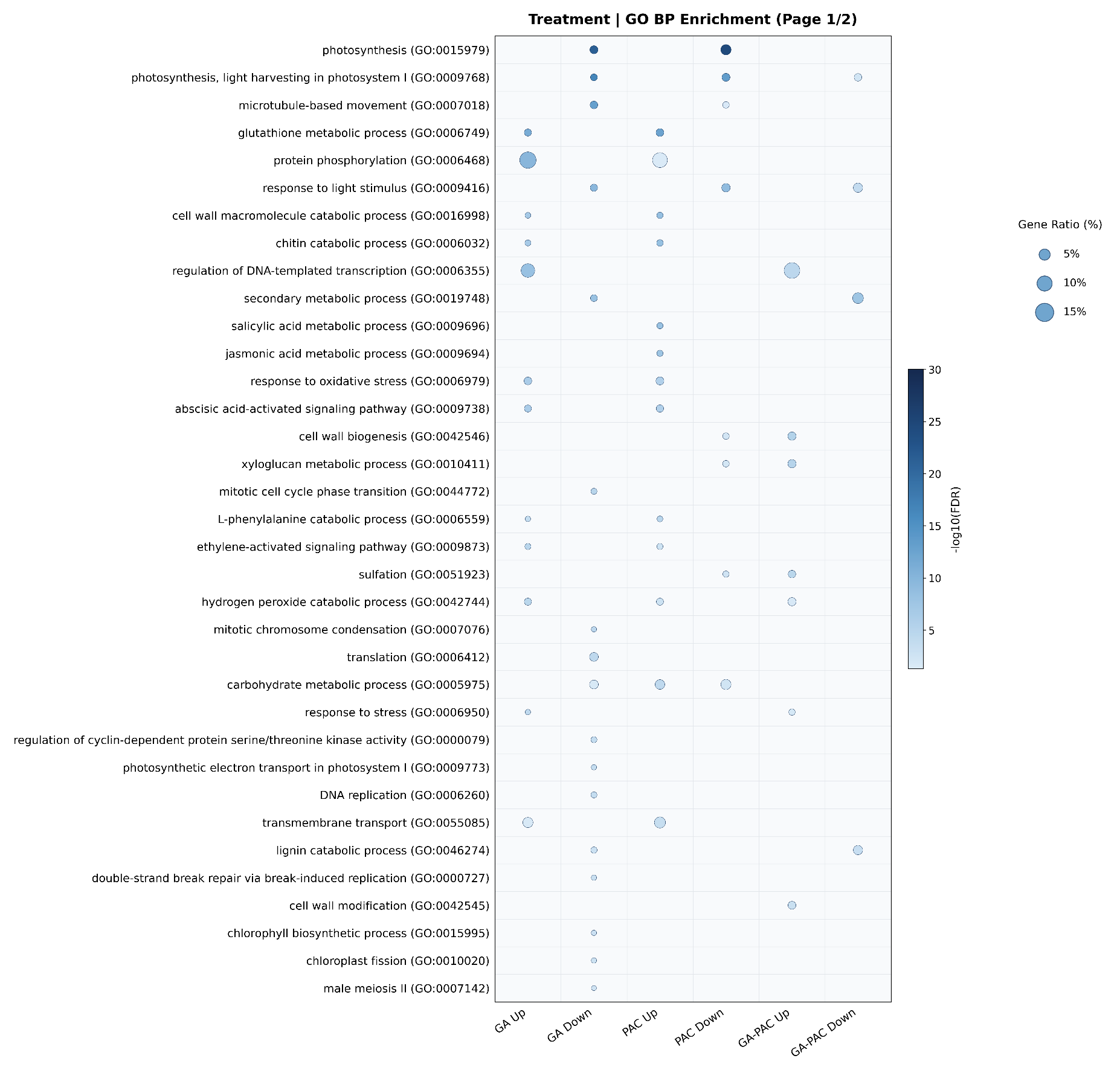

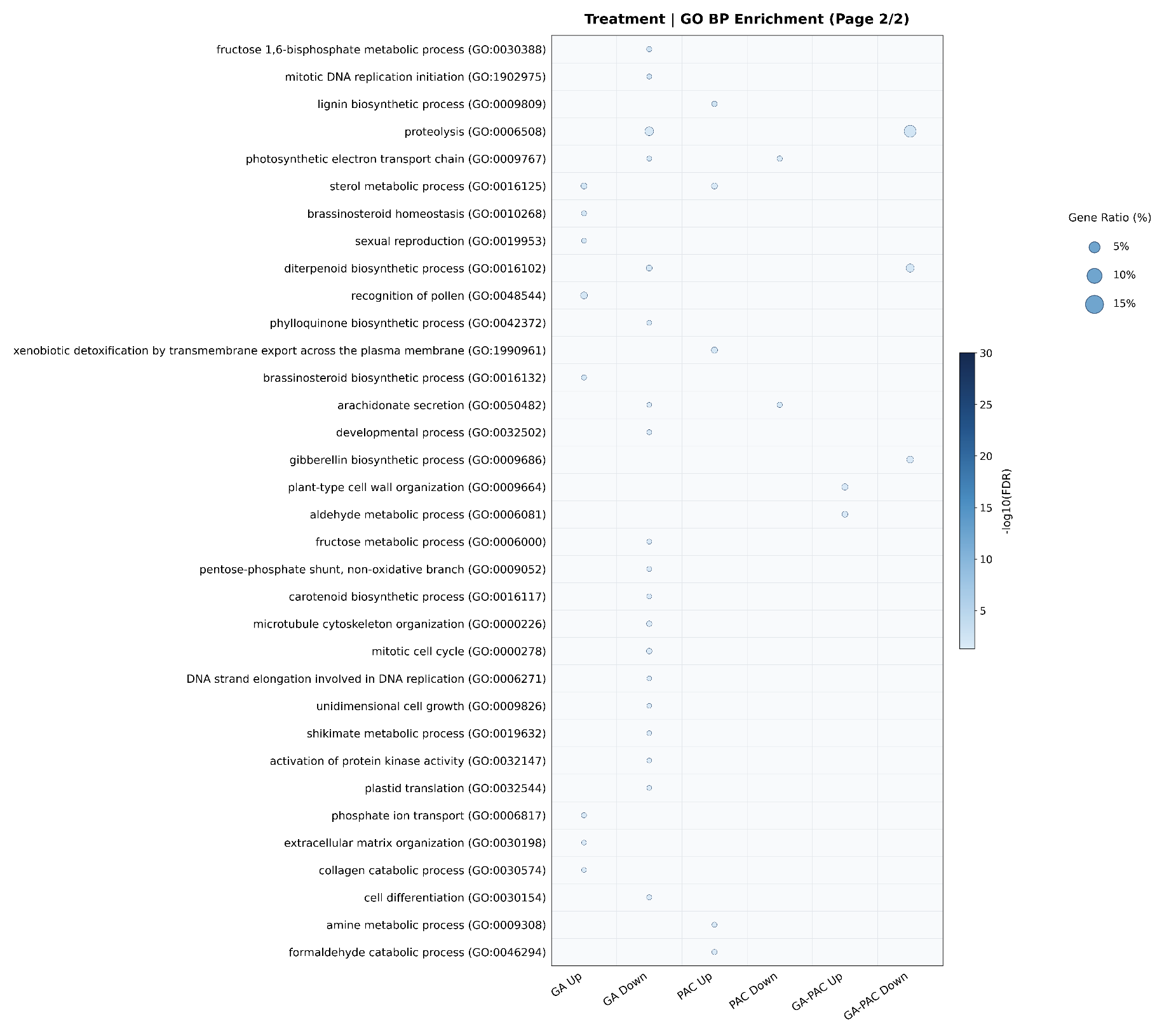

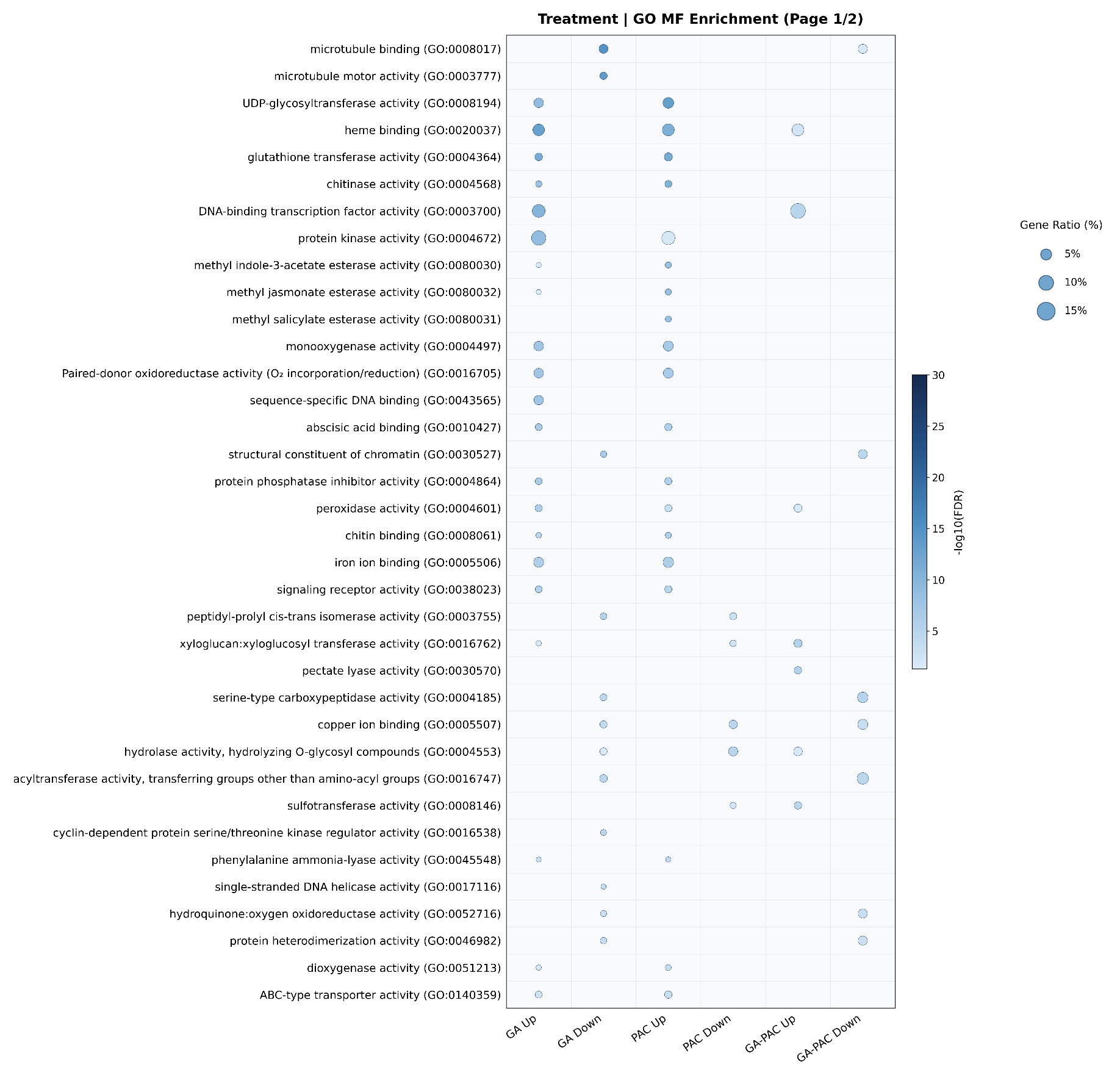

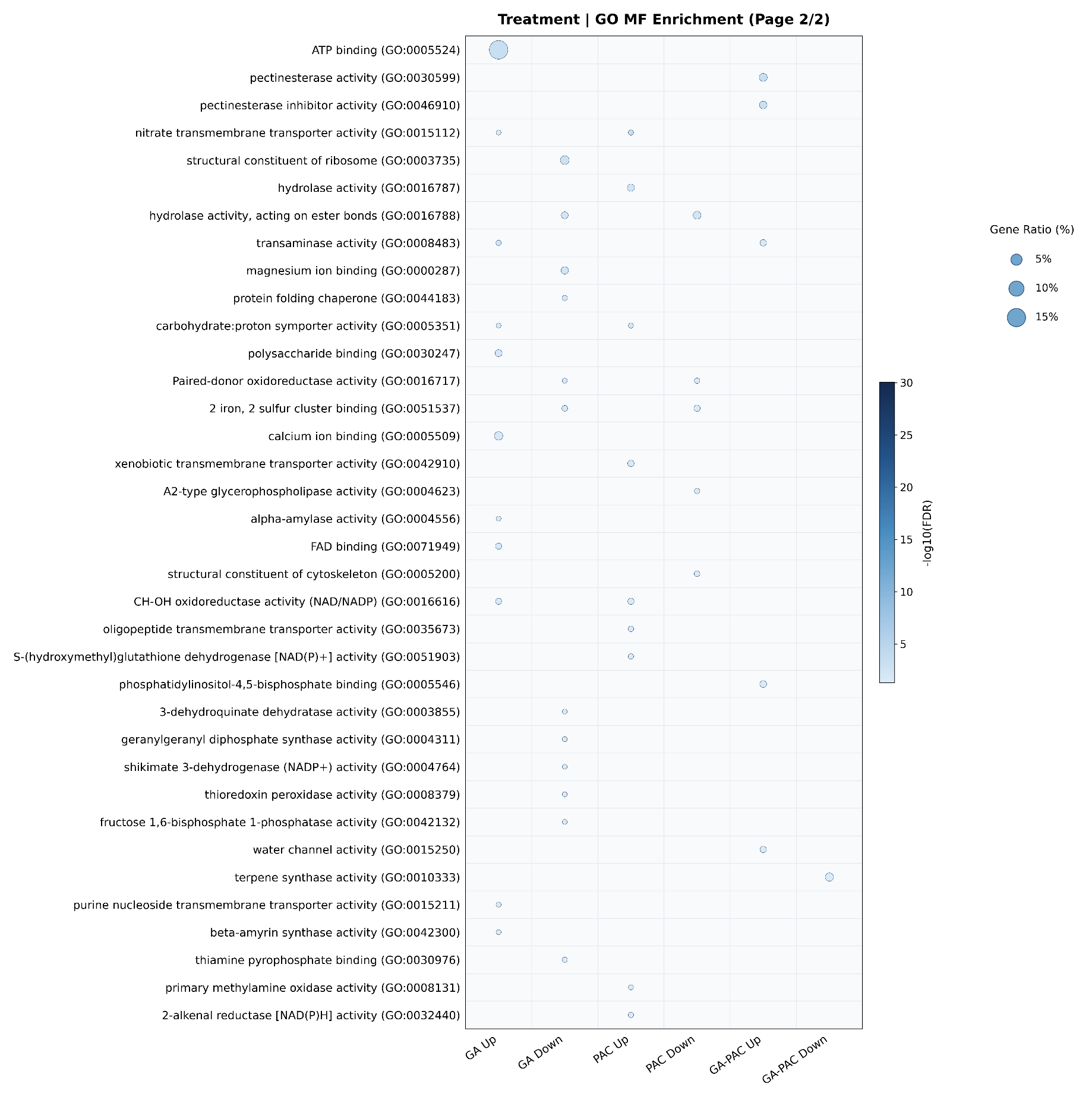

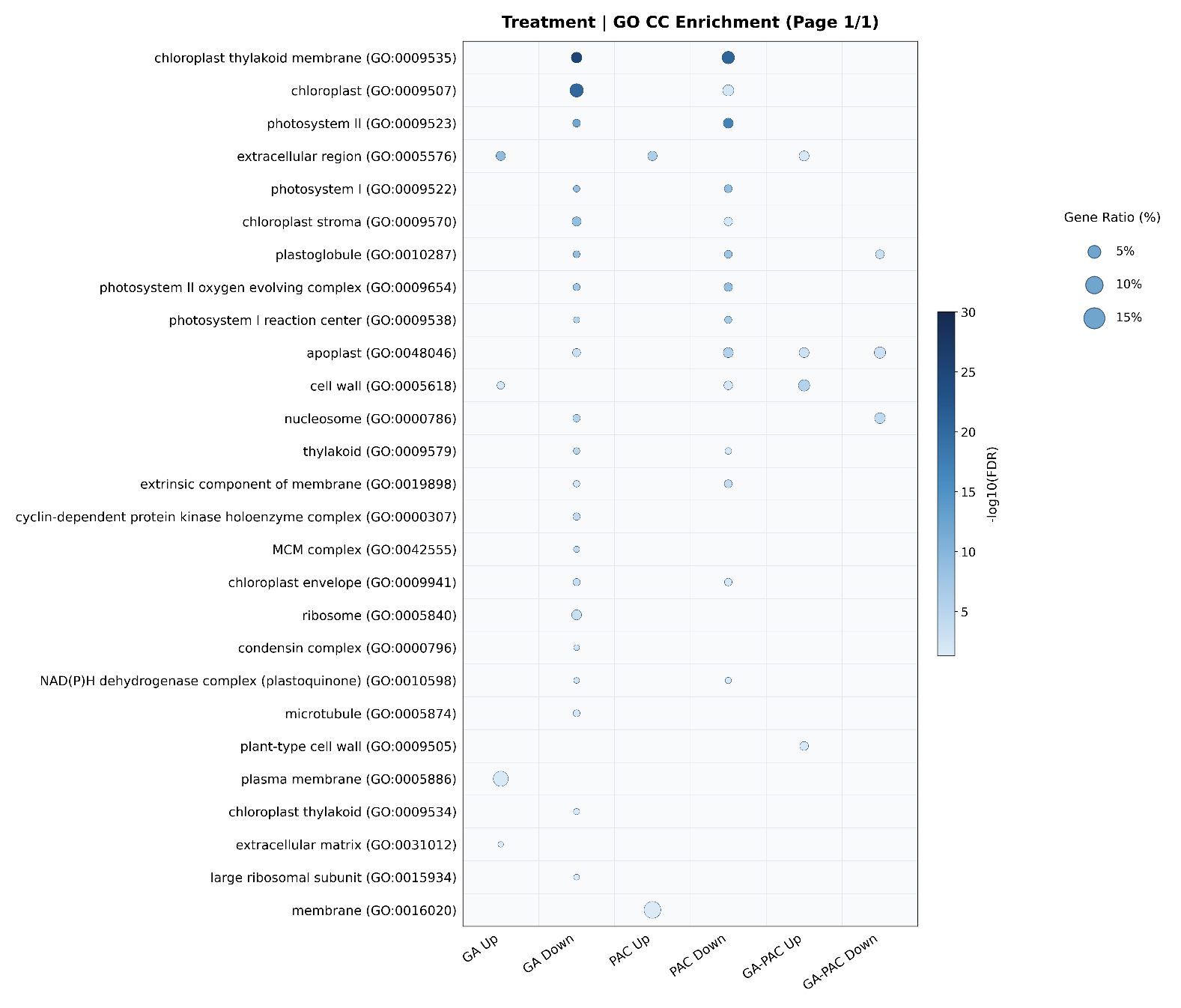

**Supplementary Figure S5.** Comprehensive GO enrichment bubble heatmaps across GA₃ and PAC treatments. Bubble heatmaps display all significantly enriched GO terms (FDR < 0.05) identified in the six DEG sets, categorized into biological process (BP), molecular function (MF), and cellular component (CC). Bubble size represents the gene ratio (%), and bubble color represents enrichment significance expressed as -log₁₀(FDR). GO terms are displayed across treatment comparisons to facilitate visualization of shared and treatment-associated enrichment patterns.

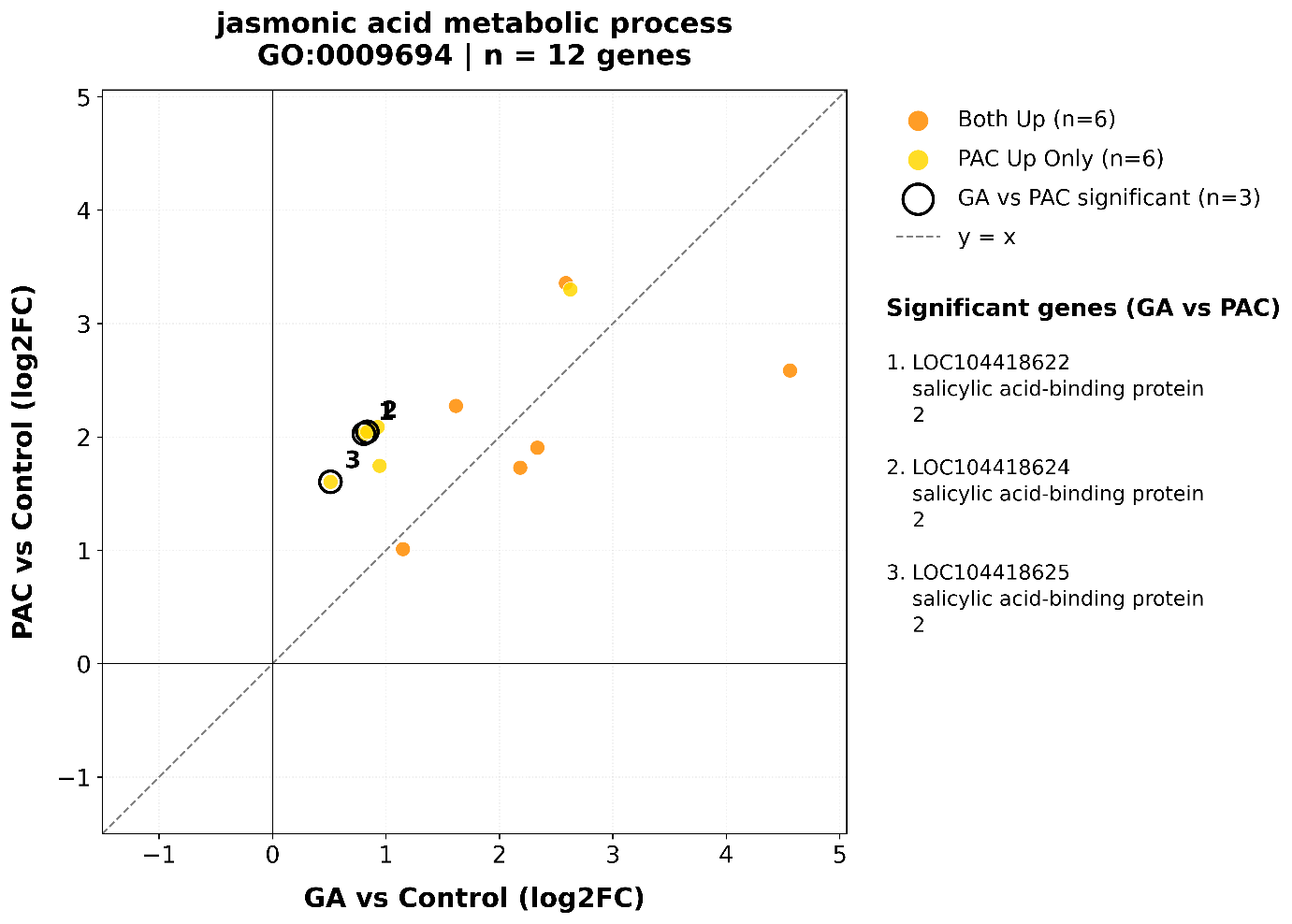

**B**

**A**

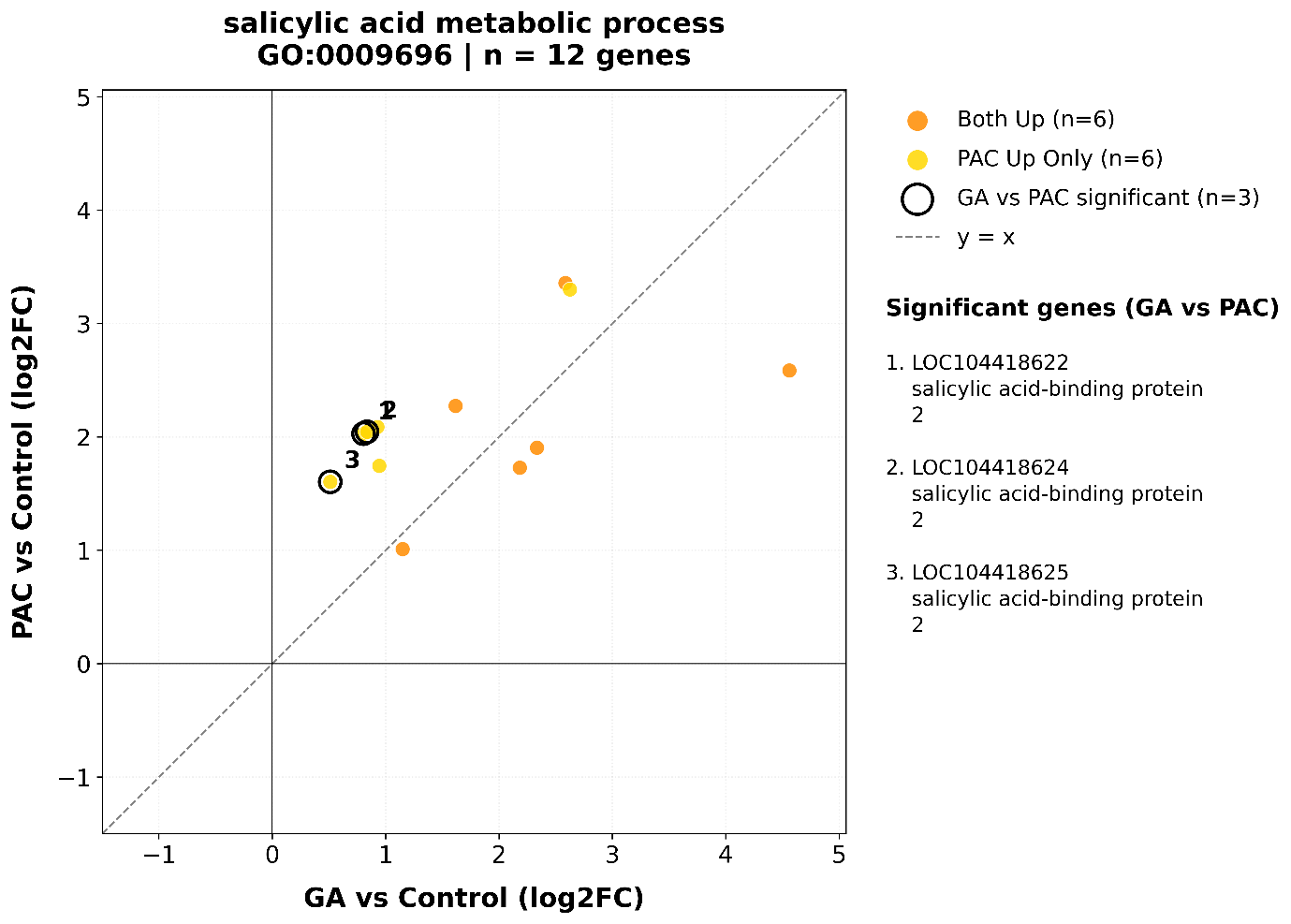

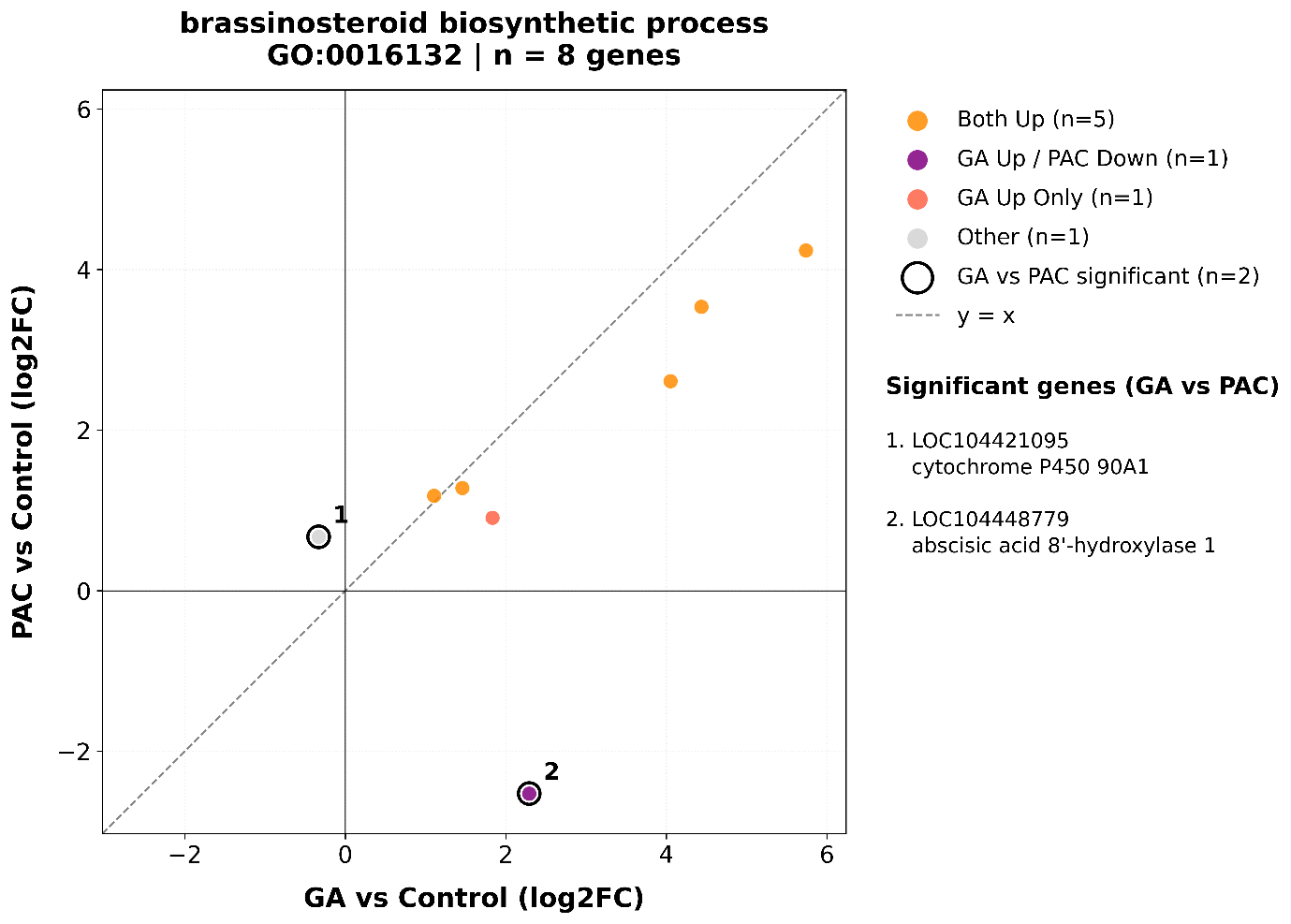

**D**

**C**

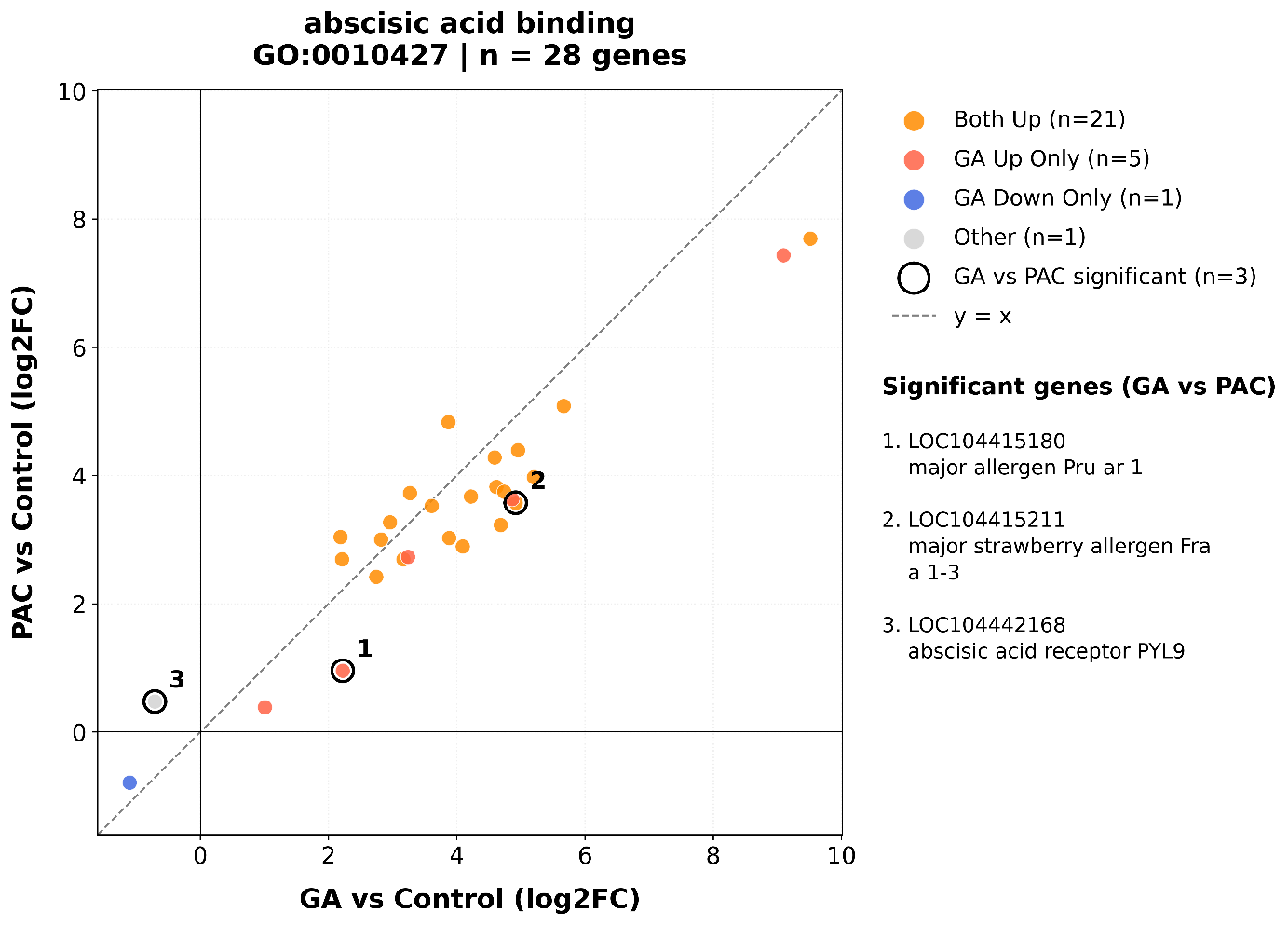

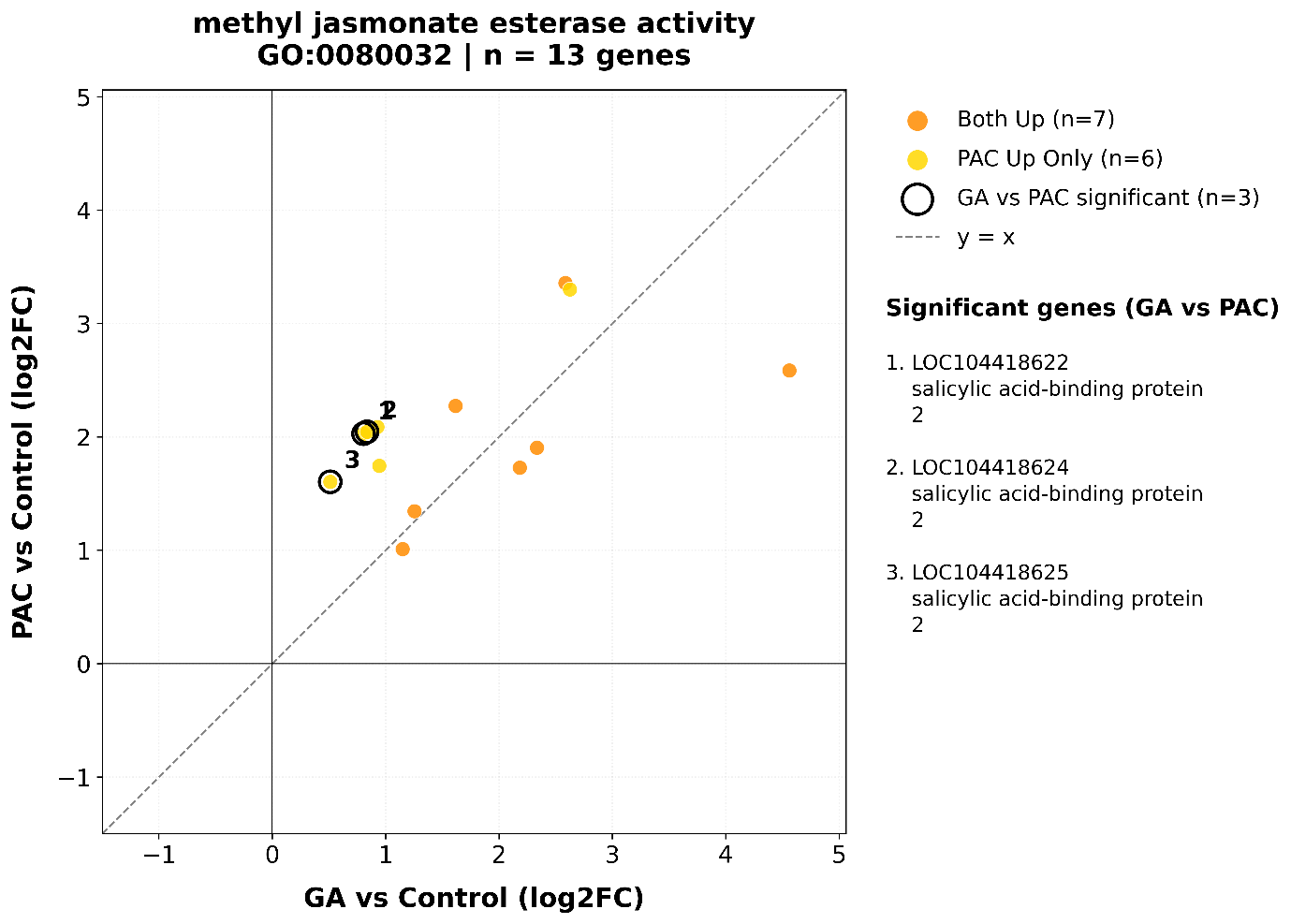

**F**

**E**

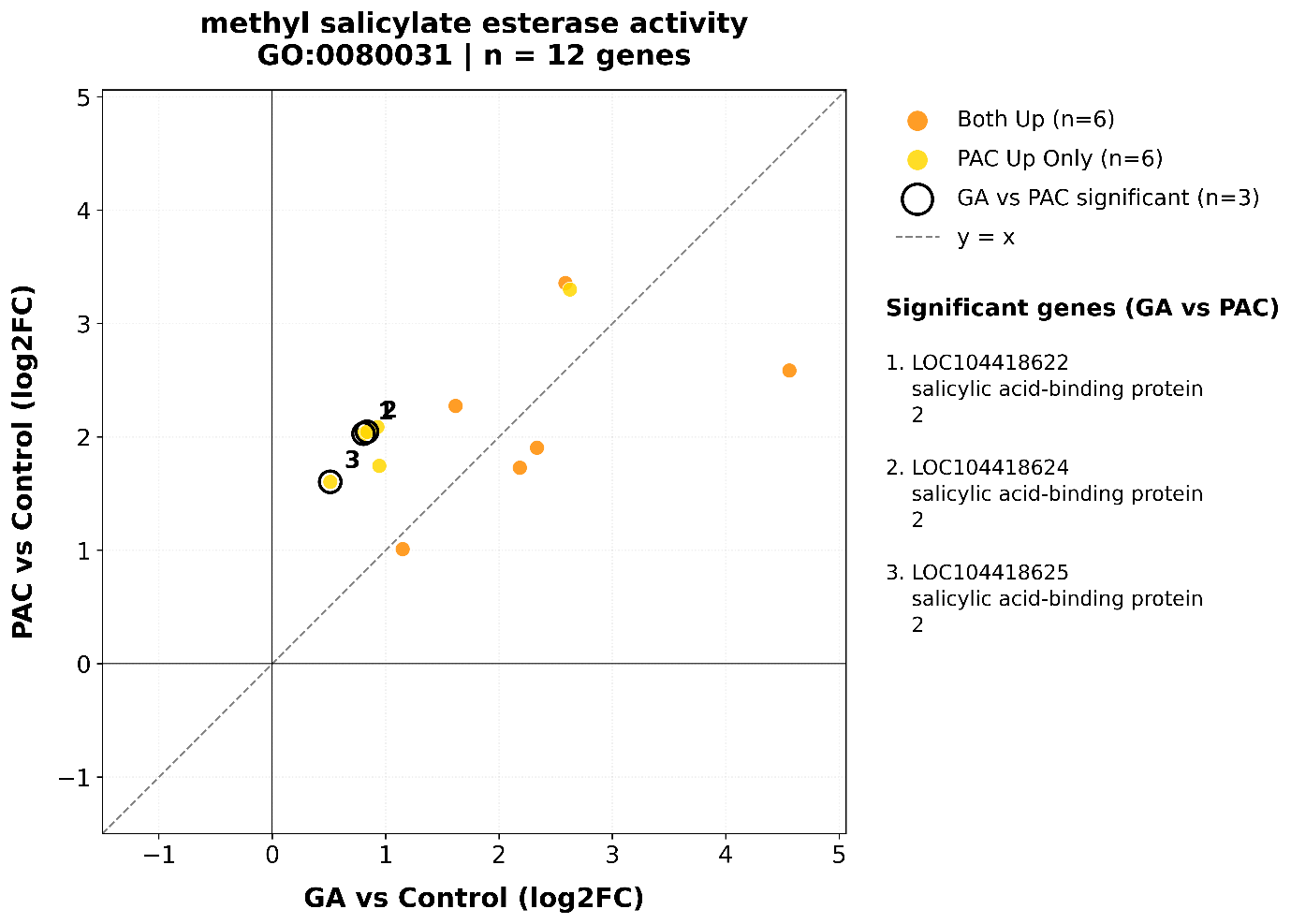

**Supplementary Figure S6. Gene-level expression patterns of additional hormone-related GO terms under GA₃ and PAC treatments.** Scatter plots show genes associated with (A) jasmonic acid metabolic process (GO:0009694), (B) salicylic acid metabolic process (GO:0009696), (C) brassinosteroid biosynthetic process (GO:0016132), (D) abscisic acid binding (GO:0010427), (E) methyl jasmonate esterase activity (GO:0080032), and (F) methyl salicylate esterase activity (GO:0080031). Axes represent log₂ fold changes relative to untreated controls. Point colors indicate differential expression patterns, while black outlines identify genes with significant expression differences between GA₃ and PAC treatments (FDR ≤ 0.05). The dashed diagonal indicates equal responses under both treatments.

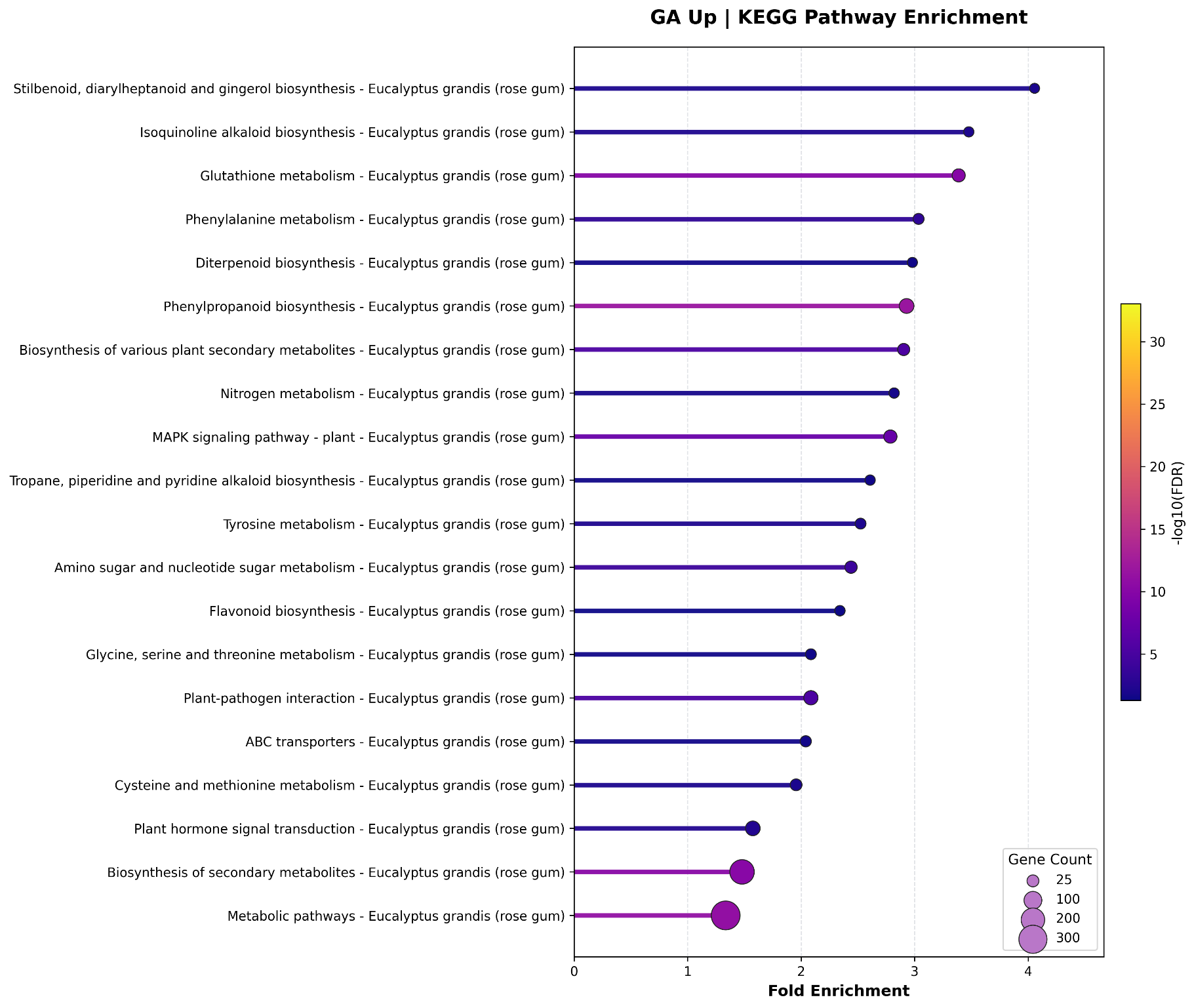

**A**

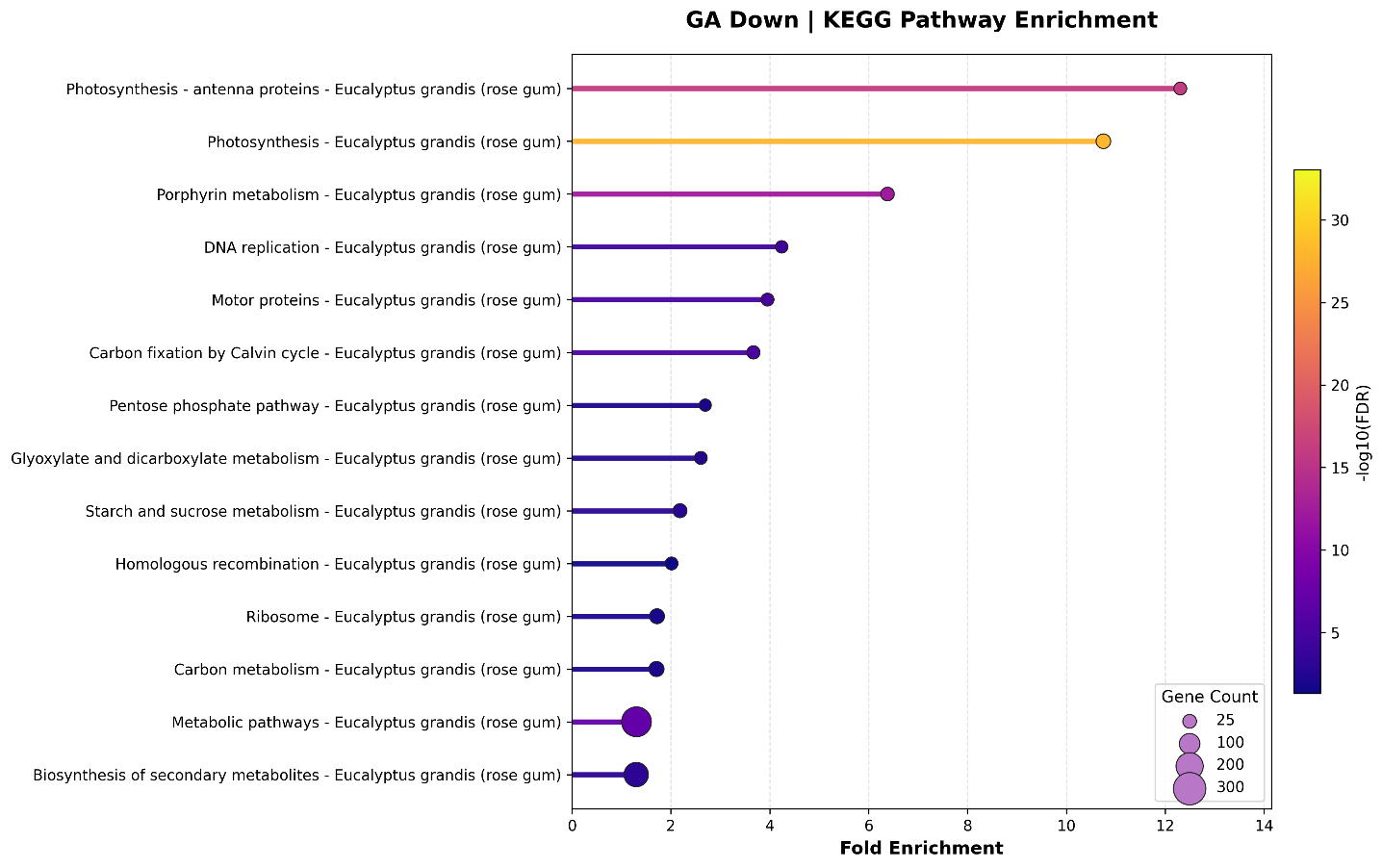

**B**

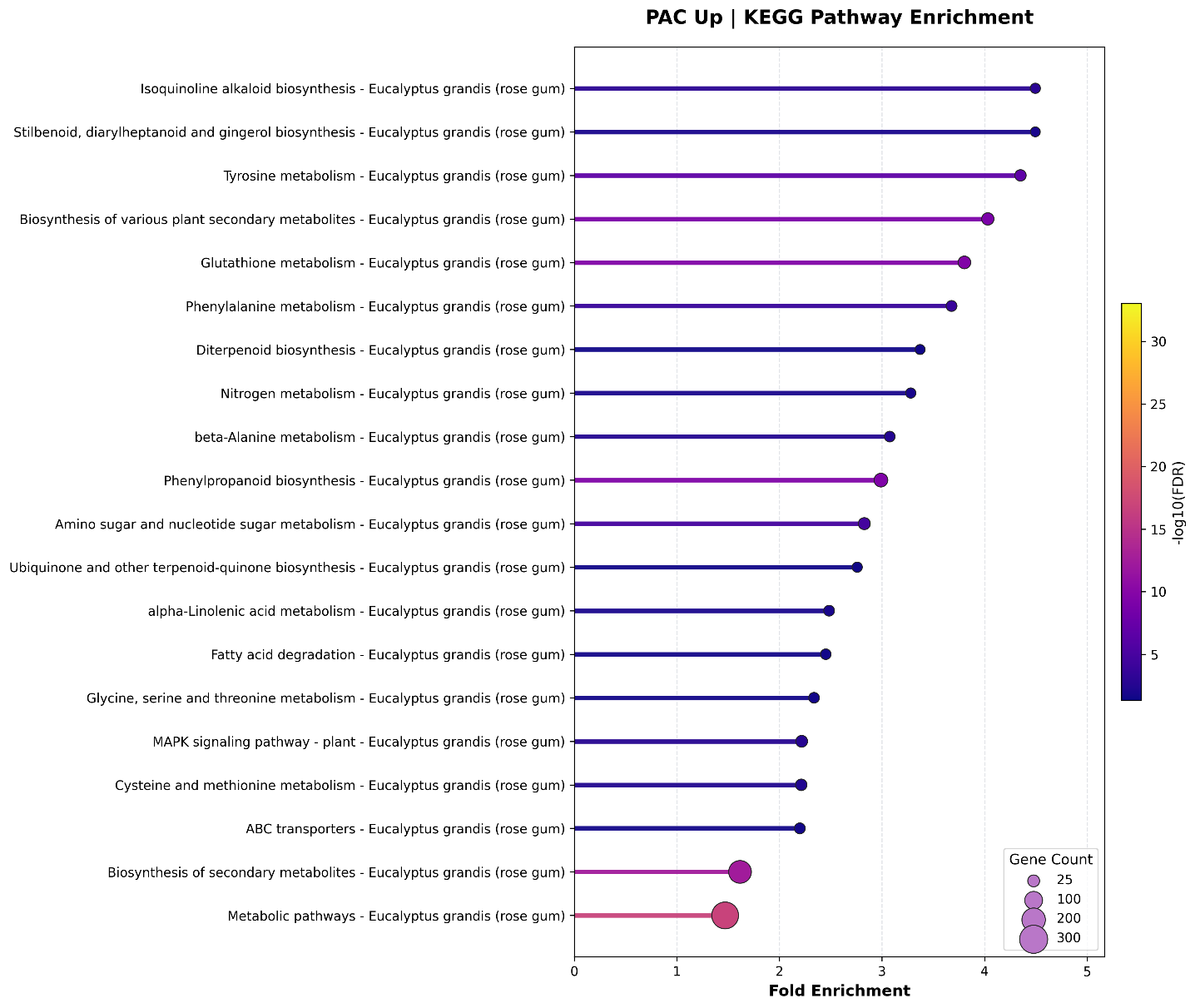

**C**

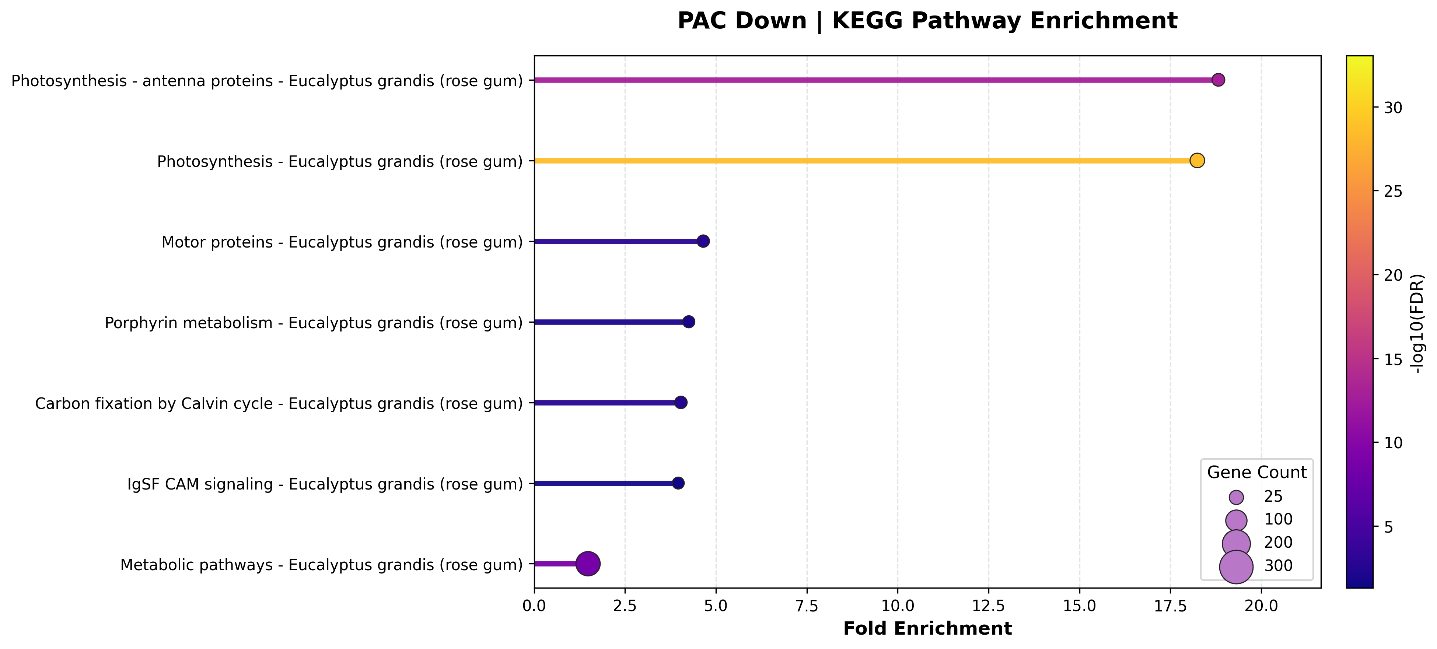

**D**

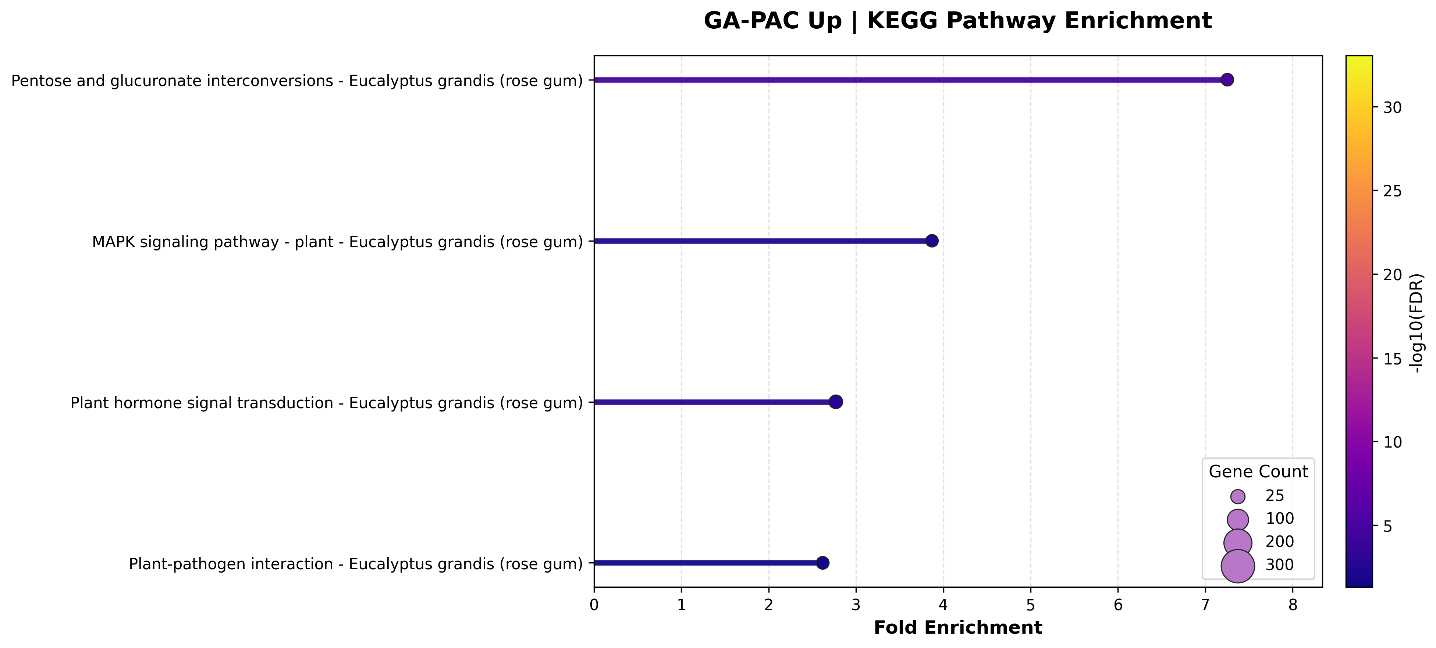

**E**

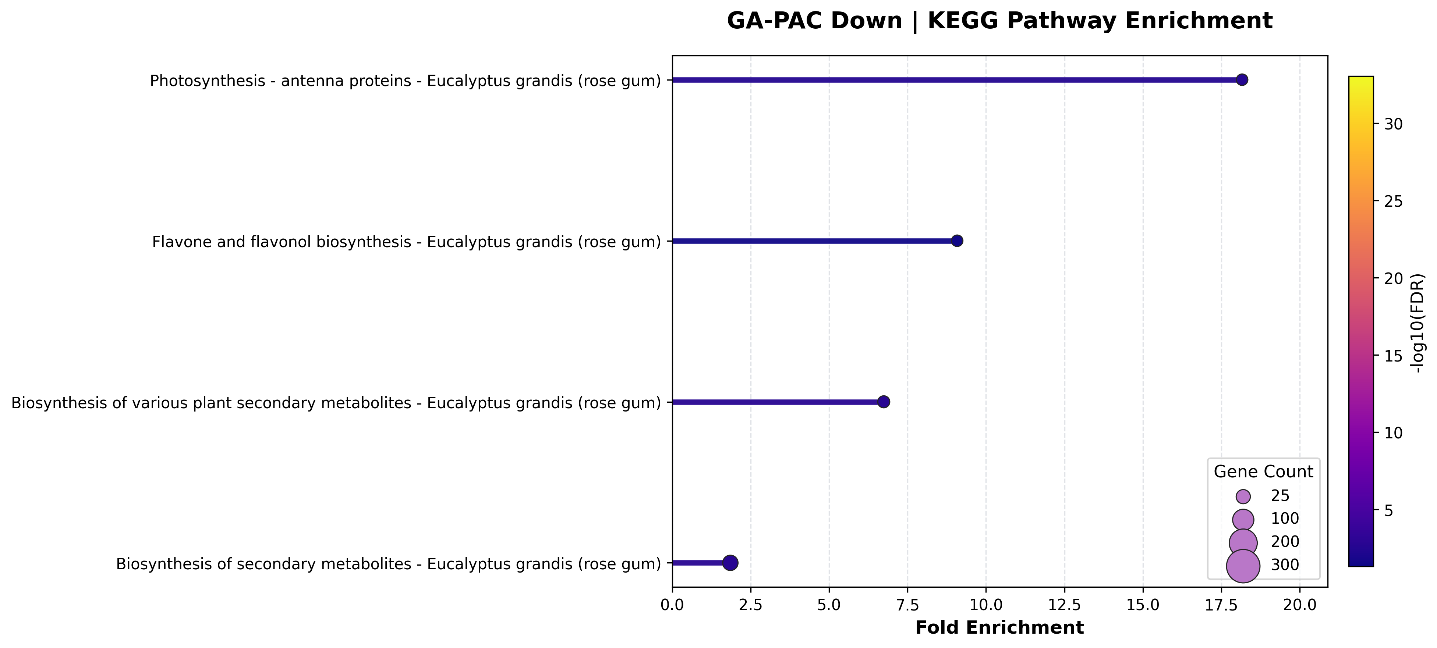

**F**

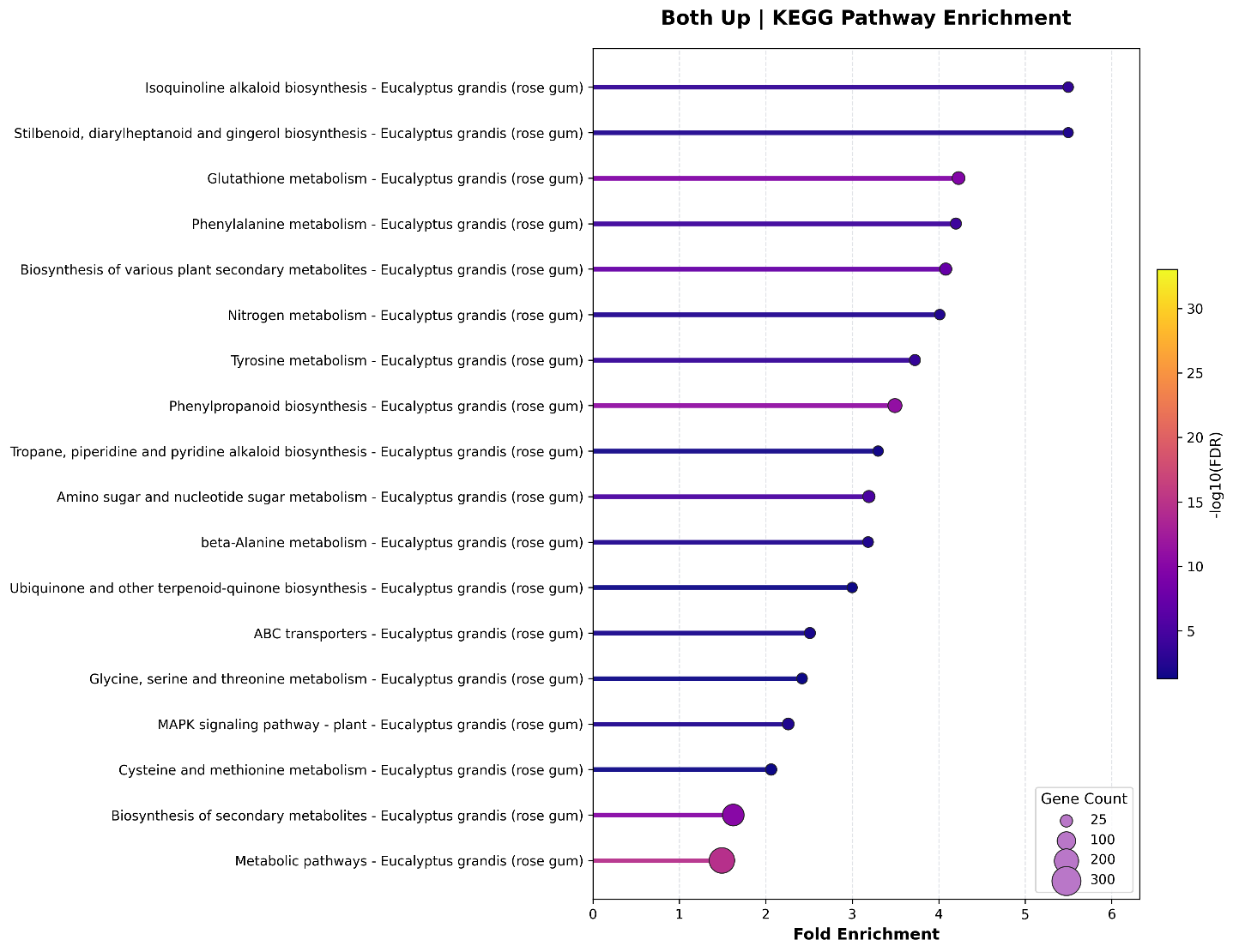

**G**

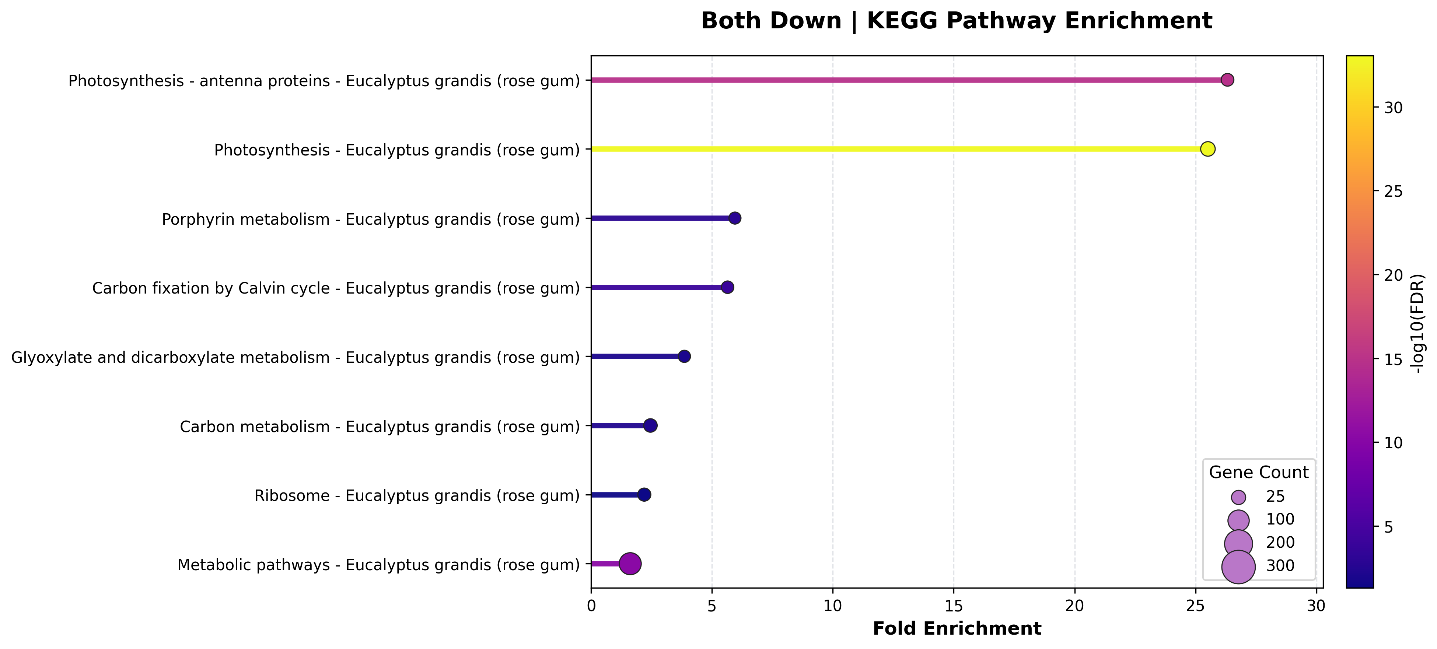

**H**

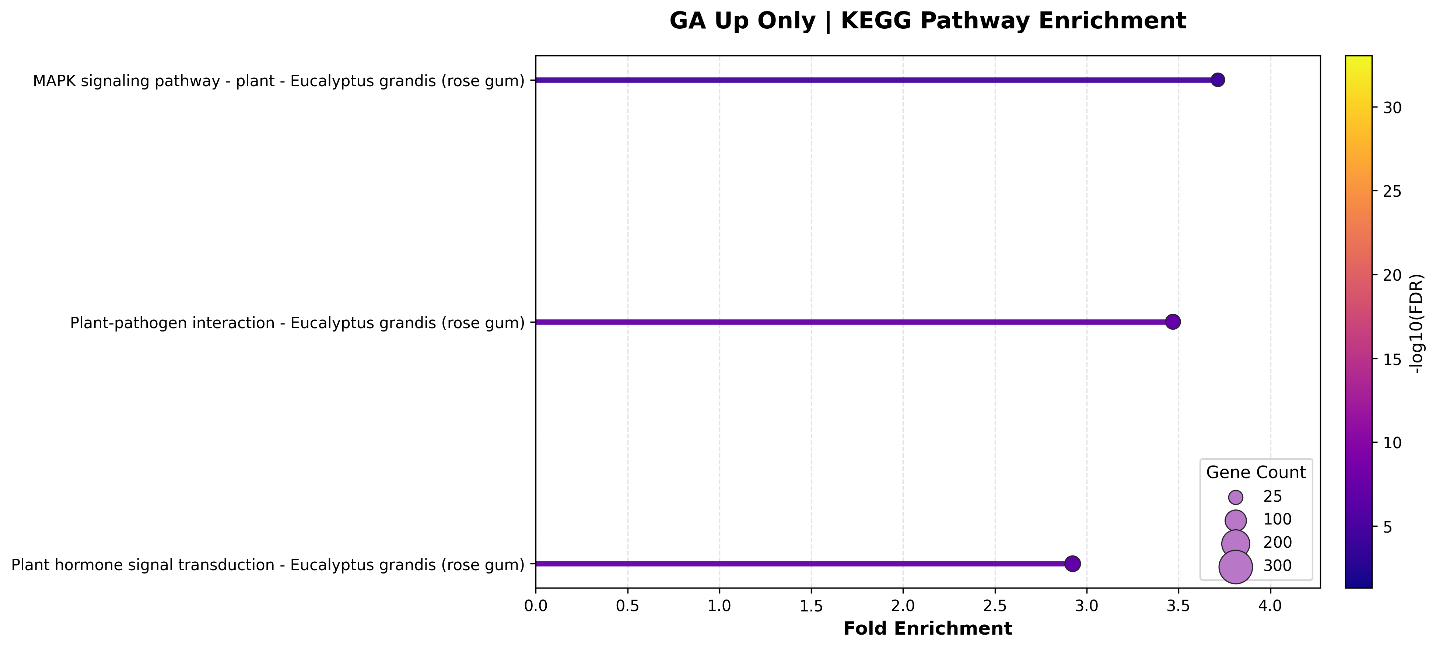

**I**

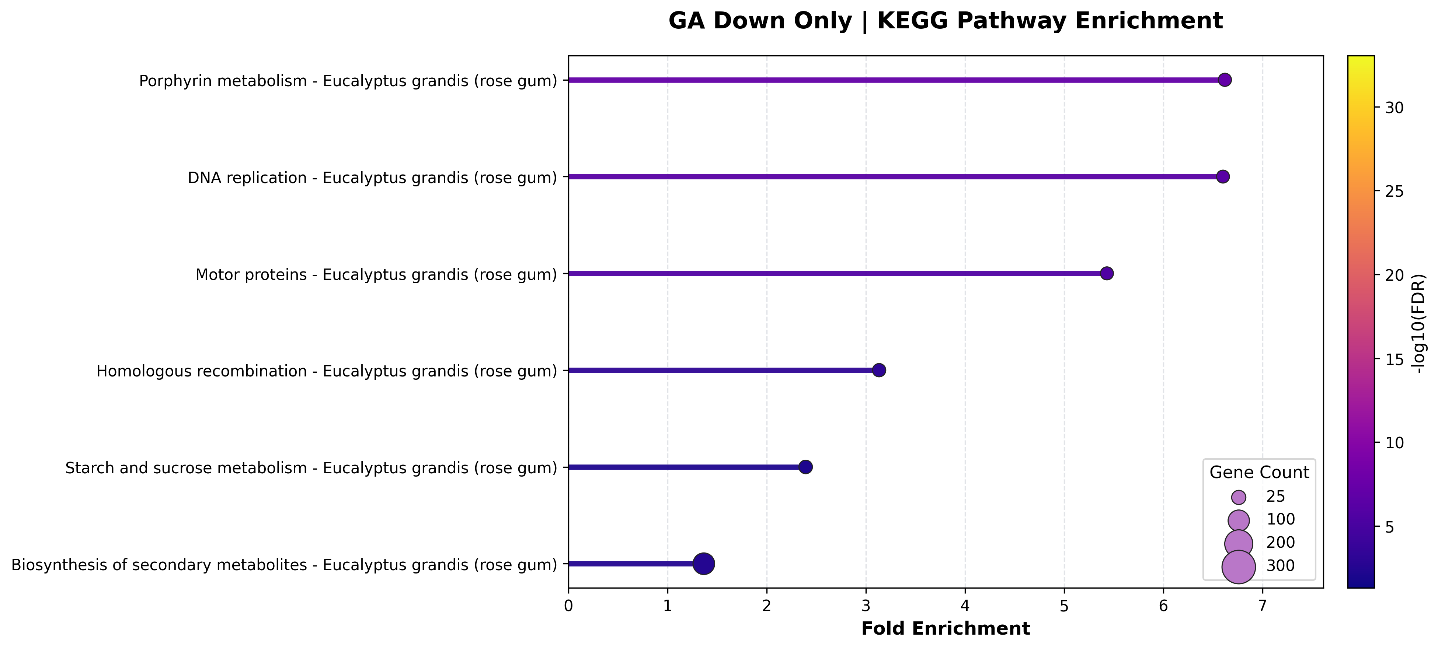

**J**

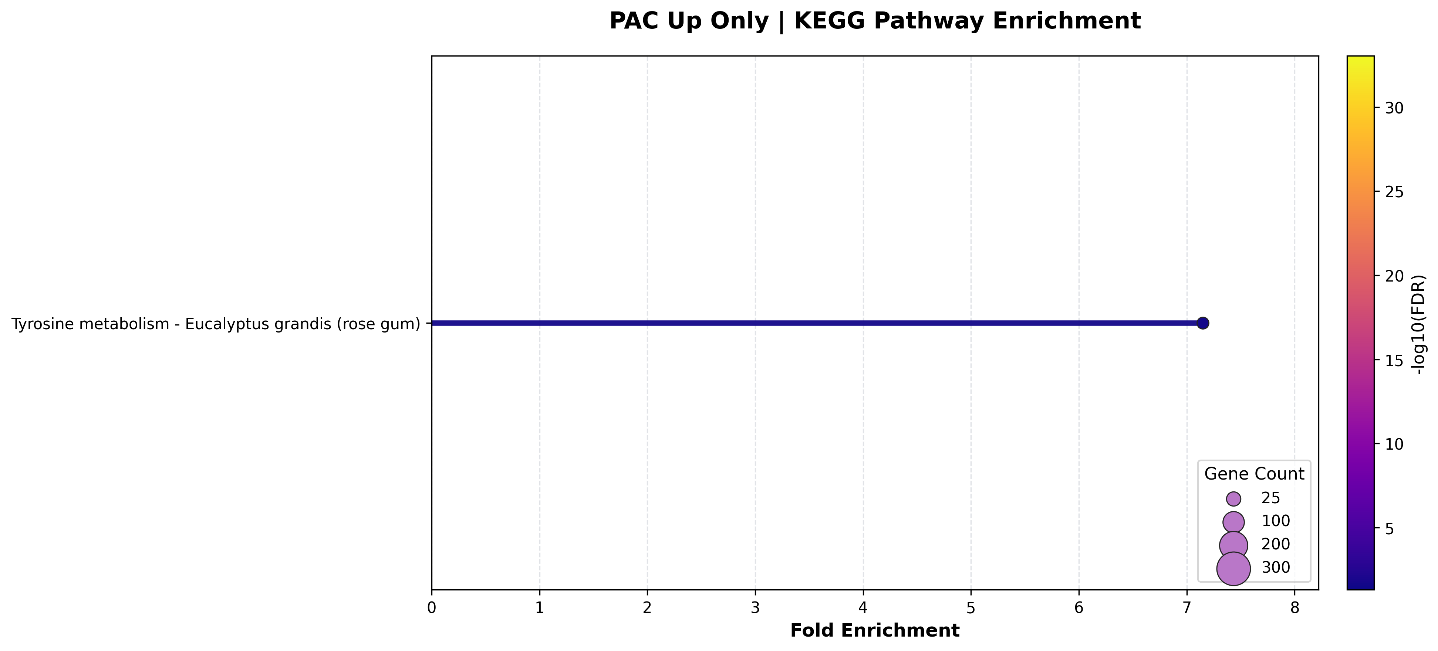

**K**

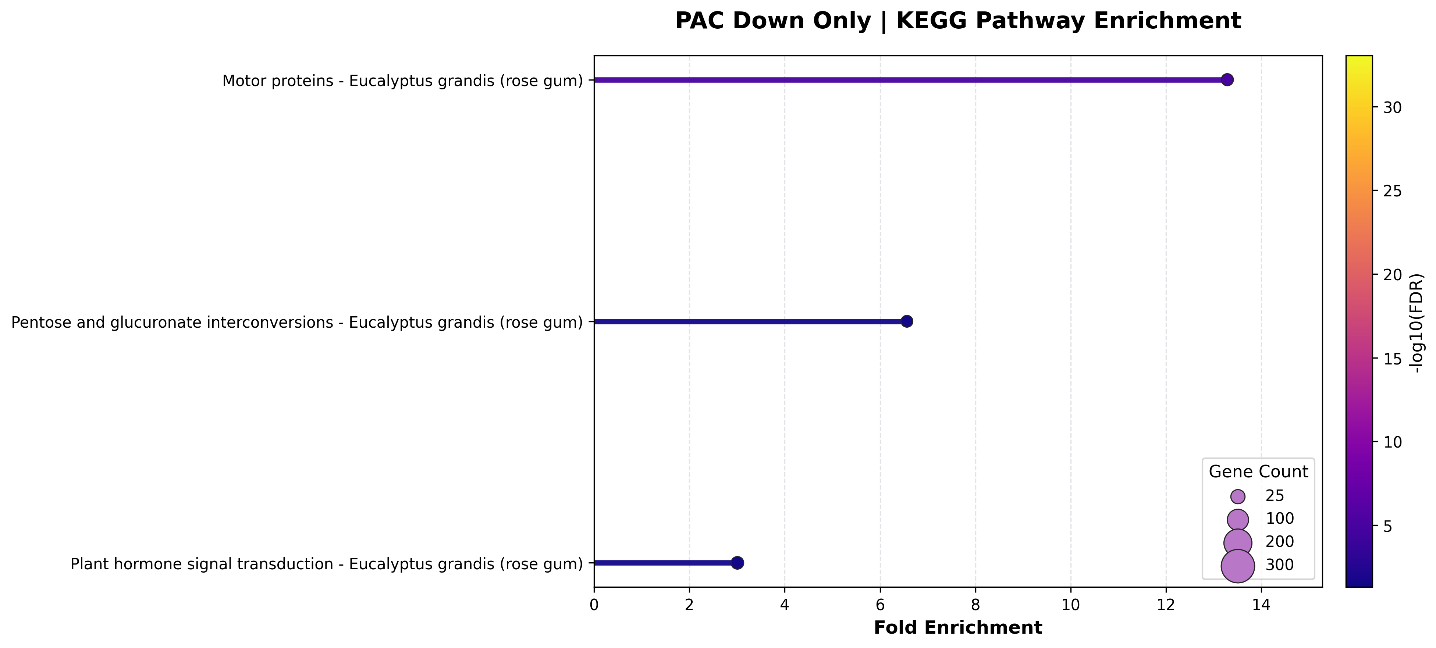

**L**

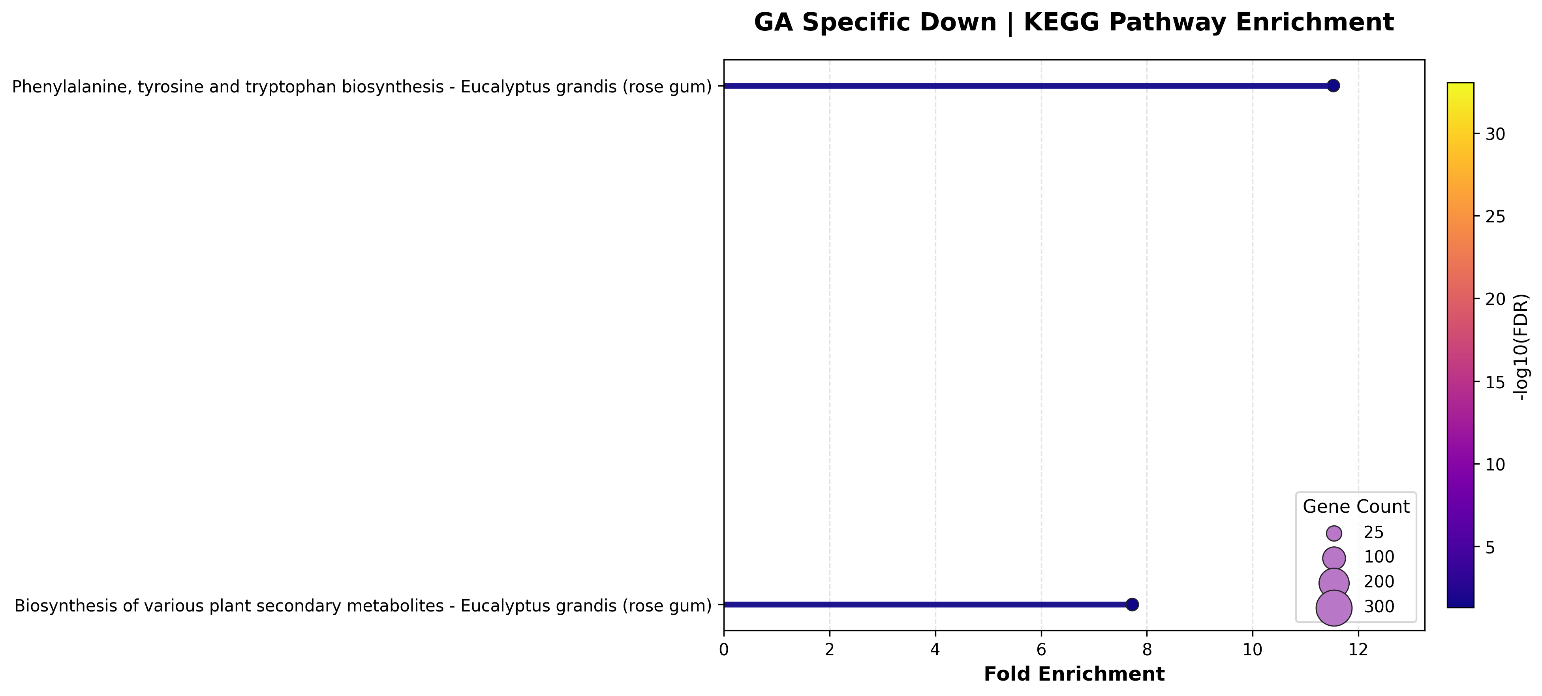

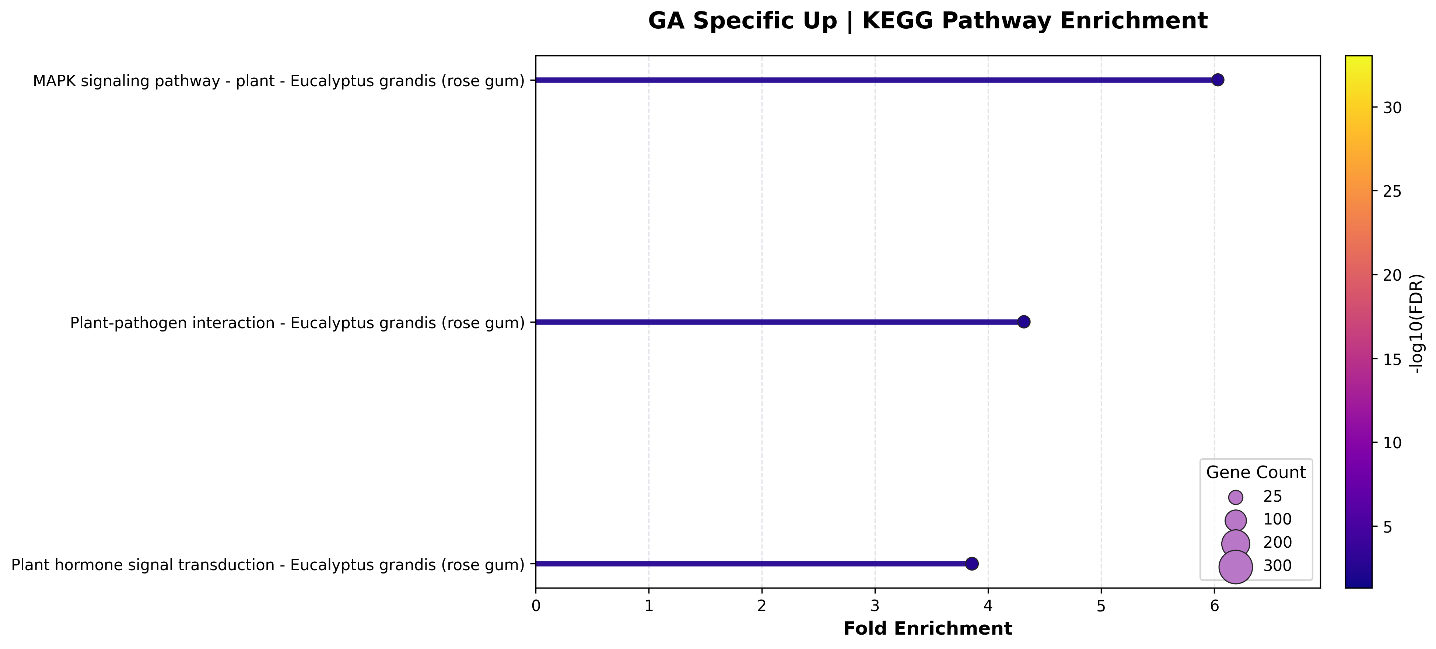

**N**

**M**

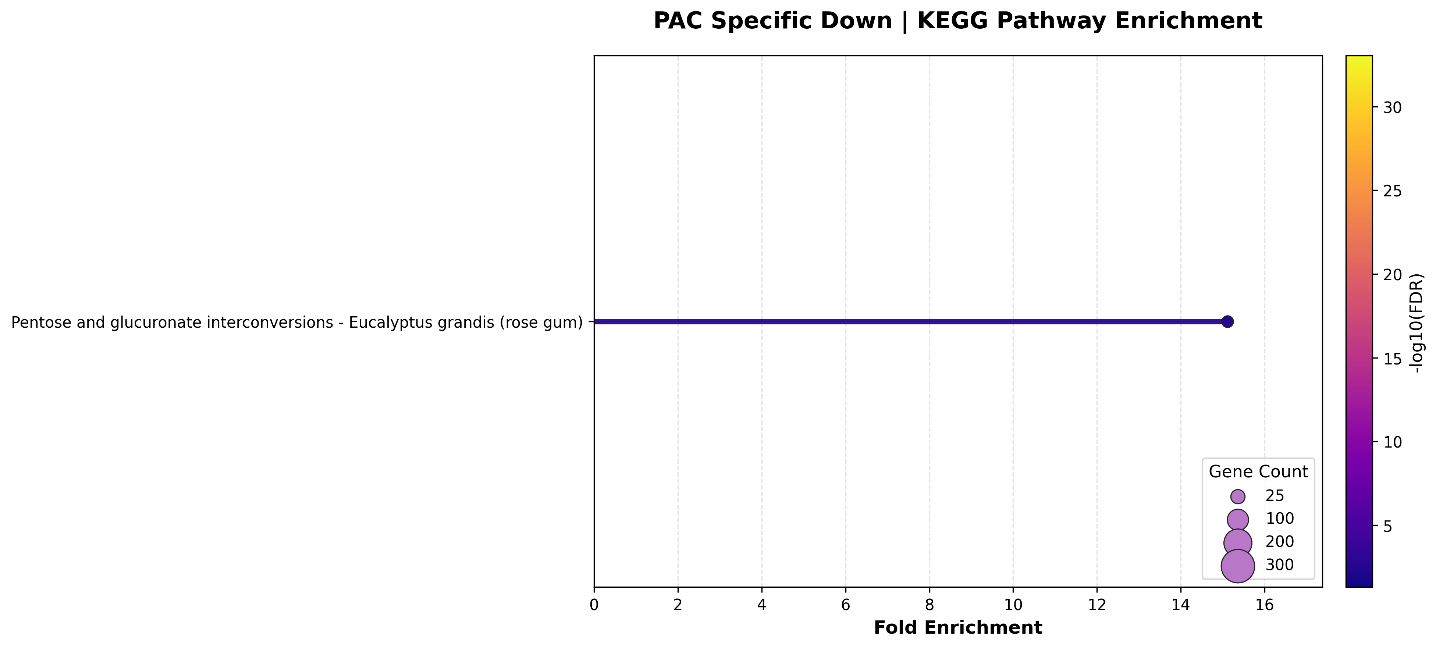

**O**

**Supplementary Figure S7. KEGG pathway enrichment profiles across GA₃ and PAC treatments.** Lollipop plots showing significantly enriched KEGG pathways (FDR < 0.05) in differentially expressed gene (DEG) sets and treatment-response groups. Panels represent **(A)** GA Up, **(B)** GA Down, **(C)** PAC Up, **(D)** PAC Down, **(E)** GA–PAC Up, **(F)** GA–PAC Down, **(G)** Both Up, **(H)** Both Down, **(I)** GA Up Only, **(J)** GA Down Only, **(K)** PAC Up Only, **(L)** PAC Down Only, **(M)** GA Specific Up, **(N)** GA Specific Down, and **(O)** PAC Specific Down. The horizontal axis represents fold enrichment, dot color indicates enrichment significance expressed as −log₁₀(FDR), and dot size represents the number of genes associated with each pathway. Pathways are ordered by fold enrichment within each panel. GA-PAC refers to the direct comparison between GA₃- and PAC-treated seedlings.
