## Supplementary Tables for "Transcriptomic Insights into the Response of *Eucalyptus occidentalis* to Exogenous Gibberellin Application"

**Supplementary Table S1. Sequencing quality and read filtering statistics for nine RNA-seq samples of Eucalyptus occidentalis.**

Three biological replicates were analyzed for each treatment group (control, GA₃, and PAC). R1 and R2 represent forward and reverse reads, respectively. Q20 and Q30 indicate the percentages of bases with Phred quality scores ≥20 and ≥30, respectively. GC content represents the percentage of guanine and cytosine bases. Clean reads retained (%) represents the proportion of reads remaining after quality filtering.

| **Quality Metrics** | **Control** | | | **GA** | | | **Pac** | | |
| --- | --- | --- | --- | --- | --- | --- | --- | --- | --- |
| **Biological replicate** | **1** | **2** | **3** | **1** | **2** | **3** | **1** | **2** | **3** |
| Raw reads | 61,226,664 | 61,226,960 | 61,226,980 | 61,227,054 | 61,226,976 | 61,226,576 | 61,226,910 | 61,227,156 | 61,227,222 |
| Clean reads | 60,696,446 | 60,679,384 | 60,409,196 | 59,956,144 | 60,285,298 | 60,607,554 | 60,424,642 | 60,617,234 | 60,714,216 |
| Retained (%) | 99.13 | 99.11 | 98.66 | 97.92 | 98.46 | 98.99 | 98.69 | 99.00 | 99.16 |
| Adapter removed | 454,604 | 497,022 | 752,160 | 1,202,904 | 867,196 | 550,074 | 732,050 | 538,626 | 442,012 |
| Adapter (%) | 0.742 | 0.812 | 1.228 | 1.965 | 1.416 | 0.898 | 1.196 | 0.88 | 0.722 |
| N removed | 75,614 | 50,554 | 65,624 | 68,006 | 74,482 | 68,948 | 70,218 | 71,296 | 70,994 |
| N (%) | 0.123 | 0.083 | 0.107 | 0.111 | 0.122 | 0.113 | 0.115 | 0.116 | 0.116 |
| Low-quality removed | 0 | 0 | 0 | 0 | 0 | 0 | 0 | 0 | 0 |
| GC R1 (%) | 49.99 | 50.13 | 49.62 | 49.65 | 49.45 | 49.73 | 50.2 | 49.92 | 49.55 |
| GC R2 (%) | 49.9 | 50.11 | 49.56 | 49.62 | 49.37 | 49.69 | 50.18 | 49.86 | 49.46 |
| Q20 R1 (%) | 96.46 | 98.63 | 98.71 | 98.59 | 98.56 | 98.72 | 98.65 | 98.68 | 98.58 |
| Q20 R2 (%) | 94.42 | 94.82 | 94.86 | 94.51 | 94.72 | 95.1 | 94.84 | 94.92 | 94.93 |
| Q30 R1 (%) | 89.74 | 96.1 | 96.29 | 96.06 | 95.98 | 96.32 | 96.18 | 96.24 | 95.97 |
| Q30 R2 (%) | 86.2 | 87.58 | 87.67 | 87.26 | 87.38 | 88.19 | 87.7 | 87.87 | 87.73 |

| **Supplementary Table S2.** RNA-seq read mapping statistics across control, GA₃-treated, and PAC-treated *Eucalyptus occidentalis* samples. | | | |
| --- | --- | --- | --- |
|  | **Control** | **GA₃-treated** | **PAC-treated** |
| Total Mapped Reads (%) | 58.88 ± 0.12 | 58.38 ± 0.14 | 58.00 ± 0.13 |
| Perfect Match (%) | 13.49 ± 0.10 | 12.70 ± 0.15 | 12.81 ± 0.12 |
| Mismatch (%) | 45.39 ± 0.20 | 45.68 ± 0.18 | 45.20 ± 0.19 |
| Unique Mapping (%) | 49.58 ± 0.22 | 49.86 ± 0.24 | 49.94 ± 0.20 |
| Multi-position Mapping (%) | 9.30 ± 0.09 | 8.52 ± 0.10 | 8.06 ± 0.08 |
| Unmapped Reads (%) | 41.12 ± 0.15 | 41.62 ± 0.17 | 42.00 ± 0.16 |

*Values are presented as mean ± standard deviation (SD) for three biological replicates per treatment (n = 3), provided the reported variation represents SD. Mapping percentages were calculated relative to the total number of clean reads.

**Supplementary table S3.** Distribution of significantly enriched Gene Ontology (GO) terms across six differential gene expression groups in Eucalyptus occidentalis.

| **Experiment** | **Tested_GO** | **Significant_GO** | **BP** | **MF** | **CC** |
| --- | --- | --- | --- | --- | --- |
| GA Up | 1503 | 56 | 20 | 32 | 4 |
| GA Down | 1503 | 81 | 36 | 24 | 21 |
| PAC Up | 1503 | 48 | 18 | 28 | 2 |
| PAC Down | 1503 | 34 | 10 | 10 | 14 |
| GA-PAC Up | 1503 | 25 | 9 | 12 | 4 |
| GA-PAC Down | 1503 | 18 | 7 | 8 | 3 |

**Supplementary table S4.** Shared and treatment-associated patterns of significantly enriched Gene Ontology (GO) terms in response to GA₃ and PAC treatments.

| **Experiment** | **Tested_GO** | **Significant_GO** | **BP** | **MF** | **CC** |
| --- | --- | --- | --- | --- | --- |
| Both Up | 1503 | 33 | 11 | 21 | 1 |
| Both Down | 1503 | 26 | 7 | 6 | 13 |
| GA Up Only | 1503 | 21 | 9 | 10 | 2 |
| GA Down Only | 1503 | 55 | 29 | 18 | 8 |
| PAC Up Only | 1503 | 14 | 6 | 7 | 1 |
| PAC Down Only | 1503 | 6 | 3 | 3 | 0 |
| GA Up / PAC Down | 1503 | 2 | 0 | 1 | 1 |
| GA Down / PAC Up | 1503 | 1 | 1 | 0 | 0 |

**Supplementary Table S7.** Differential expression patterns of hormone-related gene groups in the KEGG plant hormone signal transduction pathway (egr04075). Differentially expressed genes were identified using |log₂FC| ≥ 1 and FDR < 0.05.

| **Hormone branch** | **Total genes** | **GA₃ Up / Down** | **PAC Up / Down** | **GA₃ vs PAC Up / Down** |
| --- | --- | --- | --- | --- |
| Abscisic acid | 3 | 0 / 0 | 1 / 0 | 1 / 1 |
| Auxin | 29 | 11 / 7 | 5 / 12 | 7 / 1 |
| Brassinosteroid | 20 | 16 / 2 | 3 / 1 | 10 / 0 |
| Cytokinin | 2 | 1 / 1 | 0 / 0 | 0 / 0 |
| Ethylene | 4 | 4 / 0 | 2 / 0 | 0 / 0 |
| Gibberellin | 2 | 0 / 0 | 1 / 1 | 0 / 1 |
| Gibberellin-associated | 2 | 1 / 1 | 0 / 0 | 0 / 0 |
| Jasmonic acid | 8 | 6 / 2 | 2 / 0 | 2 / 1 |
| Other / shared | 12 | 9 / 2 | 3 / 2 | 0 / 0 |
| Salicylic acid | 9 | 8 / 0 | 7 / 0 | 0 / 0 |

**Supplementary Table S6.** Differential expression patterns of *auxin-related genes* in the KEGG plant hormone signal transduction pathway (egr04075) following GA₃ and PAC treatments. Differentially expressed genes were identified using |log₂FC| ≥ 1 and FDR < 0.05.

| **KO** | **Protein** | **Total genes** | **GA₃ Up / Down** | **PAC Up / Down** | **GA₃ vs PAC Up / Down** |
| --- | --- | --- | --- | --- | --- |
| K14488 | SAUR | 13 | 6 / 3 | 4 / 5 | 1 / 0 |
| K14484 | IAA | 5 | 1 / 0 | 0 / 4 | 3 / 0 |
| K14487 | GH3 | 4 | 2 / 2 | 0 / 0 | 0 / 1 |
| K00924 | TMK | 3 | 1 / 0 | 1 / 2 | 2 / 0 |
| K13946 | AUX1/LAX | 2 | 1 / 1 | 0 / 0 | 1 / 0 |
| K14486 | ARF | 1 | 0 / 1 | 0 / 0 | 0 / 0 |
| K16903 | TAA1 | 1 | 0 / 0 | 0 / 1 | 0 / 0 |

**Supplementary Table S7.** Differential expression patterns of *brassinosteroid-related genes* in the KEGG plant hormone signal transduction pathway (egr04075) following GA₃ and PAC treatments. Differentially expressed genes were identified using |log₂FC| ≥ 1 and FDR < 0.05.

| **KO** | **Protein** | **Total genes** | **GA₃ Up / Down** | **PAC Up / Down** | **GA₃ vs PAC Up / Down** |
| --- | --- | --- | --- | --- | --- |
| K13416 | BAK1 | 10 | 9 / 0 | 2 / 0 | 4 / 0 |
| K14504 | TCH4 | 6 | 6 / 0 | 0 / 0 | 6 / 0 |
| K14499 | BKI1 | 2 | 1 / 1 | 1 / 0 | 0 / 0 |
| K14500 | BSK | 1 | 0 / 0 | 0 / 1 | 0 / 0 |
| K14505 | CYCD3 | 1 | 0 / 1 | 0 / 0 | 0 / 0 |

**Supplementary Table S8.** Differential expression patterns of genes associated with phenylpropanoid biosynthesis (egr00940) following GA₃ and PAC treatments. Differentially expressed genes were identified using |log₂FC| ≥ 1 and FDR < 0.05.

| **KO** | **Protein** | **Total genes** | **GA₃ Up / Down** | **PAC Up / Down** | **GA₃ vs PAC Up / Down** |
| --- | --- | --- | --- | --- | --- |
| K00430 | Peroxidase | 34 | 25 / 2 | 18 / 5 | 8 / 2 |
| K13066 | COMT | 8 | 3 / 4 | 3 / 0 | 0 / 4 |
| K10775 | PAL | 7 | 7 / 0 | 6 / 0 | 0 / 0 |
| K00083 | CAD | 6 | 6 / 0 | 5 / 0 | 0 / 0 |
| K00588 | CCoAOMT | 4 | 3 / 1 | 3 / 0 | 0 / 0 |
| K01904 | 4CL | 2 | 1 / 1 | 1 / 0 | 0 / 0 |
| K09755 | F5H | 2 | 2 / 0 | 2 / 0 | 0 / 0 |
| K12356 | UGT72E | 2 | 1 / 0 | 1 / 0 | 0 / 0 |
| K13065 | HCT | 2 | 2 / 0 | 1 / 0 | 0 / 0 |
| K18368 | CSE | 2 | 2 / 0 | 2 / 0 | 1 / 0 |
| K22395 | CAD-like | 2 | 1 / 0 | 0 / 0 | 1 / 0 |
| K00487 | CYP73A | 1 | 1 / 0 | 1 / 0 | 0 / 0 |
| K09753 | CCR | 1 | 1 / 0 | 1 / 0 | 0 / 0 |
| K09754 | CYP98A (C3′H) | 1 | 1 / 0 | 1 / 0 | 0 / 0 |
| K11188 | PRDX6 | 1 | 1 / 0 | 0 / 0 | 0 / 0 |

**Supplementary Table S9.** KO-level differential expression of genes associated with diterpenoid biosynthesis (egr00904) following GA₃ and PAC treatments. Differential expression was defined as |log₂FC| ≥ 1 and FDR < 0.05.

| **KO** | **Protein** | **Total genes** | **GA₃ Up / Down** | **PAC Up / Down** | **GA₃ vs PAC Up / Down** |
| --- | --- | --- | --- | --- | --- |
| K04125 | GA2ox | 5 | 4 / 0 | 3 / 0 | 1 / 0 |
| K04123 | KAO/CYP88A | 3 | 3 / 0 | 3 / 0 | 0 / 0 |
| K05282 | GA20ox | 2 | 0 / 2 | 0 / 0 | 0 / 2 |
| K04124 | GA3ox | 1 | 0 / 0 | 1 / 0 | 0 / 1 |
| K17961 | CYP82G1 | 1 | 1 / 0 | 0 / 0 | 1 / 0 |

**Supplementary Table S10.** KO-level differential expression of genes associated with Carotenoid biosynthesis (egr00906) following GA₃ and PAC treatments. Differential expression was defined as |log₂FC| ≥ 1 and FDR < 0.05.

| **KO** | **Protein** | **Total genes** | **GA₃ Up / Down** | **PAC Up / Down** | **GA₃ vs PAC Up / Down** |
| --- | --- | --- | --- | --- | --- |
| K02291 | crtB | 2 | 0 / 2 | 0 / 1 | 0 / 0 |
| K09840 | NCED | 2 | 1 / 0 | 0 / 1 | 2 / 0 |
| K09843 | CYP707A | 2 | 1 / 1 | 1 / 0 | 0 / 1 |
| K06444 | lcyE, crtL2 | 1 | 0 / 1 | 0 / 0 | 0 / 0 |
| K09838 | ZEP, ABA1 | 1 | 1 / 0 | 1 / 0 | 0 / 0 |
| K09839 | VDE, NPQ1 | 1 | 0 / 1 | 0 / 1 | 0 / 0 |
| K14595 | AOG | 1 | 1 / 0 | 0 / 0 | 0 / 0 |
| K15746 | crtZ | 1 | 0 / 0 | 1 / 0 | 0 / 0 |
| K15747 | LUT5, CYP97A3 | 1 | 0 / 1 | 0 / 0 | 0 / 0 |
| K20771 | CYP711A1 | 1 | 0 / 0 | 1 / 0 | 0 / 0 |
| K28536 | LBO1 | 1 | 0 / 1 | 0 / 0 | 0 / 0 |

**Supplementary Table S11.** Differential expression patterns of genes associated with phenylpropanoid biosynthesis (egr00999) following GA₃ and PAC treatments. Differentially expressed genes were identified using |log₂FC| ≥ 1 and FDR < 0.05.

| **KO** | **Protein** | **Total genes** | **GA₃ Up / Down** | **PAC Up / Down** | **GA₃ vs PAC Up / Down** |
| --- | --- | --- | --- | --- | --- |
| K23260 | TOGT1 | 12 | 10 / 0 | 11 / 0 | 0 / 0 |
| K20667 | CYP716A | 6 | 5 / 0 | 5 / 1 | 1 / 0 |
| K22374 | DMAS1 | 6 | 4 / 1 | 5 / 0 | 0 / 2 |
| K01188 | β-glucosidase | 4 | 1 / 2 | 1 / 1 | 1 / 1 |
| K13832 | aroDE / DHQ-SDH | 4 | 1 / 3 | 1 / 1 | 0 / 2 |
| K05350 | bglB | 3 | 1 / 1 | 2 / 0 | 0 / 1 |
| K15813 | LUP4 | 3 | 3 / 0 | 2 / 0 | 0 / 0 |
| K05349 | bglX | 1 | 1 / 0 | 0 / 0 | 0 / 0 |
| K05953 | NAS | 1 | 0 / 0 | 1 / 0 | 0 / 0 |
| K21568 | PLR | 1 | 1 / 0 | 1 / 0 | 0 / 0 |

**Supplementary Table S12.** Differential expression patterns of genes associated with phenylpropanoid biosynthesis (egr00944) following GA₃ and PAC treatments. Differentially expressed genes were identified using |log₂FC| ≥ 1 and FDR < 0.05.

| **KO** | **Protein** | **Total genes** | **GA₃ Up / Down** | **PAC Up / Down** | **GA₃ vs PAC Up / Down** |
| --- | --- | --- | --- | --- | --- |
| K13066 | COMT | 8 | 3 / 4 | 3 / 0 | 0 / 4 |
| K13083 | CYP75A | 1 | 0 / 1 | 0 / 0 | 0 / 0 |

**Supplementary Table S13.** Differential expression patterns of genes associated with phenylpropanoid biosynthesis (egr00905) following GA₃ and PAC treatments. Differentially expressed genes were identified using |log₂FC| ≥ 1 and FDR < 0.05.

| **KO** | **Protein** | **Total genes** | **GA₃ Up / Down** | **PAC Up / Down** | **GA₃ vs PAC Up / Down** |
| --- | --- | --- | --- | --- | --- |
| K09588 | CYP90A1 / CPD | 2 | 1 / 0 | 1 / 0 | 0 / 1 |
| K09590 | CYP85A1 / BR6OX1 | 1 | 0 / 0 | 0 / 0 | 0 / 1 |
| K15639 | CYP734A1 / BAS1 | 1 | 0 / 1 | 0 / 0 | 0 / 0 |
| K20623 | CYP92A6 | 1 | 1 / 0 | 0 / 0 | 0 / 0 |

**Supplementary Table S14.** Differential expression patterns of functional groups associated with the plant MAPK signaling pathway (egr04016) following GA₃ and PAC treatments. Differentially expressed genes were identified using |log₂FC| ≥ 1 and FDR < 0.05.

| **Functional group** | **Total genes** | **GA₃ Up / Down** | **PAC Up / Down** | **GA₃ vs PAC Up / Down** |
| --- | --- | --- | --- | --- |
| Ethylene and jasmonate signaling | 8 | 8 / 0 | 3 / 0 | 4 / 0 |
| Receptor-associated signaling | 12 | 9 / 2 | 2 / 0 | 4 / 1 |
| ABA and other regulators | 7 | 1 / 2 | 3 / 1 | 1 / 2 |
| Defense and stress responses | 21 | 19 / 1 | 15 / 1 | 1 / 1 |
| MAPK cascade and regulators | 3 | 2 / 0 | 1 / 0 | 1 / 0 |

**Supplementary Table S15.** Differential expression patterns of genes associated with the plant MAPK signaling pathway (egr04016) following GA₃ and PAC treatments. Differentially expressed genes were identified using |log₂FC| ≥ 1 and FDR < 0.05

| **KO** | | **Protein** | **Total genes** | **GA₃ Up / Down** | **PAC Up / Down** | **GA₃ vs PAC Up / Down** |
| --- | --- | --- | --- | --- | --- | --- |
| K13416 | BAK1 | | 10 | 9 / 0 | 2 / 0 | 4 / 0 |
| K13449 | PR1 | | 8 | 8 / 0 | 6 / 0 | 0 / 0 |
| K20547 | CHIB | | 6 | 5 / 0 | 5 / 0 | 0 / 1 |
| K20772 | ACS1/2/6 | | 3 | 3 / 0 | 1 / 0 | 3 / 0 |
| K13447 | RBOH | | 3 | 3 / 0 | 1 / 0 | 0 / 0 |
| K20718 | ER | | 2 | 0 / 2 | 0 / 0 | 0 / 1 |
| K13424 | WRKY33 | | 2 | 2 / 0 | 2 / 0 | 1 / 0 |
| K14516 | ERF1 | | 2 | 2 / 0 | 1 / 0 | 0 / 0 |
| K14515 | EBF1/2 | | 1 | 1 / 0 | 0 / 0 | 0 / 0 |
| K20714 | OXI1 | | 1 | 1 / 0 | 0 / 0 | 1 / 0 |
| K20604 | MKK9 | | 1 | 0 / 0 | 1 / 0 | 0 / 0 |
| K20558 | SPCH | | 1 | 0 / 1 | 0 / 0 | 0 / 1 |
| K17686 | copA, ctpA, ATP7 | | 1 | 0 / 0 | 1 / 0 | 0 / 0 |
| K00940 | ndk, NME | | 1 | 0 / 1 | 0 / 1 | 0 / 0 |
| K14509 | ETR, ERS | | 1 | 1 / 0 | 1 / 0 | 0 / 0 |
| K14498 | SNRK2 | | 1 | 0 / 0 | 1 / 0 | 0 / 0 |
| K02183 | CALM | | 1 | 1 / 0 | 1 / 0 | 0 / 0 |
| K14496 | PYL | | 1 | 0 / 0 | 0 / 0 | 0 / 1 |
| K13426 | WRKY29 | | 1 | 1 / 0 | 1 / 0 | 0 / 0 |
| K13422 | MYC2 | | 1 | 1 / 0 | 0 / 0 | 1 / 0 |
| K13413 | MKK4/5 | | 1 | 1 / 0 | 0 / 0 | 0 / 0 |
| K03781 | katE, CAT, catB, srpA | | 1 | 0 / 1 | 0 / 1 | 0 / 0 |
| K14497 | PP2C | | 1 | 0 / 0 | 0 / 0 | 1 / 0 |
